# Programmable STEER particles co-deliver Cas9 RNP and HDR template for targeted gene knock-in in primary human cells

**DOI:** 10.64898/2026.12.01.770437

**Authors:** Yawen Fu, Juliette S.M.T. Suermondt, Yang Liu, Ivan Ciganek, Miguel A. Daza-Cruz, Erik A.I. Bäcklin, Juan Gao, Houze Zhou, Vicky W.Q. Hou, Yong Liu, Zankruti Dave, Evren Alici, Roland Fiskesund, William A. Nyberg, Samir EL Andaloussi, Xiuming Liang, Joel Z. Nordin

## Abstract

Efficient and practical methods are required for targeted gene insertion and stable expression of large payloads in primary human cells. Here we describe STEER (single-vehicle transfer of the editor, episomal template and repair-pathway modulator) particles, which co-deliver Cas9 ribonucleoproteins (RNPs), homology-directed repair (HDR) template and a repair-pathway modulator in one formulation, without electroporation or separate viral donor preparation. STEER couples viral and extracellular-vesicle engineering: an integrase-deficient lentiviral backbone carries a homology-arm-flanked HDR donor, and corresponding RNPs are packaged into the same particle by our optimized vesicle-engineering workflow. STEER achieves up to 60% HDR-mediated knock-in at endogenous loci in Jurkat cells without small-molecule enhancers, and co-packaging of a ubiquitin-variant degrader of 53BP1 increases HDR to 86% at selected loci. In primary human T cells, STEER integrated a chimeric antigen receptor (CAR) at the *TRAC* locus, yielding cytotoxic CAR T cells, and it edited freshly isolated CD34^+^ hematopoietic stem and progenitor cells, with high viability maintained in both cell types after transduction.

## Main

CRISPR-Cas9 genome editing has revolutionized the landscape of gene therapy, immunotherapy, and regenerative medicine. To date, CRISPR-edited autologous hematopoietic stem cells (HSCs) have been approved by the U.S. Food and Drug Administration (FDA) as therapies for sickle cell disease^1^ and β-thalassemia^2^. However, Cas9 RNP-mediated knock-out is insufficient for most genetic disorders, which typically require precise base changes or integration of large DNA payloads to correct or replace the loss-of-function mutations. Several advanced methods have been developed for more flexible gene engineering, including base editors^3,4^, prime editors^5^, the PASTE technique^6^, TIGR-Tas^7^, bridge recombinases^8,9^, and retrotransposon-derived Gene Writers^10^. However, the size constraints, limited efficiency or precision in human primary cells, or both, continue to restrict their clinical translation. Homology-directed repair (HDR)-mediated precise gene knock-in, enabled by combining Cas9-RNP with an exogenous DNA template flanked by homology arms (HAs), was first established in 2013^11^ and has since been extensively optimized to support efficient integration of large genetic cargos for therapeutic purposes^12^.

To achieve precise gene knock-in, various HDR template types can be employed, including plasmid donors, oligodeoxynucleotides (ODNs)^13^, and adeno-associated virus (AAV) vectors. Among these, Cas9-RNP electroporation followed by AAV serotype 6 (AAV6) HDR donor delivery achieves high editing efficiency with relatively low toxicity in clinically relevant cells *ex vivo*, such as induced pluripotent stem cells (iPSCs)^14^ and human primary T cells^15^, but is poorly tolerated in hematopoietic cells^16–18^. The limited packaging capacity of AAV vectors necessitates additional delivery components or dual-vector designs for large cargoes. A more specific concern is that RNP electroporation combined with AAV6-mediated knock-in can result in target-site concatemeric insertions of the AAV vector genome across loci and cell types^19^, raising potential safety concerns for AAV-based gene therapy.

To overcome the limitations of *ex vivo* electroporation and enable *in vivo* delivery, particle-based delivery has been developed to deliver Cas9-RNP or other genome editors^3,4,20^. Engineered virus-like particles (VLPs)^20^ and extracellular vesicles (EVs)^21^ deliver Cas9-RNPs without electroporation, and targeted lentivirus-derived vehicles generate CAR-T cells in humanized mice^22^. Building on this, an advanced *in vivo* delivery system combining VLP-mediated RNP delivery with modified AAV vectors has been developed to enable *in vivo* CAR-T cell generation via HDR-mediated replacement of the endogenous TCR^23^. Co-packaging the HDR template and Cas9 RNPs in the same particle has proven more challenging. Integrase-deficient lentivirus (IDLVs) harbouring the D64V substitution in the integrase catalytic center reduces integration by 2-3 orders of magnitude relative to integrase-competent lentivirus (ICLVs), while preserving episomal genome expression *in vitro* and *in vivo*^24^. IDLVs carrying viral RNA that can be reverse-transcribed into episomal HDR donor templates have been combined with Cas9-RNP electroporation to achieve efficient HDR^25^. To bypass electroporation, IDLVs have been further engineered to enable HDR by co-packaging ZFNs and donor RNA templates^26,27^, and subsequently adapted for delivery of Cas9 RNP and other genome editors^28^. More recently, this strategy has been reported to enable CRISPR-mediated HDR in human hematopoietic stem and progenitor cells (HSPCs) through co-delivery of Cas9-RNP and RNA donors^29^, albeit with modest efficiencies and an almost complete reliance on NHEJ inhibition. On the other hand, a dual-particle platform that keeps RNP and donor in separate vehicles reaches high knock-in in induced pluripotent stem cells (iPSCs) and accommodates cassettes of 6-7 kb^30^.

Small molecules are widely used in HDR editing to modulate the dynamic competition among endogenous DNA repair pathways following Cas9-RNP-mediated DNA double-strand breaks (DSBs)^31^. Potent non-homologous end-joining (NHEJ) inhibitors such as M3814 enhance CRISPR-mediated HDR efficiencies by reducing NHEJ repair outcomes^31^. However, several studies have reported an increased risk of large deletions associated with strong NHEJ inhibition^32,33^. Complementary strategies have been developed to target the tumor suppressor p53-binding protein 1 (53BP1), a key regulator in DNA repair pathway choice that inhibits homologous recombination (HR) ^34^. Its inhibition has been shown to favor CRISPR-Cas9 editing efficiency^35^. A dominant-negative variant of 53BP1, DN1S, has also been shown to inhibit NHEJ and enhance HDR^36^, although the benefit was limited to a single dose in an IDLV-based HDR setting^29^. Ubiquitin variant-induced proximity (UbVIP) gives another route, recruiting an E3 ligase to trigger 53BP1 proteasomal degradation^37^.

Here, we develop STEER (Single-vehicle Transfer of Editor, Episomal template and Repair-pathway modulator), a single-particle platform that co-packages and delivers Cas9 RNP, a reverse-transcribed HDR donor, and a DNA repair-pathway modulator. By leveraging our self-cleaving intein strategy that we previously applied to engineered EVs^21,38^ and VLPs^39^, STEER enables efficient HDR with simple addition to culture. Incorporation of a 53BP1 degrader increases HDR above the already high baseline without reliance on small-molecule inhibitors at selected endogenous loci. Furthermore, STEER supports HDR in primary T cells and CD34^+^ HSPCs, including CAR knock-in at TCR-associated loci, providing a single-formulation approach for electroporation-free HDR editing in therapeutically relevant human cells.

## Results

### Separate delivery of engineered RNP-VLPs and HDR donor-loaded IDLVs enables HDR knock-in at endogenous loci

As a first step toward combining IDLV- and EV-based engineering strategies within a single particle, a two-component system was evaluated in which Cas9 RNPs and HDR donor templates were delivered separately.

For Cas9 RNP packaging into virus-like particles (VLPs), standalone, non-fused vesicular stomatitis virus G glycoprotein (VSV-G) was replaced with a VSV-G-foldon-intein-Cas9 fusion, together with co-transfection of single guide RNAs (sgRNAs) in HEK293T producer cells (Fig. 1a, left). This strategy was previously reported by us to enable efficient RNP loading into engineered EVs^21^. Editing mediated by Cas9 RNP-loaded VLPs (RNP-VLPs) was first assessed using a previously described stoplight (SL) reporter cell line^21^, in which Cas9-induced out-of-frame indels restore expression of downstream concatenated eGFP open reading frames (ORFs). Three days after RNP-VLP transduction, dose-dependent editing was observed in HEK-SL reporter cells (Supplementary Fig. 1a).

**Fig. 1.**
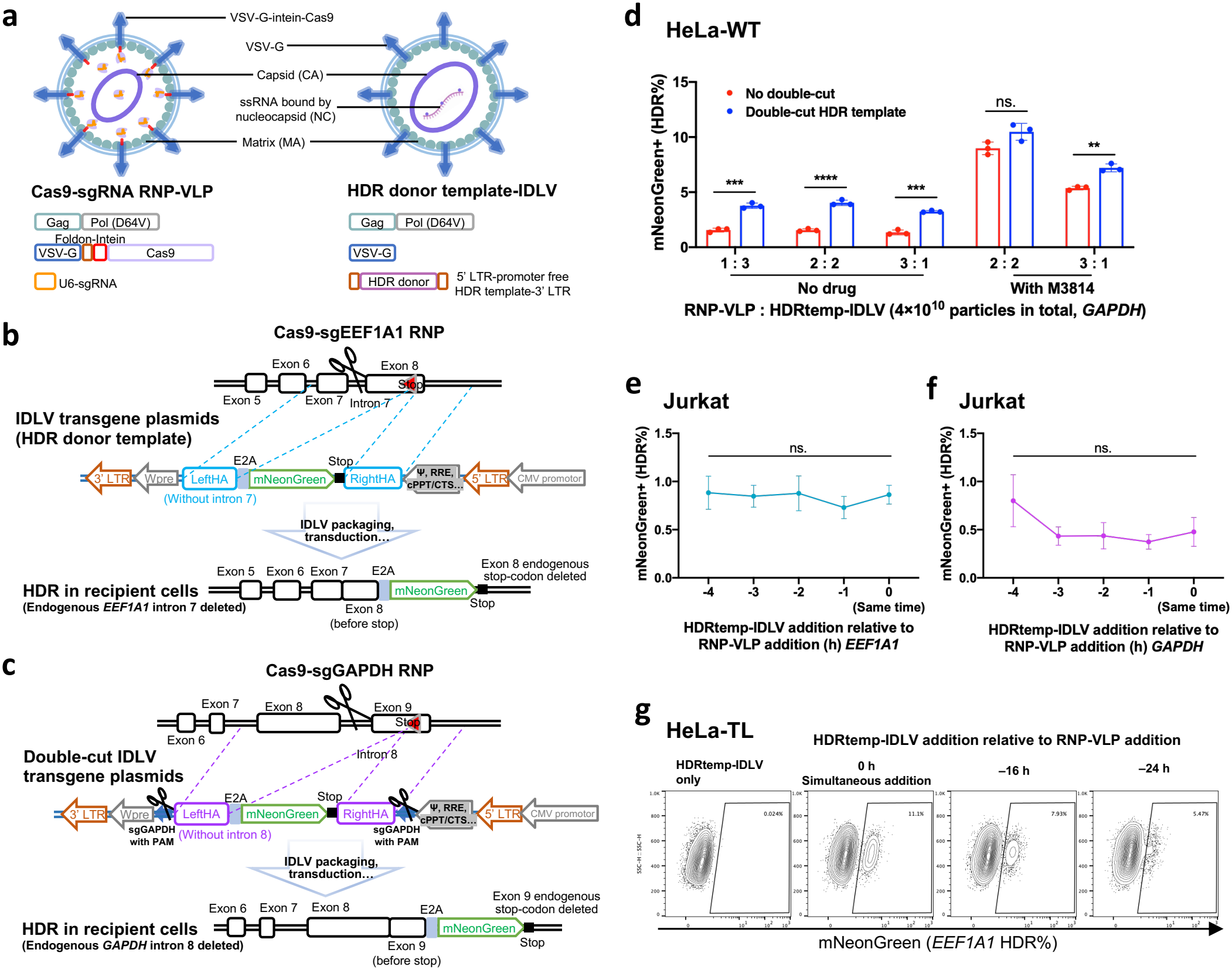
Separate delivery of Cas9 RNPs and HDR donor templates by RNP-VLPs and HDRtemp-IDLVs. **a**, Schematics of RNP-VLPs (left) and HDRtemp-IDLVs (right). Plasmids used for particle production are indicated in below. **b,c**, Schematic of HDR knock-in at endogenous loci *EEF1A1* (**b**) and *GAPDH* (**c**). The double-cut HDR donor design is illustrated using *GAPDH* as an example. **d**, Comparison of HDR efficiencies between non-double-cut and double-cut donor designs in HeLa cells. Unpaired multiple *t*-tests were performed; n=3. **e,f**, Effect of delayed RNP-VLP addition on HDR efficiency at *EEF1A1* (**e**) and *GAPDH* (**f**) in Jurkat cells. HDRtemp-IDLVs were added first, followed by RNP-VLPs after the indicated time intervals. One-way ANOVA was performed; n=3. **g**, Representative cytometry analysis of HDR at *EEF1A1* following simultaneous or delayed delivery of RNP-VLPs and HDRtemp-IDLVs in HeLa-TL cells. Data are shown as mean ± s.d. \*\*\*\**P* < 0.0001; \*\*\**P* < 0.001; \*\**P* < 0.01; \**P* < 0.05; n.s., *P* ≥ 0.05.

Next, a dual-particle delivery system was established to enable HDR at endogenous loci, in which standalone VSV-G was used for the HDR donor template-loaded IDLV (HDRtemp-IDLV) (Fig. 1a, right). Promoterless HDR donors were designed to insert an E2A-mNeonGreen cassette into the final intron of *EEF1A1* or *GAPDH*, thereby minimizing indel-mediated disruption of endogenous ORFs (Fig. 1b,c)^40^. In addition, the HDR donor cassette (E2A-mNeonGreen flanked by HAs) was placed in the reverse orientation relative to the vector backbone to prevent non-HDR background fluorescence arising from vector-derived mRNA expression in the absence of targeted genomic integration (Supplementary Fig. 1b and Supplementary Fig. 2).

Double-cut donor designs were subsequently evaluated as they can be linearized following reverse transcription into episomal DNA^41^ and have been reported to enhance HDR across different donor formats^19,42^ (Fig. 1c). Testing several ratios of RNP-VLPs to HDRtemp-IDLVs in HeLa cells revealed consistently higher HDR efficiencies with double-cut donors (Fig. 1d and Extended Data Fig. 1a–c). HDR efficiencies were further increased by treatment with the NHEJ inhibitor M3814 in HeLa, Jurkat, and K562 cells, consistent with our previous work and independent studies across diverse genome-editing delivery systems^23,29,31^ (Fig. 1d, Extended Data Fig. 1, and Supplementary Fig. 2). Given that reverse transcription of the IDLV-delivered donor RNA into DNA is time dependent^43^, the effect of RNP delivery timing on HDR efficiency was examined by adding RNP-VLPs either simultaneously with or after HDRtemp-IDLV transduction. Delayed addition of RNP-VLPs did not significantly improve HDR efficiency and in some settings reduced HDR editing (Fig. 1e–g), suggesting that simultaneous particle delivery provides a favorable temporal window for Cas9 RNP activity to coincide with the intracellular availability of reverse-transcribed HDR donor DNA.

### STEER enables efficient HDR knock-in

Following the successful implementation of RNP-VLPs and HDRtemp-IDLVs in a dual-particle setup, we combined both components into a single delivery system using our EV engineering approach. To this end, HEK293T producer cells were co-transfected with an HDR donor plasmid together with the plasmids required for RNP-VLP production (Extended Data Fig. 2a). However, this first-generation prototype failed to produce detectable HDR editing in HeLa cells, despite achieving approximately 40% indels (Extended Data Fig. 2b,c).

Next, standalone VSV-G was subsequently incorporated to generate a second-generation formulation (Fig. 2a). This configuration, termed STEER, enables simultaneous delivery of Cas9 RNPs and HDR donor templates. STEER mediated low but detectable HDR at both *EEF1A1* and *GAPDH* loci in wild-type HeLa cells, with further enhancement upon M3814 treatment (Fig. 2b and Extended Data Fig. 2d). Notably, higher HDR efficiencies were observed in a HeLa-derived Traffic Light reporter cell line (HeLa-TL) than in wild-type HeLa (HeLa-WT) cells, suggesting that the process of reporter line generation and selection may enrich for cellular states that are more permissive to HDR.

**Fig. 2.**
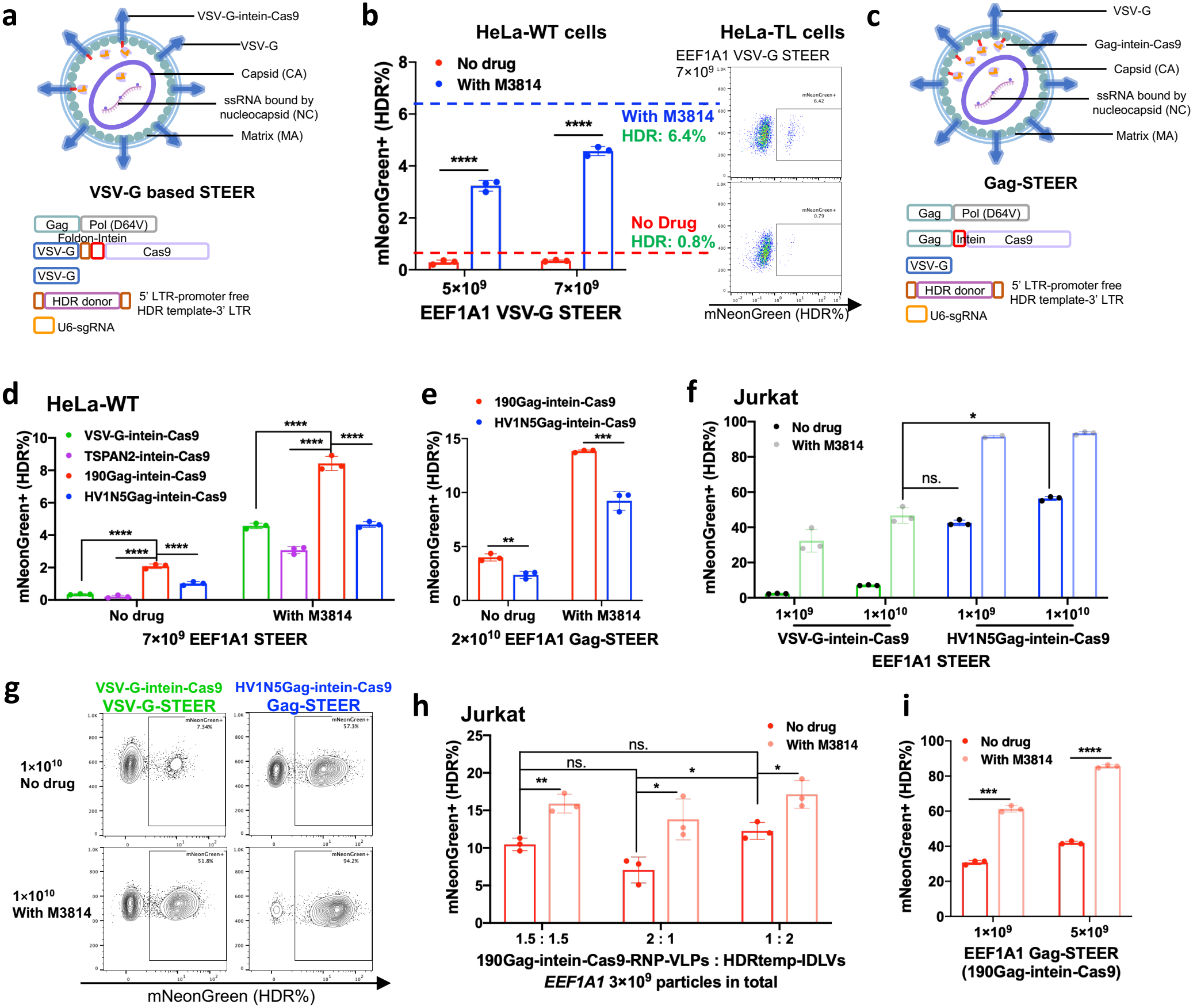
Single-formulation STEER particles enable HDR. **a**, Schematics of VSV-G-based STEER (Single-vehicle Transfer of Editor, Episomal template and Repair-pathway modulator). **b,** HDR editing at *EEF1A1* mediated by STEER in HeLa-WT cells (left) and HeLa-TL cells (right, FACS). **c**, Schematics of Gag-STEER incorporating Gag-mediated Cas9 loading. **d,e** Gag-intein-Cas9 STEER improves HDR efficiencies compared with VSV-G-based STEER in HeLa-WT cells. **f,g**, Gag-STEER mediates efficient HDR in Jurkat cells. **h,i,** STEER achieves higher HDR compared with dual-particle delivery system in Jurkat cells. Unpaired multiple *t*-tests were performed in **b** and **e**. Two-way ANOVA followed by multiple comparison was conducted for **d, f, h–i**. n=3. *\*\*\*\*P* < 0.0001; *\*\*\*P* < 0.001; *\*\*P* < 0.01; *\*P* < 0.05; n.s., *P* ≥ 0.05. Data are shown as mean ± s.d.

We initially hypothesized that the lack of HDR editing with prototype particles resulted from insufficient loading of the RNA HDR donor (Extended Data Fig. 2e). However, RT-qPCR quantification revealed comparable amounts of RNA donor in prototype and STEER particles, arguing against defective donor loading as the primary explanation. In contrast, qPCR analysis of recipient cells detected substantially higher levels of reverse-transcribed donor cDNA copies following delivery with STEER containing unfused VSV-G (Extended Data Fig. 2f, g). Together, these findings suggest that standalone VSV-G facilitates a post-packaging step that promotes the intracellular generation and/or accumulation of reverse-transcribed donor cDNA, rather than RNA donor incorporation into the particles.

Given the limited HDR efficiencies achieved with STEER, alternative strategies for enhancing Cas9 delivery were next explored, with the aim of increasing editing activity and thereby improving HDR efficiencies^31,40^. Two HIV Gag-derived variants (190Gag and HV1N5Gag)^39^, together with tetraspanin-2 (TSPAN2)^44^, all previously reported by us to increase delivery of Cas9 in an EV/VLP setting, were evaluated (Fig. 2c). Gag-STEER significantly improved HDR efficiencies at both *EEF1A1* and *GAPDH* loci in wild-type HeLa cells. Among these, 190Gag-mediated Cas9 loading yielded higher HDR at *EEF1A1* than HV1N5Gag-mediated loading, whereas no significant difference was observed at *GAPDH*, irrespective of M3814 treatment. (Fig. 2d,e, and Extended Data Fig. 3)

Next, a dual-cassette vector design incorporating the U6-sgRNA expression cassette into the HDR donor vector was also evaluated (Supplementary Fig. 4a). This configuration reduced HDR efficiencies to approximately half of those achieved when the sgRNA was expressed separately (Supplementary Fig. 4b,c). Consistent with this observation, dual-cassette donor constructs yielded minimal HDR when co-delivered with Cas9-VLPs in the two-particle-delivery system, whereas co-transduction with RNP-VLPs partially restored HDR editing (Supplementary Fig. 4d,e). These results indicate that sgRNA expression from the combined donor-sgRNA construct is insufficient to support efficient editing and represents one of the rate-limiting factors, consistent with our previous observations in EV-based delivery systems^21^.

The performance of STEER was subsequently evaluated in additional cell types, including several suspension cell lines. Notably, substantially higher HDR efficiencies were observed, particularly in Jurkat cells (Fig. 2f–i and Extended Data Fig. 4). Direct addition of HV1N5Gag-STEER, without the use of transduction enhancers, resulted in HDR efficiencies of up to 57.3% at *EEF1A1*. M3814 treatment further increased HDR efficiencies to over 90% (Fig. 2f,g). Gag-STEER outperformed the dual-particle RNP-VLP and HDRtemp-IDLV delivery system: 1 × 10^9^ STEER particles mediated higher or comparable HDR relative to a total of 3 × 10^9^ dual-system particles (Fig. 2h,i and Extended Data Fig. 4e,f). This trend was observed across all tested cell types and loci, indicating that co-delivery of HDR components within a single formulation enhances HDR efficiency.

STEER-mediated HDR was further validated at an additional endogenous locus using a promoterless eGFP donor targeting *EEF2* stop codon (Supplementary Fig. 5a), which again produced high HDR frequencies (Supplementary Fig. 5b–d).

HDR mediated by STEER was strictly locus-specific. Particles carrying mismatched sgRNA and HDR donor combinations produced no detectable mNeonGreen-positive signals, whereas combining formulations with matched sgRNA-donor yielded efficient HDR, which was further increased by M3814 (Extended Data Fig. 5).

Together, these results demonstrate that Gag-STEER enables efficient HDR-mediated knock-in across several endogenous loci and cell types through direct addition to cell culture, without requiring transduction-enhancing reagents such as polybrene or fibronectin.

### Delayed intein self-cleavage enhances STEER-mediated HDR efficiency

The self-cleaving intein originally used in STEER exhibits rapid cleavage kinetics, releasing the cargo (Cas9 or RNP) before encapsulation during EV or VLP biogenesis^21,39^. Recently, an optimized variant, intein29, has been reported by us to undergo delayed self-cleavage at later stages and improve editing efficiencies in engineered EV systems^38^. Intein29 was therefore incorporated to generate intein29-STEER (i29-STEER) (Fig. 3a).

**Fig. 3.**
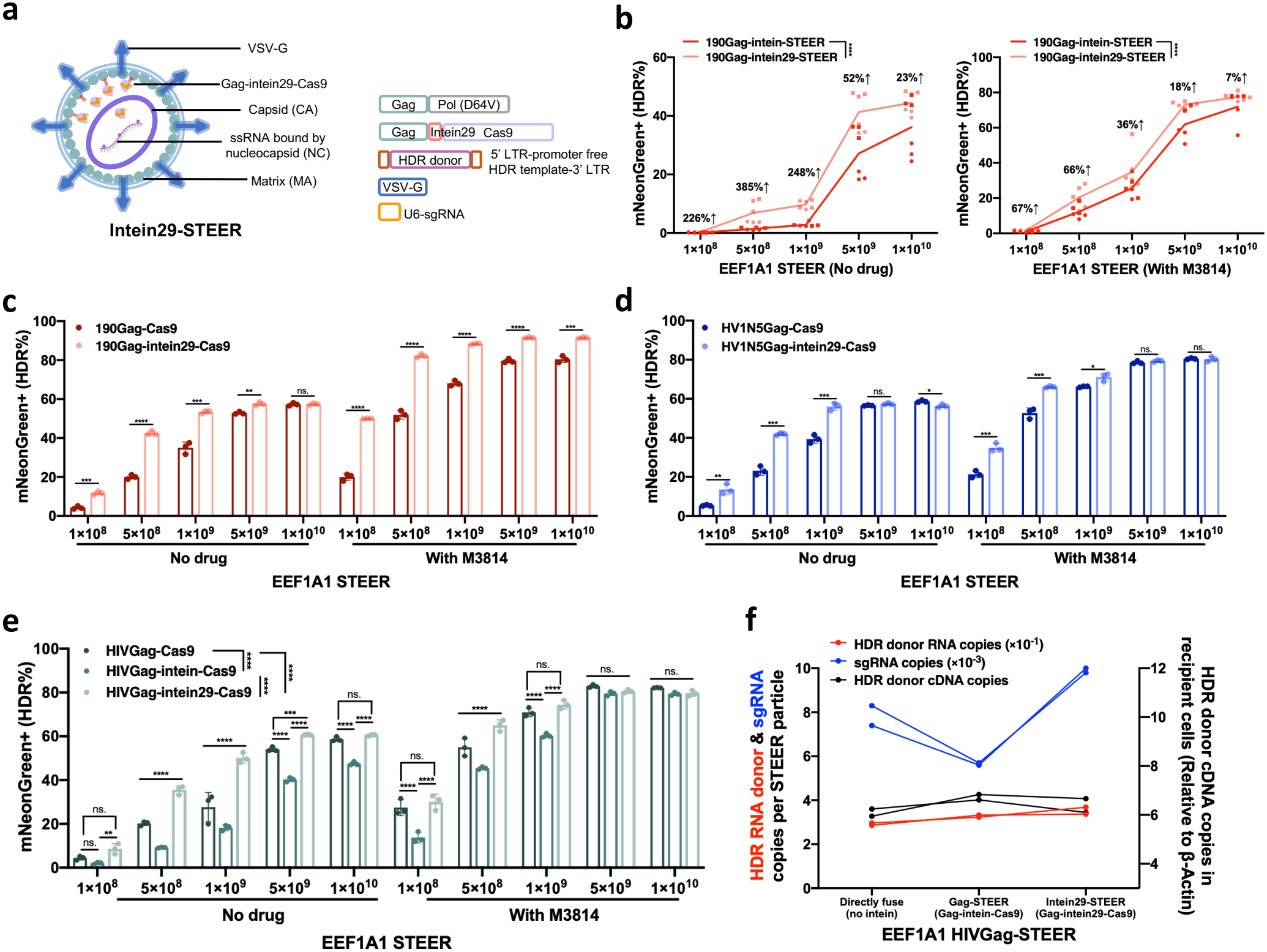
Optimized intein-mediated Cas9 loading enhances STEER-mediated HDR. **a**, Schematics of intein29-STEER incorporating intein29-mediated Cas9 loading. **b,** HDR efficiencies mediated by 190Gag-intein-Cas9 or Gag-intein29-Cas9 STEER across a range of doses (1×10^8^, 5×10^8^, 1×10^9^, 5×10^9^, and 1×10^10^ particles) in Jurkat cells. Data were collected from 2–4 independent batches (n = 6–12). Data were analyzed using a two-way mixed-effects model (REML) followed by multiple comparison. Matching symbols indicate data points from the same production batch. **c,d**, Comparison of HDR efficiencies mediated by Gag-intein29-Cas9 and Gag-(GS linker)-Cas9 STEER. **e,** HDR efficiencies mediated by HIVGag-based Cas9 loading using direct fusion, intein, or intein29. Two-way ANOVA followed by multiple comparison was performed for **d** and **e**, n=3. *\*\*\*\*P* < 0.0001; *\*\*\*P* < 0.001; *\*\*P* < 0.01; *\*P* < 0.05; n.s., *P* ≥ 0.05. Data are shown as mean ± s.d. **f,** RT-qPCR quantification of HDR donor RNA and sgRNA levels in three STEER formulations, together with qPCR quantification of reverse-transcribed HDR donor cDNA in recipient Jurkat cells 24h after transduction.

Notably, i29-STEER improved HDR efficiencies compared with the original intein across all four tested loading scaffolds (Supplementary Fig. 6a–h). To quantify this effect, HDR data from multiple production batches were aggregated. Across a range of doses (1×10^8^ to 1×10^10^), i29-STEER consistently achieved higher HDR efficiencies, with significant improvements (*P* < 0.0001) (Fig. 3b, and Extended Data Fig. 6a). At the *GAPDH* locus, i29-STEER also increased HDR, especially at lower doses in Jurkat cells (Extended Data Fig. 6b). Furthermore, a direct fusion of Cas9 to the C-terminal of Gag was evaluated. Although this non-cleavable design supported efficient HDR editing, it was less effective than i29-STEER (Fig. 3c,d, and Extended Data Fig. 6c), suggesting that efficient knock-in requires an optimal balance between efficient cargo loading and timely release from the sorting scaffold.

Intein29-mediated Cas9 loading was further evaluated using the Gag sequence corresponding to that encoded by the GagPol-D64V helper plasmid (denoted HIVGag). This design supported dose-dependent HDR across three endogenous loci in Jurkat cells (Fig. 3e and Extended Data Fig. 6d,e). i29-STEER consistently achieved the highest HDR efficiencies, whereas intein-based loading (intein-STEER) showed the lowest efficiencies, with HIVGag-Cas9 STEER displaying intermediate performance. A similar trend was observed across the other Gag-based designs. Nevertheless, HIVGag-based STEER remained less efficient than hybrid Gag-Cas9 loading strategies (Fig. 3c–e). RT-qPCR quantification revealed comparable amounts of HDR donor RNA in direct-fusion and i29-STEER particles, whereas lower sgRNA levels were detected in intein-STEER (Fig. 3f). Similar differences in sgRNA loading were observed with both 190Gag- and HV1N5Gag-based STEER (Extended Data Fig. 6f,g), consistent with premature intein cleavage reducing RNP incorporation and thereby contributing to the inferior HDR efficiencies observed with the original intein-based Gag-STEER.

Together, these results show that the intein29-based Cas9-loading strategy previously applied in engineered EV systems can be translated to STEER, further enhancing HDR efficiency even at already high knock-in levels.

### 53BP1 proteasomal degradation further enhances STEER-mediated HDR at selected loci

Although optimized STEER achieved high HDR efficiencies at *EEF1A1* in Jurkat cells, HDR remained more limited at other loci or in additional cell types, and often depended on small-molecule inhibition of NHEJ. To further enhance HDR without small molecules, a 53BP1-degradation strategy based on ubiquitin variant-induced proximity (UbVIP)^37^ was evaluated. This strategy recruits an E3 ubiquitin ligase to 53BP1, promoting its proteasomal degradation and thereby favouring HDR by relieving 53BP1-mediated inhibition of DNA end resection^34^. HDR was additionally assessed at the T cell-restricted *CD3* locus^45^ (Fig. 4a) and *B2M* (Fig. 4b).

**Fig. 4.**
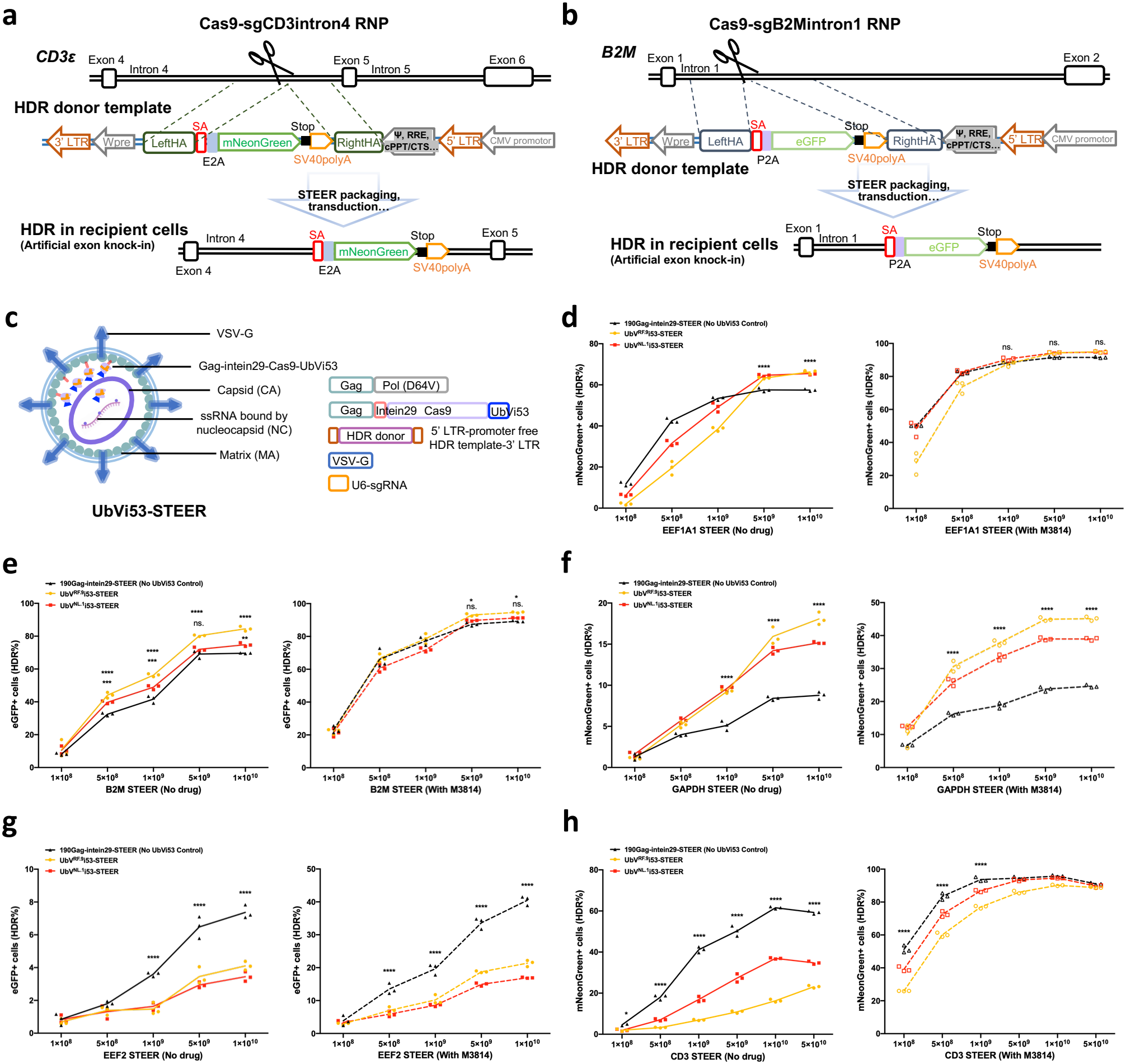
Co-packaged UbVIP-i53 enhances STEER-mediated HDR at selected endogenous loci. **a,b,** Schematic of HDR knock-in at *CD3* intron 4 and *B2M* intron 1. **c,** Schematics of UbVi53-STEER incorporating Cas9-UbVi53 fusion based intein29-STEER platform. **d–f,** STEER-mediated HDR efficiencies with Cas9-UbVi53 fusion across a range of doses (1×10^8^, 5×10^8^, 1×10^9^, 5×10^9^, 1×10^10^, or 5×10^10^ particles) at *EEF1A1* (**d**), *B2M* (**e**), and *GAPDH* (**f**). **g,h,** Cas9-UbVi53 fusion does not improve HDR at *EEF2* (**g**) or *CD3* (**h**). Two-way ANOVA followed by multiple comparisons was conducted; n=3. *\*\*\*\*P* < 0.0001; *\*\*\*P* < 0.001; *\*\*P* < 0.01; *\*P* < 0.05; n.s., *P* ≥ 0.05.

UbVIP-i53 (UbVi53), a ubiquitin variant that selectively binds 53BP1, was first incorporated into STEER as a cargo rather than as a Cas9 fusion. Two UbVi53 variants, UbV^RF.9^i53 and UbV^NL.1^i53, were evaluated across multiple loading configurations. STEER-mediated HDR at *CD3* was detectable following direct addition of unconcentrated particles and increased by up to 13-fold upon M3814 treatment (Extended Data Fig. 7a,b). In the absence of small molecules, UbV^NL.1^i53 consistently yielded higher HDR efficiencies than UbV^RF.9^i53 under matched conditions.

UbVi53 was next fused directly to Cas9 within i29-STEER to generate UbVi53-STEER (Fig. 4c). C-terminal fusion of UbV^RF.9^i53 increased HDR efficiencies at high particle doses, reaching up to 66.7% and 86.0% knock-in at *EEF1A1* and *B2M*, respectively, following a single administration (Fig. 4d,e). At *GAPDH* and *EEF1A1*, both UbVi53 and the dominant negative DNA mismatch repair (MMR) protein MLH1dn^46^ improved HDR at higher doses (>1×10^9^) (Fig. 4f and Extended Data Fig. 7c). Similar enhancement was observed in the presence of M3814, indicating that additional modulation of DNA repair pathways can further improve HDR.

As these comparisons were initially based on particle-number gradients, UbVi53-mediated HDR enhancement was further evaluated after normalization for HDR donor template content. Control i29-STEER lacking UbVi53 were administered at particle doses of 1×10^8^, 1×10^9^, and 1×10^10^, while corresponding UbVi53-STEER doses were adjusted to provide matched HDR template RNA copies. Under these conditions, UbVi53-STEER continued to show increased HDR at the highest dose (1×10^10^) (Extended Data Fig. 7d,e), indicating that the enhancement was retained when equivalent numbers of HDR donor RNA copies were delivered at *EEF1A1* and *GAPDH*.

In contrast, Cas9-UbVi53 fusion did not improve HDR at *EEF2* and *CD3* under the tested conditions (Fig. 4g,h). RT-qPCR analysis revealed comparable levels of HDR donor RNA and sgRNA among the tested formulations, while qPCR analysis of recipient cells showed no apparent differences in reverse-transcribed HDR donor cDNA abundance (Extended Data Fig. 7f).

Together, these results demonstrate that UbVi53-STEER can further enhance HDR at selected endogenous loci, including under conditions where baseline STEER-mediated HDR is already high. The absence of a measurable improvement at other loci suggests that the benefit of 53BP1 modulation may be masked by other limiting factors with the STEER system, highlighting the importance of balancing multiple functional components.

### STEER-mediated HDR in primary T cells and CD34^+^ HSPCs

Following successive optimization of the STEER platform, efficient HDR was achieved at multiple endogenous loci through a single administration. Given the particularly robust editing observed in Jurkat cells, STEER-mediated HDR was next evaluated in human primary T cells.

Direct addition of 2×10^10^ STEER particles to activated primary T cells, without the use of any transduction enhancers, resulted in approximately 1% HDR at *CD3*, which increased to 7.8% upon M3814 treatment (Extended Data Fig. 8a). HDR at both *GAPDH* and *EEF1A1* was also detectable under these conditions. Incorporation of UbVi53, in combination with either M3814 or AZD7648, further improved HDR efficiencies at *EEF1A1* and *GAPDH* (Extended Data Fig. 8b).

Optimized i29-STEER particles were subsequently generated to target two sites within *TRAC* (T cell receptor alpha constant): one directing cleavage 1 bp upstream of exon 1 and the other targeting exon 1 upstream of the start codons (Fig. 5a). These designs enable disruption of the endogenous *TRAC* locus while placing the transgene under endogenous TCR regulatory control, enabling generation of defined TCR-engineered T cell products^47^ including *TRAC*-CAR T cells with controlled CAR expression^47,48^. Corresponding HDR donors containing either a P2A sequence or an SV40-polyA signal downstream of the integrated ORF (mNeonGreen) were evaluated. Higher HDR signals were observed with constructs lacking the SV40-polyA signal (Fig. 5b,c). Both sgTRACs yielded comparable HDR efficiencies, reaching 9.4%–10.5% with 5×10^10^ STEER particles in the presence of M3814, whereas the exon 1-targeting sgRNA (sgTRAC2) resulted in a higher proportion of TCR-negative cells. Notably, more than 90% of mNeonGreen^+^ (HDR) cells were TCR-negative, consistent with previous reports^48^ and with the expected frequency of dual TCRα expression^49^.

**Fig. 5.**
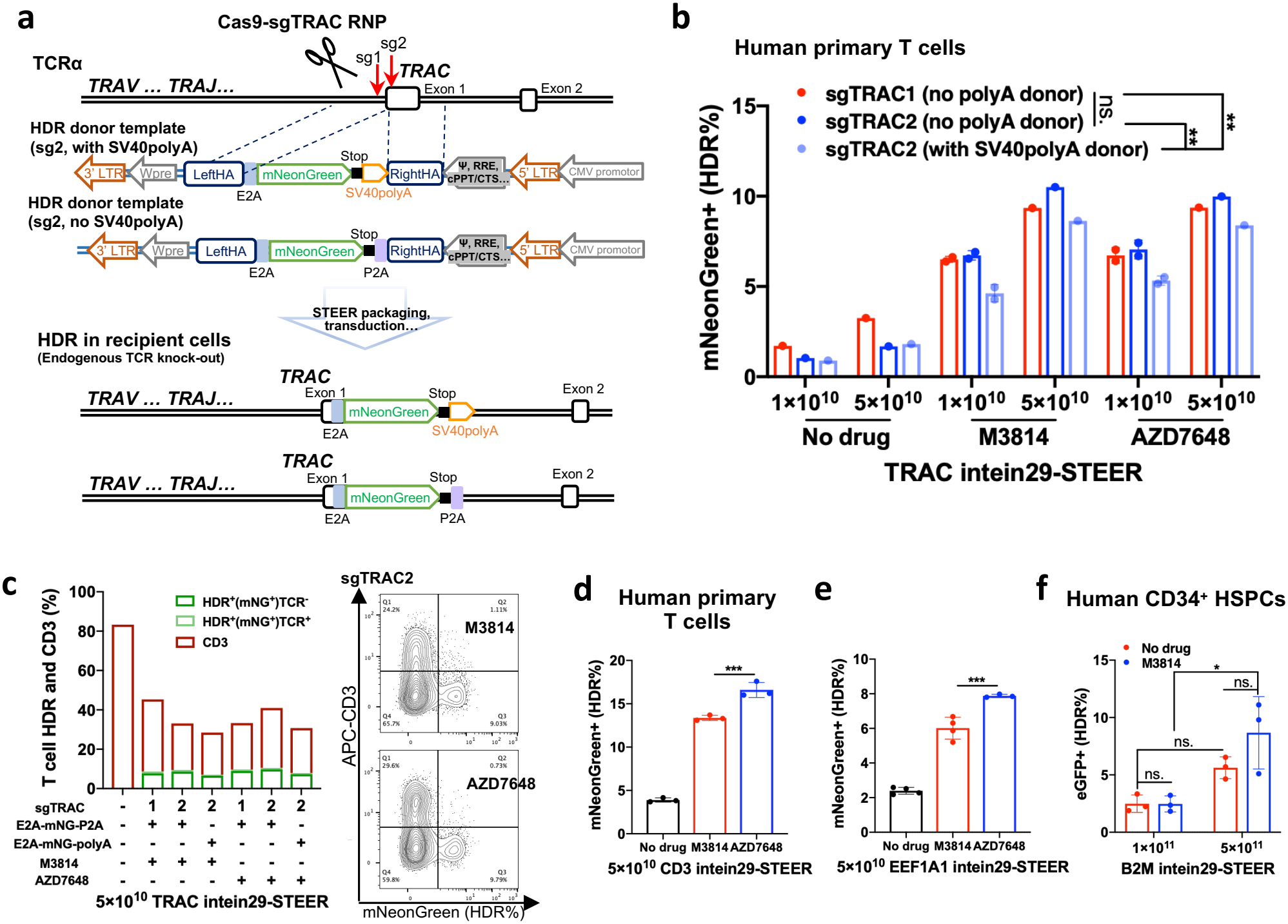
STEER-mediated HDR knock-in in human primary T cells and CD34^+^ HSPCs. **a**, Schematic of HDR knock-in at *TRAC* locus, with sgRNA targeting either 1 bp upstream of exon 1 (sg1) or within exon 1 upstream of the start codons (sg2). **b,c**, STEER-mediated HDR at *TRAC* in activated primary T cells. Two-way ANOVA followed by multiple comparison was performed, n=8. **d,e**, STEER-mediated HDR at *CD3* (**d**) and *EEF1A1* (**e**) in primary T cells. n=3–4. One-way ANOVA followed by multiple comparison were performed. **f**, STEER-mediated HDR at *B2M* in freshly isolated human primary CD34^+^ HSPCs. Data are presented as mean ± s.d., n=3. Two-way ANOVA followed by multiple comparison was performed. Cytometry analysis was conducted at day 3 and 2 after STEER transduction for T cells and HSPCs, respectively. Retronectin and protamine sulfate (PS) were used for increasing transduction. Data are shown as mean ± s.d. *\*\*\*P* < 0.001; *\*\*P* < 0.01; *\*P* < 0.05; n.s., *P* ≥ 0.05.

At *CD3*, STEER-mediated HDR reached 4.2% and increased further to 17.6% with AZD7648 treatment (Fig. 5d). Within the HDR-positive populations, approximately 30–40% cells were CD3^−^/TCR^−^, potentially reflecting biallelic knock-in (Extended Data Fig. 8c). In primary T cells, AZD7648 enhanced HDR more strongly than M3814 (Fig. 5d,e). No significant reduction in T cell viability was observed following *TRAC*- or *CD3*-targeting STEER treatment (Extended Data Fig. 8d).

To allow a fair comparison, Cas9 RNP amounts were matched between electroporation and STEER editing methods: the number of sgRNA molecules electroporated was set equal to the number contained in 5×10^10^ STEER particles, as determined by qPCR. Electroporated cells were then transduced with AAV6 donor at an MOI of 2.5×10^4^ vg/cell. At this matched sgRNA input, STEER induced up to 14.7-fold more HDR at *B2M* than Cas9 RNP electroporation combined with AAV donor delivery in T cells (Extended Data Fig. 9).

Finally, i29-STEER also mediated efficient HDR at *B2M* in human CD34^+^ HSPCs. Viability remained above 94% in all STEER-treated conditions, compared with 99.5% in untreated cells (Extended Data Fig. 8e). In this setting, M3814 did not significantly increase HDR efficiency (Fig. 5f), consistent with previous studies^33^.

### STEER-generated *TRAC*-CAR T cells are cytotoxic *in vitro*

To evaluate CAR knock-in, the mNeonGreen ORF was initially replaced with a CD19-28ζ CAR cassette^50^ linked to eGFP via a 2A peptide, and STEER-mediated CAR HDR was tested at both *TRAC* and *CD3*. Under comparable conditions, HDR efficiencies were substantially lower with this CAR-containing donor than with mNeonGreen donors (Extended Data Fig. 8f). Given the larger size of the CAR-containing cassette (∼2.5 kb versus ∼0.8 kb for fluorescent reporter, without HAs), HDR donor RNA in STEER particles and reverse-transcribed donor cDNA in recipient cells were quantified across donor constructs of different lengths. Both were readily detected, with no substantial differences associated with donor length (Extended Data Fig. 8g), suggesting that the reduced efficiency of long-fragment HDR cannot be explained solely by donor delivery.

To minimize HDR donor size, the 2A-linked fluorescent reporter was removed from the CAR construct, generating a ∼1.7 kb CAR knock-in cassette (Extended Data Fig. 10a). Knock-in at *TRAC* has previously been shown to improve CAR T cell function *in vivo* compared with CAR T cells generated by semi-random integration through conventional viral transduction^48^. STEER achieved up to 23.8% mNeonGreen knock-in and 5.7% CAR knock-in at *TRAC* in activated human T cells. Increasing the HDR cassette size from ∼0.8 kb for the reporter to ∼1.7 kb for the CAR construct reduced relative HDR efficiency 6.5-fold in the STEER system (Fig. 6a). Targeted genomic integration was further confirmed by digital PCR (dPCR). In a sample containing 21% mNeonGreen⁺ cells, approximately 12% of alleles carried the integration junction (Extended Data Fig. 10b), consistent with predominantly monoallelic knock-in.

**Fig. 6.**
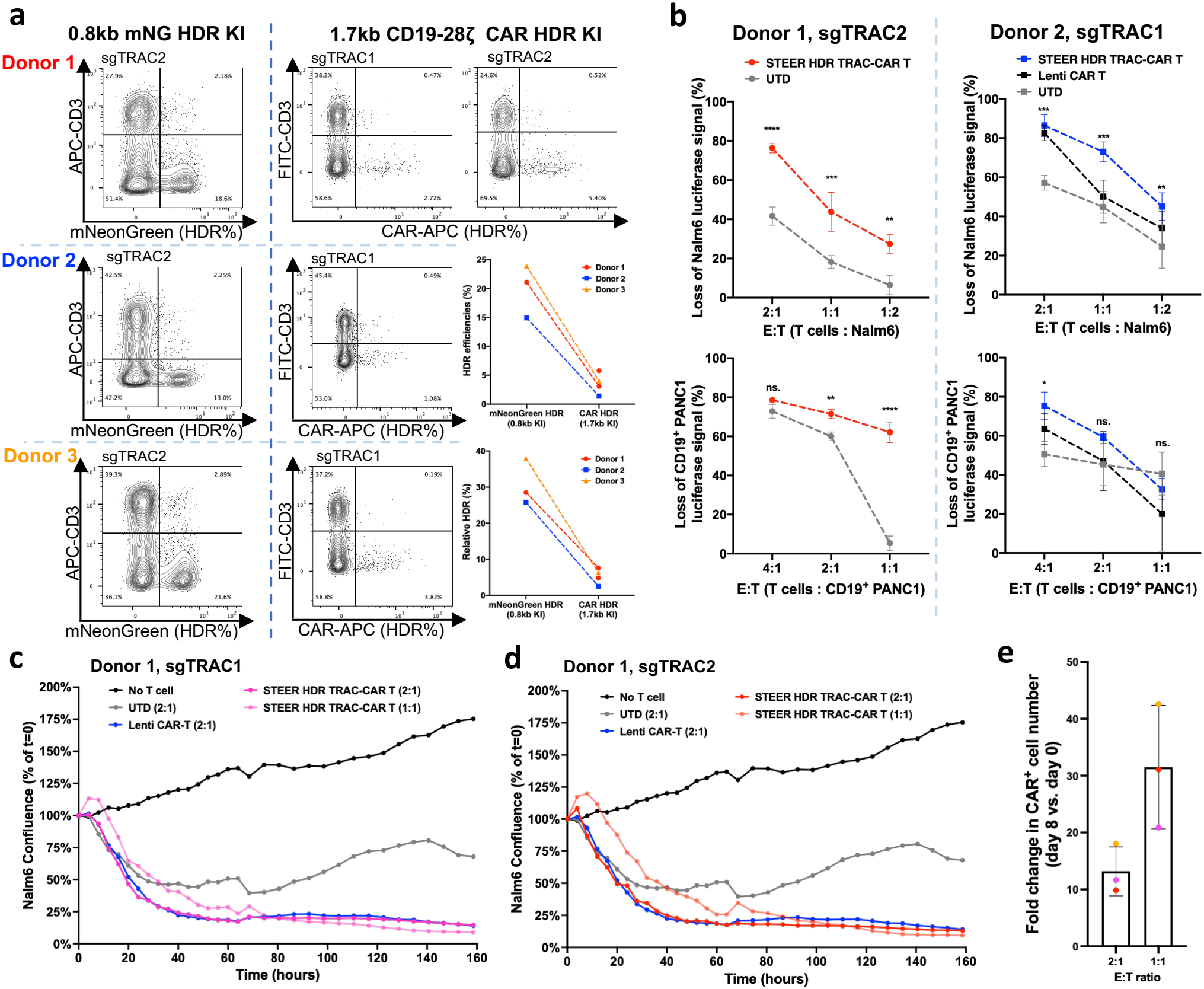
STEER-generated *TRAC*-CAR T cells. **a,** Flow cytometry analysis of mNeonGreen and CAR expression following STEER-mediated HDR at *TRAC* in activated primary T cells from three donors. Absolute and relative HDR efficiencies are indicated for mNeonGreen (∼0.8 kb) and CAR (∼1.7 kb) knock-in. Retronectin and protamine sulfate (PS) were used to enhance transduction. M3814 was used for improving HDR. **b**, Luciferase-based target-cell viability assay of STEER *TRAC*-CAR T cells against Nalm6 (top) and CD19^+^ PANC1 cells (bottom) at indicated effector (bulk T cells)-to-target ratios. Donor 1, starting CAR^+^ frequency 1.14%, co-culture on days 29–31 (Nalm6) and days 29–32 (PANC1) after activation; donor 2, starting CAR^+^ frequency 1.49%, co-culture on days 7–10 after activation. Lentiviral CAR T cells from donor 1 had not expanded sufficiently by this time point and were therefore not included. Data are presented as mean ± s.d., n=3. Two-way ANOVA followed by multiple comparison was performed. *\*\*\*\*P* < 0.0001; *\*\*\*P* < 0.001; *\*\*P* < 0.01; *\*P* < 0.05; n.s., *P* ≥ 0.05. **c,d,** Incucyte imaging assay of mNeonGreen^+^ Nalm6 target-cell confluence during co-culture with STEER *TRAC*-CAR T cells from donor 1, sgTRAC1 (**c**) or sgTRAC2 (**d**), beginning on day 8 after activation. Confluence of each well is normalized to its own value at t=0; data are mean of 3 wells. The transient reduction in signal at ∼65 h across all groups resulted from medium exchange. UTD, T cells from the same donor that underwent the same activation protocol but no STEER editing. **e**, Fold change in net number of CAR^+^ T cells per well after 8 days of co-culture, at E:T ratios of 2:1 and 1:1. Cells were sampled after a single re-challenge with Nalm6 cells at ∼160 h. Numbers at 0 h were calculated from the input T cell number and the CAR⁺ frequency measured before co-culture. At day 8, technical triplicate wells were pooled before counting. Symbols show three editing conditions: donor 1 (sgTRAC1), donor 1 (sgTRAC2) and donor 3 (sgTRAC1). Bars are shown as mean ± s.d. For lentiviral CAR T cells, the CAR+ population was not detectable at this time point and the corresponding fold change could not be determined. Cells removed at medium exchange and before re-challenge were not quantified, so values are net rather than cumulative. See Extended Data Fig. 10.

The functionality of STEER-generated *TRAC*-CAR T cells was next assessed in *in vitro* assays against CD19^+^ targets. Target-cell viability was first quantified by luciferase assay, at 48 h for Nalm6 and 72 h for CD19^+^ PANC1 cells. STEER-CAR T cells reduced target-cell viability to a level comparable to lentivirally generated CAR T cells against both suspension and adherent target cells, and reduced it more against Nalm6 leukemia cells than against PANC1 cells (Fig. 6b). Target-cell growth was then followed over time by Incucyte imaging of mNeonGreen^+^ target-cell confluence (Fig. 6c,d). Non-CAR T cells produced only a transient reduction in the target-cell signal, after which the target-cell population recovered and expanded, whereas STEER-CAR T cells maintained target-cell control throughout over 200 h of co-culture (Extended Data Fig. 10c–e). By day 8 of co-culture, the net number of CAR^+^ cells in the STEER groups had increased 10–18-fold at the effector-to-target (E:T) ratio of 2:1 and 21–43-fold at 1:1, while total live T cells increased 5.0–7.7-fold and 5.9–11.8-fold, respectively (Fig. 6e and Extended Data Fig. 10f). Together, these results show that STEER generates site-specifically integrated *TRAC*-CAR T cells that remain functional over prolonged *in vitro* co-culture, with cytotoxic activity comparable to conventional lentivirus-produced CAR T cells.

## Discussion

Here, we present STEER, a single-formulation delivery system for co-delivery of the complete HDR machinery, enabling efficient gene knock-in across multiple cell lines and site-specific CAR integration in human primary T cells. Owing to its ‘all-in-one’ design, STEER may provide a streamlined approach for therapeutic genome editing through simplified administration. Notably, the optimizations described here were achieved on top of an already high HDR baseline, suggesting that the platform may be scalable and adaptable across different editing contexts.

In the dual-particle editing system, double-cut HDR donors significantly increased HDR efficiencies (Fig. 1d and Extended Data Fig. 1a–c). Under integrase-deficient conditions, lentiviral genomes preferentially generate 2-LTR circular cDNA intermediates^41^, which can be linearized by Cas9 RNPs to facilitate HDR^42^. However, this strategy is incompatible with STEER, as incorporation of self-cleaving donors disrupts HDR template plasmids during particle production. Therefore we further tested truncated crRNA target sequences containing 14–16 nt protospacers and PAM within HDR donors to promote RNP binding without inducing DSBs^13,51,52^, aiming to enhance nuclear delivery via Cas9-associated nuclear localization. No significant improvement in HDR efficiency was observed (Supplementary Fig. 7), potentially reflecting interference from viral components such as Gag^53,54^.

Despite minor batch-to-batch variation, STEER-mediated HDR remained relatively consistent, especially at higher particle doses (Fig. 3b and Extended Data Fig. 6a,b). Greater variability at lower doses may reflect differences in recipient cell cycle distribution. As HDR is most active during the S/G2 phase, subtle variations in proliferative status may have a greater impact under limiting delivery conditions. These observations suggest that cell cycle synchronization prior to STEER administration could further improve HDR efficiency^55^.

The reduced HDR efficiencies observed with intein-Cas9 STEER relative to intein29-STEER may result from premature cleavage during particle production, leading to early RNP release prior to particle assembly and consequently reduced cargo incorporation. In contrast, delayed cleavage by intein29 may favor retention of Cas9 within particles until later stages of particle biogenesis^38^. Consistent with this interpretation, a non-cleavable Gag-Cas9 fusion supported efficient HDR but remained less effective than intein29-STEER (Fig. 3c–e, and Extended Data Fig. 6c), suggesting that intein29-mediated Cas9 release may bypass less efficient protease-dependent cleavage.

Multiple strategies have been developed to enhance HDR without small molecular agents by manipulating key components involved in NHEJ^35,36^, although many require repeated administrations^56^ or yield only modest improvements. We therefore incorporated an optimized ubiquitin variant-based 53BP1 degradation strategy (UbVIP-i53)^37^, which allows the editing machinery and an HDR-enhancing modulator to be delivered in a single administration. Because the modulator reaches only cells that receive a STEER particle, this approach confines NHEJ modulation to edited cells, in contrast to systemic small-molecule inhibition. Notably, UbVi53 retained activity in the presence of M3814 or AZD7648, with further HDR enhancement at several loci (Fig. 4d–f and Extended Data Fig. 7). M3814 and AZD7648 inhibit DNA-dependent protein kinase (DNA-PK), whereas UbVi53 promotes 53BP1 degradation. These distinct NHEJ modulations may account for their additive effect. Consistent with this, combining optimized i53 variants with AZD7648 has been reported to further reduce NHEJ-mediated repair outcomes^57^.

The incorporation of UbVi53 independently of Cas9 (Extended Data Fig. 7a,b) highlights the modularity of the STEER platform. The flexibility may enable co-delivery of additional functional proteins for expanded applications. For example, co-packaging immune-modulatory molecules such as CD47^58,59^ alongside CAR knock-in constructs may further support *in vivo* CAR-T strategies.

The benefit of UbVi53 was locus-dependent in the STEER system, with HDR increased at *EEF1A1*, *B2M* and *GAPDH* but not at *EEF2* or *CD3* (Fig. 4d–h). HDR donor RNA and sgRNA copy numbers in particles, as well as reverse-transcribed donor cDNA levels in recipient cells, were comparable across formulations (Extended Data Fig. 7f). We nonetheless favour differences in the functional availability of editing components as a more likely explanation. Whereas electroporation can deliver RNPs and donors at near-saturating levels, individual editing components may remain limiting in the STEER system. Moreover, bulk qPCR reflects overall nucleic acid abundance rather than the availability of functional editing components at DNA break sites. Differences in the utilization of delivered components may therefore determine whether 53BP1 degradation can measurably increase HDR.

Another consideration is that 53BP1 contributes to repair fidelity by restricting DNA end resection, and its loss has been reported to shift repair towards mutagenic single-strand annealing^60^. Whether excessive end resection contributes to the lack of HDR enhancement at certain loci, particularly those embedded within repetitive sequence, remains to be determined. Indeed, the relative benefits of optimized i53 variants and DNA-PK inhibition have been reported to vary across target sites, reflecting the context-dependent interplay between DNA repair pathways^57^.

Across the tested housekeeping loci, HDR efficiency was consistently higher at *EEF1A1* compared with *GAPDH* and *EEF2*, despite similar indel frequencies (Extended Data Fig. 4g). Donor template abundance was comparable between *EEF1A1* and *GAPDH* (Supplementary Fig. 6i, j), suggesting that locus-specific context rather than template availability drives this difference. Compared with plasmid donor electroporation or AAV donor-mediated HDR, STEER-based donor delivery may be limited by the HDR template availability. Under donor-limiting conditions, utilization of HDR templates may depend on the repair kinetics associated with each sgRNA targeting contexts. As we previously demonstrated, NHEJ occurs more rapidly than HDR, followed by microhomology-mediated end joining (MMEJ)^31^. sgRNAs associated with predominant NHEJ +1 bp outcomes such as sgGAPDH and sgEEF2^61^ may undergo rapid end joining, that limits the temporal window for HDR and reduces donor utilization. In contrast, sgRNAs with MMEJ-dominant profiles such as sgEEF1A1, may allow HDR to occur prior to slower repair pathways, resulting in higher donor utilization (Supplementary Fig. 8). This interpretation is consistent with our previous findings^31^ and may partly explain the locus-dependent differences in HDR efficiencies observed here.

Compared with conventional lentiviral CAR delivery or LNP-based transient CAR mRNA expression, targeted integration at a predefined genomic locus via HDR yields more homogenous CAR expression across the cell product and more predictable product function^47,48^. STEER enables CRISPR-mediated CAR integration at the TCR loci under endogenous regulatory elements, which may support more controlled CAR expression and lineage-restricted CAR expression *in vivo*^62^.

HDR efficiency decreased as transgene payload size increased. This effect appeared less pronounced with DNA-based donor systems such as AAV or plasmids^23,45^. RNA donor copy numbers in STEER particles and levels of reverse-transcribed donor cDNA in recipient cells were comparable across payload sizes (Extended Data Fig. 8g), suggesting that reduced donor abundance alone is unlikely to account for the lower HDR. The longest HDR donor used in this study was approximately 4.1 kb, well below the packaging capacity of lentiviral vector. However, qPCR-based detection does not assess the integrity or full-length completion of reverse-transcribed donor molecules. Thus, additional mechanisms limiting the use of larger donors remain to be investigated.

We evaluated the function of STEER-generated *TRAC*-CAR T cells in co-culture with Nalm6 cells. Untreated T cells showed substantial background activity against Nalm6, which may reflect CD19-independent alloreactive killing of allogeneic target lines by activated T cells^63^. This background was transient and did not result in sustained target-cell control, whereas STEER generated *TRAC*-CAR T cells maintained suppression of Nalm6 cells throughout the 158 h co-culture (Fig. 6c,d). Lentiviral CAR T cells, matched to the same initial CAR^+^ frequency, suppressed target cells to a comparable level. This is consistent with previous reports of no significant difference in *in vitro* cytotoxicity or proliferation between TRAC-CAR and randomly integrated CAR T cells, however, *TRAC*-CAR T cells exhibited markedly reduced exhaustion marker expression *in vivo*^48^. STEER *TRAC*-CAR T cells retained cytotoxic function after prolonged *in vitro* culture of approximately 30 days (Fig. 6b).

In summary, STEER provides a simple and efficient platform for HDR-mediated genome editing. By enabling co-delivery of Cas9 RNPs, an HDR donor template and an optional repair-pathway modulator in a single formulation, STEER may support applications requiring targeted integration of large genetic payloads and facilitate the clinical translation of CRISPR-based gene therapies.

## Methods

### Ethics statement

All work with primary human cells was performed in accordance with institutional and national regulations and with the Declaration of Helsinki, under protocols approved by the Swedish Ethical Review Authority (Etikprövningsmyndigheten): human CD34^+^ HSPCs, Dnr 2021-03715; primary human T cells, Dnr 2023-06187-01. CD34^+^ HSPCs were obtained from mobilized peripheral blood from healthy donors with written informed consent. Primary T cells were isolated from buffy coats remaining after the preparation of blood products from healthy volunteer blood donors who had consented to the use of residual material for research; no blood was drawn for the purpose of this study.

### Plasmid cloning

All optimized scaffold, sgRNA, and U6 promoter sequences were synthesized (Integrated DNA Technologies, USA) and cloned into a pUC backbone using EcoRI and BamHI restriction sites. Cas9-loading constructs containing the original intein, intein29, or no intein were generated from previously published plasmids^21,38,39^ using EcoRI and Kpn2I. For Gag-based Cas9 constructs lacking intein, the intein sequence was removed by PCR, followed by assembly using the In-Fusion^®^ Snap Assembly Master Mix (Takara). Two UbVi53 (UbV^RF.9^i53 and UbV^NL.1^i53) sequences were synthesized by IDT and In-Fusion cloned to the N’ or C’ of Cas9. All expression constructs were verified by Sanger sequencing (Eurofins). PCR-derived constructs were additionally verified by whole-plasmid sequencing (Eurofins). Plasmids are available from the corresponding author upon reasonable request.

### STEER and HDRtemp-IDLV HDR donor construction

STEER or HDRtemp-IDLV donor vectors were based on a lentiviral backbone containing CMV promoter, long terminal repeats (LTRs), and WPRE. HDR donor cassettes consisted of a 2A peptide followed by either a fluorescent reporter (for HDR quantification) or an anti-CD19 CAR construct for CAR T cell generation and killing assays, flanked by ∼500–600 bp homology arms (HAs). To prevent background reporter expression driven by the vector backbone, HDR donor cassettes, including HAs and integrated ORFs, were inserted in the reverse orientation relative to the lentiviral backbone.

DNA fragments were amplified from human genomic DNA or plasmids using Q5^®^ High-Fidelity DNA Polymerase (NEB) and purified using Monarch Spin DNA Gel Extraction Kit (NEB). Fragments were assembled using In-Fusion^®^ Snap Assembly (Takara) according to the manufacturer’s instructions. Multiple clones were screened by colony PCR and verified by whole-plasmid Sanger sequencing (Eurofins). All HDR donor sequences are provided in Supplementary File 1.

### Cell line culture

HEK293T cells (ATCC, CRL-3216) were cultured in high-glucose DMEM (Gibco) supplemented with 10% fetal bovine serum (FBS; Gibco) and 1% antibiotic-antimycotic (anti-anti) (Gibco). HEK-SL, HeLa, HeLa-TL, and PANC1 CD19^+^-mNeonGreen-luciferase cells were maintained under the same conditions. Puromycin (0.8 μg/mL; Sigma-Aldrich) was used for selection where applicable.

K562, Jurkat (ATCC), and Nalm6 mNeonGreen-luciferase cells were cultured in RPMI-1640 medium supplemented with 10% FBS and 1% anti-anti. Cell density was maintained below 1 × 10^6^ cells/mL. All cells were maintained at 37 °C in a fully humidified incubator with 5% CO_2_.

### Human primary T cell isolation and culture

Peripheral blood samples were collected in accordance with institutional ethical guidelines and in compliance with all relevant ethical standards. Peripheral blood mononuclear cells (PBMCs) (Huddinge, Sweden) were isolated by density gradient centrifugation. CD3⁺ T cells were purified using EasySep^TM^ Human CD3⁺ Selection Kit II (Stemcell Technologies) according to the manufacturer’s protocol.

Cells were cultured in RPMI-1640 (with 10% FBS and 1% anti-anti) supplemented with 1% non-essential amino acids (NEAA, Gibco), 10 mM HEPES (Fisher Scientific), 10 mM sodium pyruvate (Gibco), 1 μM 2-mercaptoethanol (Gibco), and 10 ng/mL recombinant human IL-2 (R&D Systems). T cells were activated using anti-CD3/CD28 Dynabeads (Thermo Fisher Scientific) (Donor 1 and 2) or antibody (T Cell TransAct^TM^, human, Miltenyi Biotec) (Donor 3). Medium was refreshed every 2 days, and cell density was maintained below 1 × 10^6^ cells/mL. Activated T cells were kept in culture for 2–3 days before STEER transduction.

### Human CD34^+^ HSPC isolation and culture

Mobilized peripheral blood samples were collected in accordance with institutional ethical guidelines and in compliance with all relevant ethical standards. PBMCs were isolated by density gradient centrifugation. The CD34⁺ MicroBeads (Miltenyi Biotec) was used to purifiy the CD34⁺ HSPCs according to the instruction. Cells were cultured in StemSpan^TM^ SFEM II (Stemcell Technologies) supplemented with 100 ng/mL human recombinant SCF, TPO, and Flt3-Ligand (all from Miltenyi Biotec), and 1% Penicillin-Streptomycin (Gibco). Medium was refreshed every 2 days, and cell density was maintained at 5 × 10^5^ cells/mL. Freshly isolated HSPCs were kept in culture for 3 days before STEER transduction.

### Production of STEER particles, RNP-VLPs, HDRtemp-IDLVs, and lentivirus

HEK293T cells (2 × 10^7^) were seeded in 15-cm dishes one day prior to transfection. Plasmids were transfected using polyethyleneimine (PEI MAX; Polysciences) at a 3:1 PEI:DNA ratio. For STEER production, five plasmids were co-transfected per dish: 20 μg pPAX2-D64V (Addgene 63586), 5 μg VSV-G plasmid, 5 μg Cas9-loading construct (Gag-, VSV-G-, or TSPAN2-based containing the original intein, intein29, and/or UbVi53 as indicated), 10 μg U6-sgRNA plasmid, and 10 μg HDR donor plasmid. See Fig. 2a,c. These ratios were optimized as shown in Supplementary Fig. 3.

For RNP-VLP production, the HDR donor plasmids were omitted, and 5 μg standalone VSV-G, 5 μg Cas9-loading plasmids, and 20 μg U6-sgRNA plasmids were used (Fig. 1a, left). For HDRtemp-IDLV production, cells were transfected with 10 μg VSV-G plasmids and 20 μg HDR donor together with D64V helper plasmids (Fig. 1a, right). For lentiviral CAR T cell generation, 20 μg PAX2 (Addgene 35002), 10 μg VSV-G, and 20 μg CAR transgene plasmids with LTRs (Addgene 135991) were used for lentivirus production.

At 15–18 h post-transfection, the medium was replaced with fresh DMEM containing 10 mM sodium butyrate (Sigma). After 6 h, medium was replaced again with fresh DMEM. At 48 h after transfection, supernatants were collected and filtered through 0.45-μm filters (VWR). Particles were pelleted by centrifuged at 50,000 × g for 90 min at 4 °C, and resuspended in appropriate culture medium for recipient cells.

### Nanoparticle tracking analysis (NTA)

Particle concentrations were determined by nanoparticle tracking analysis using a ZetaView instrument (Particle Metrix, Germany). Samples were diluted 1:5,000 or 1:10,000 in DPBS (Gibco) and analyzed using the default VLP settings. Measurements were acquired at 11 positions per sample and 30 frames per position. Particle concentrations were calculated from three independent runs.

### Quantification of HDR donor RNA and sgRNA copies in particles

RNA was extracted from 50 μL of STEER or HDRtemp-IDLV preparations using Maxwell^®^ RSC miRNA Plasma and Serum Kit (Promega) according to the manufacturer’s instructions. Reverse transcription was performed using High-Capacity cDNA Reverse Transcription Kit (Applied Biosystems).

Standard curves were generated using serial dilutions of corresponding HDR donor plasmids or U6-sgRNA plasmids (10^2^–10^9^ copies/μL). qPCR reactions were performed in total of 20 μL using the indicated primer pairs (0.5 μM) (Supplementary File 2), cDNA template, and PowerUp^TM^ SYBR^TM^ Green Master Mix (Thermo Fisher Scientific). Amplification was performed on a Bio-Rad Real-Time PCR system under the following conditions: 95°C for 10 min, followed by 40 cycles of 95 °C for 15 s and 60 °C for 60 s. A melting curve analysis was performed after amplification to confirm the specificity of PCR products. HDR donor or sgRNA copy numbers in particle samples were calculated from the corresponding standard curve and NTA results.

### STEER, VLP/IDLV, and lentivirus transduction

Adherent cells were seeded at 1 × 10^4^ cells/well in 96-well tissue-culture (TC) plates (Sarstedt) with 100 μL medium per well. Suspension cells, including Jurkat, K562, primary T cells, and HSPCs were seeded at 2.5–5 × 10^4^ cells/well at a density of 0.5 or 1 × 10^6^ cells/mL in non-TC plates. Particles were added directly to cell cultures at doses determined by either particle number measured by NTA or HDR donor RNA copy number measured by RT-qPCR. For selected experiments in primary T cells as indicated, and HSPCs, plates were coated with Retronectin (Takara) according to the manufacturer’s instructions, and 5 μg/mL protamine sulfate (PS, Sigma) was added to enhance transduction. Medium was replaced 24 h after particle administration. For lentiviral CAR T cell generation, activated T cells were transduced with 30 to 50 μL lentivirus suspension with Retronection and 5 μg/mL PS.

### AAV6 production and purification

A triple plasmid transfection protocol was used in combination with density gradient ultracentrifugation to produce and purify recombinant AAV6 vectors^64^. Briefly, HEK293T cells at 80–90% confluency were transfected with PEI MAX and AAV plasmids at a molar ratio of 1:1:1: helper plasmid (Cell Biolabs), pRepCap6 (Addgene 110770), and the AAV2 ITR-flanked B2M-P2A-eGFP HDR donor vector. A total of 50 μg of plasmid DNA was used per 15-cm dish. Four hours after transfection, the medium was replaced with DMEM containing 2% FBS and 1% Anti-Anti.

Culture supernatant and the producer cells were harvested 72 h after transfection and processed separately before being combined. HEK cells were lysed by four freeze-thaw cycles (70% ethanol dry-ice bath and 37°C water bath) in PBS supplemented with 150 mM NaCl and 50 mM Tris-HCl. Freeze-thawed cells were centrifuged at 3700 g for 20 min at room temperature and supernatant were filtered through 0.45 μm PES filters (VWR). The cell culture supernatant was filtered through 0.45 μm PES filters and precipitated overnight at 4°C using 40% w/v polyethylene glycol (PEG, 8000, Sigma-Aldrich) supplemented with 2.5 M NaCl (Sigma-Aldrich). The PEG precipitate was pelleted by centrifugation at 2500 g, 1.5 h, 4°C, pooled with the cell lysate, and treated with 50 U/mL Pierce Universal Nuclease for Cell Lysis (Thermo Fisher Scientific) for 30 min at 37°C.

The AAV6 vectors were further purified by iodixanol density gradient ultracentrifugation. Gradients were prepared in 39 mL Quick-Seal centrifuge tubes (Beckman Coulter) with, from bottom to top, 10 mL of 60% iodixanol containing 0.45% phenol red (Sigma); 6.7 mL of 40% iodixanol diluted in PBS supplemented with 2.76 mM MgCl_2_, and 2 mM KCl (PBS-MK); 5 mL of 25% iodixanol in PBS-MK containing 0.25% phenol red; and 4.5 mL of 15% iodixanol in PBS-MK containing 1 M NaCl. The nuclease-treated material was loaded on the top of the gradient and PBS was added to fill the tubes and centrifuged at 350,000 g for 1.5 h at 10°C. The AAV-containing 40% fraction was collected, and iodixanol was removed using Amicon Ultra Centrifugal Filters (MWCO 100 kDa, Sigma). Filters were washed twice with PBS supplemented with 0.001% Pluronic F-68 (Fisher Scientific). Purified AAV vectors were aliquoted and stored at –80°C.

The AAV6 vector titers were determined by qPCR analysis using the vector plasmids as standards. Samples were treated with DNase I for 30 min at 37°C to remove residual DNA. Primers targeting the eGFP transgene were used with the linearized donor plasmid as a standard.

### RNP electroporation and AAV6 transduction

SpyFi^TM^ Cas9 (10.0 mg/mL, 62 µM) was purchased from Aldevron. *B2M*-sgRNA powder was acquired from IDT and was dissolved with nuclease-free water at a final concentration of 100 µM. For a standard dose, Cas9 RNPs were prepared immediately before electroporation by incubating 60 pmol (0.97 μL) Cas9 with 120 pmol sgRNA (1.2 μL) (2:1 sgRNA to Cas9 molar ratio) at room temperature for 10 min. As sgRNA was in two-fold excess, this yielded 60 pmol of RNP complexes. To compare editing at matched STEER sgRNA delivery, the assembled RNP was serially diluted in P3 buffer (Lonza) and the same volume was added to every electroporation, giving 361,328 RNPs per cell (100-fold dilution) and 58,753 RNPs per cell (615-fold dilution). The latter matches sgRNA copies per cell delivered by STEER.

The electroporations were performed using a Lonza 4D nucleofector according to the manufacturer’s instructions with modifications. 18 μL buffer mixed with RNPs per reaction was used. For T cells, the P3 Primary Cell 4D-Nucleofector^TM^ X Kit (Lonza) and program EH-115 were used. Three days after initiating activation, the CD3/CD28 Dynabeads were magnetically removed, and 1×10^6^ cells were used for each electroporation. Following electroporation, the cuvettes were incubated at 37°C for 5 min. Cells were counted again and resuspended in fresh medium with Dynabeads at 1×10^6^ cells/mL according to the post-electroporation viability.

Immediately after electroporation, 1×10^4^ cells were plated per well in 50 μL medium in a 96-well plate, matching the cell number and volume used for STEER treatment in Extended Data Fig. 9. For HDR editing, the AAV6 donor vector was added at an MOI of 25,000 (vg/cell, 2.5×10^8^/well). The AAV6-containing medium was removed 24 h after electroporation.

### Target amplification, sequencing, and analysis of indels

Genomic DNA was extracted as previously described^31^. In brief, approximately 1 × 10^5^ cells were lysed in 20 μl digestion buffer containing 100 mM NaCl (Sigma), 10 mM Tris (pH 8.0) (Gibco), 5 mM EDTA (Thermo Scientific), 0.5% Tween-20 (Sigma), and proteinase K (final concentration 1 mg/mL, Thermo Scientific). Lysates were incubated at 56°C for 60 min, followed by 95 °C for 10 min to inactivate proteinase K. Samples were diluted with an equal volume of nuclease-free water, brief centrifuged, and 1 μL of the supernatant was used as a template for PCR amplification.

To minimize amplification artifacts arising from residual reverse-transcribed episomal HDR templates, the primary PCR was performed using primers positioned outside the corresponding homology arms (HAs). Amplification was performed using Q5^®^ High-Fidelity DNA Polymerase (NEB) under the following conditions: 98 °C for 2 min, followed by 30 cycles of 98 °C for 30 s, 64 °C for 30 s, and 72 °C for 90 s. PCR products were verified by electrophoresis on 1% agarose gels.

Primary PCR products were diluted 1:100 in nuclease-free water. Secondary PCR was performed using 1 μL of diluted primary PCR product under the following conditions: 98 °C for 2 min, followed by 30 cycles of 98 °C for 20 s, 64 °C for 20 s, and 72 °C for 30 s. PCR products were prepared for Sanger sequencing according to Eurofins Genomics instructions using either forward or reverse sequencing primers. Primer sequences are listed in Supplementary File 2.

Indel frequencies and repair outcomes were analyzed using the Inference of CRISPR Edits (ICE) tool (Synthego). Cells were harvested 3 days after RNP-VLP transduction. Sanger sequencing chromatograms (.ab1 files) were analyzed using the ICE web platform. ICE scores were used to quantify editing efficiencies and characterize DNA repair outcomes.

### Quantification of reverse-transcribed HDR donor cDNA in recipient cells

Cells were harvested at 24 h after STEER transduction. Whole DNA was harvested using the proteinase K lysis method described above. qPCR amplification was performed using a Bio-Rad Real-Time PCR system. ACTB was used as an internal reference gene (ACTB-F: TCGTGCGTGACATTAAGGAG; ACTB-R: GGCAGCTCGTAGCTCTTCTC). Each 20-μL reaction contained the indicated primer pairs (0.5 μM), 2 μL DNA template, and PowerUp SYBR Green Master Mix (Thermo Fisher Scientific). Thermal cycling was performed at 95 °C for 10 min, followed by 40 cycles of 95 °C for 15 s and 60 °C for 60 s. Melting curve analysis was performed to confirm amplification specificity. Primer sequences are listed in Supplementary File 2.

### Digital PCR analysis of targeted genomic integration

Genomic DNA was extracted as described above. Digital PCR was performed using a Qiacuity 4 Digital PCR system (Qiagen). For each targeted locus, one integration-specific primer was positioned outside of the HAs and the other one was on non-genomic HDR cassette (2A-mNeonGreen or CAR) to distinguish genomic knock-in events from residual episomal donor DNA. Human *RPP30* was used as an internal reference gene.

Each 40 μL reaction contained primer pairs for the target locus and *RPP30* at 800 nM, corresponding probes at 400 nM, 20 ng DNA template, and 4× QIAcuity Probe Master Mix (Qiagen). Thermal cycling was performed at 95 °C for 2 min, followed by 50 cycles of 95 °C for 30 s, 54 °C for 15 s, 72 °C for 75 s. Primer and probe sequences are listed in Supplementary File 2.

### Small molecules

M3814 (Selleck Chemicals) and AZD7648 (Fisher Scientific) were dissolved in dimethyl sulfoxide (DMSO; Sigma) to prepare stock solutions and diluted to working concentrations (M3814, 5 μM; AZD7648, 1 μM) in cell culture. Medium was replaced 24 h after small-molecule treatment.

### Flow cytometry

Flow cytometry was performed using a MACSQuant 16 flow cytometer system (Miltenyi Biotec, Germany). Samples were analyzed 2–3 days after particle administration or at the indicated experimental time points. The FITC channel was used to quantify the percentage of eGFP⁺ or mNeonGreen⁺ cells.

Adherent cells including HEK293T-SL, HeLa, and HeLa-TL cells, were detached using trypsin-EDTA (Fisher Scientific) and resuspended in 100 μL DMEM containing 1.5% FBS and DAPI (Thermo Fisher Scientific). For primary T cells, Dynabeads were removed magnetically prior to staining.

For TCR, CD3, CD34, and CAR staining, cells were washed twice with PBS containing 2% FBS and incubated with antibodies diluted in the same buffer for 30 min at 4 °C in the dark. The following antibodies were used: anti-human TCRα/β (clone IP26, APC, eBioscience), anti-human CD3 (clone SK7, APC or FITC, eBioscience), anti-human CD34 (Clone 563, APC BD Pharmingen), and anti CD19-CAR antibody (FMC63 idiotype, APC, REAfinity^TM^, Miltenyi Biotec). Cells were washed once and resuspended in PBS containing 2% FBS and DAPI (Thermo Scientific) prior to acquisition. Data were analyzed using FlowJo software.

### In vitro target-cell cytotoxicity assays

At the indicated time points after STEER-mediated gene editing, bulk STEER-generated HDR *TRAC*-CAR T cell populations containing the indicated proportions of CAR^+^ cells were mixed with either Nalm6 leukaemia cells or CD19^+^ PANC1 pancreatic carcinoma target cells at the indicated effector-to-target (E:T) ratios in 96-well plates. Each well contained 5 × 10^4^ target cells together with the indicated number of T cells. Lentiviral-generated CAR T cells were diluted with untreated T cells to match the initial CAR^+^ fraction of the corresponding STEER-generated *TRAC*-CAR T cell population.

Target-cell viability was quantified by luciferase-based measurements at 48 h for Nalm6 and 72 h for PANC1, using a GloMax luminometer. Cells were lysed in 0.1% Triton X-100, and lysates were mixed with luciferase assay substrate (Promega) immediately before measurement. Loss of target-cell signal was calculated as: 100 × [1 − (viable target-cell signal in the experimental condition / viable target-cell signal in the no-T-cell control)]. Because this readout is based on luciferase signal relative to a no-T-cell control, it does not distinguish killing from inhibition of target-cell growth.

For Incucyte analysis, target cells were seeded at 1 × 10^5^ cells per well in Corning® CellBIND® 96-well Flat Clear Bottom Black Polystyrene Microplates and co-cultured with T cells from day 8 after activation. Medium was added or replaced every 2 days as required. mNeonGreen^+^ target-cell confluence was recorded over time. The transient reduction in signal observed across all experimental groups at ∼65 h (Fig. 6c and Extended Data Fig. 10c–e) resulted from medium replacement.

### Statistics and reproducibility

Statistical analyses were performed using GraphPad Prism 8. Data are presented as mean ± s.d. unless otherwise indicated. The statistical tests used for individual experiments are specified in the corresponding figure legends. Statistical significance was defined as follows: \**P* < 0.05; \*\**P* < 0.01; \*\*\**P* < 0.001; \*\*\*\**P* < 0.0001; n.s., not significant.

Reproducibility of editing efficiencies was assessed by scatterplot comparison between two independent biological replicates in HeLa-WT cells following RNP-VLP and HDRtemp-IDLV treatment (Extended Data Fig. 1c). Correlation and linear regression analyses were performed using Pearson’s correlation coefficient.

For panels involving multiple particle-production batches, data were analyzed using a two-way mixed-effects model (REML) followed by multiple-comparison testing. For datasets meeting the relevant assumptions, unpaired multiple *t*-tests, one-way ANOVA, or two-way ANOVA were applied as appropriate. All datasets used for statistical testing were assessed to meet the assumptions of normality.

## Use of Large Language Models (LLMs)

ChatGPT and Claude were used solely for language polishing of the manuscript. All scientific content and interpretation were generated and verified by the authors.

## Data availability

All the data generated in this study are provided in the Supplementary Information. Materials are available through material transfer agreement (MTA) submitted to J.Z.N. and Y.F.

## Acknowledgements

This study was supported by the Swedish Society for Medical Research (SSMF) postdoc grant (PG-23-0357), Alex and Eva Wallströms foundation (2025-00500), Dr Åke Olssons foundation (2026-00237), Aroseniusfonden awarded to Y.F.; Åke Wiberg Foundation (M25-0182) awarded to Y.L. (Yang Liu); CIMED junior investigator grant (FoUI-988637) awarded to X.L; J.Z.N. was supported by the Swedish Research Council (Research Council 2024-02850), an SSMF start-up grant (SG-25-0181-B-H-01), a Cancerfonden project grant (25 4639 Pj 01 H), a CIMED junior research grant, and support from the Erling Persson Foundation. We thank the late Dr. Wei Zhang (University of Guelph, Canada) and his former laboratory members Dr. Bayonle Aminu and Julia E. Fux for providing the UbVIP-i53 sequences.

## Author contributions

Y.F. conceived experimental approaches, designed and performed the majority of experiments, analyzed and interpreted all data, and wrote the manuscript. J.S.S. established the *in vitro* cytotoxicity assays, provided primary human T cells across multiple experiments, and contributed to CAR-T cell functional experiments. Y.L. (Yang Liu) designed *B2M* sgRNA and HDR donor construct, performed CD34^+^ HSPC isolation, produced AAV6, and contributed to dPCR. I.C. contributed to Incucyte-based live-cell imaging assay and provided primary human T cells. M.A.D. contributed to luciferase-based cytotoxicity assays and contributed to data acquisition for Fig. 6b. E.A.B. contributed to the writing of AAV6 production method. E.A. provided access to the Incucyte. R.F. obtained ethical permit for the use of primary human CD34⁺ HSPCs and provided access to the material. W.A.N. contributed to the design of the *TRAC* HDR donor. E.A.B., J.G., H.Z., V.W.Q.H., Y.L. (Yong Liu), Z.D., and X.L. provided cells, plasmids, antibodies or other material and reagents. S.E.-A. provided project administration and supervision, and revised the manuscript. X.L. developed the Cas9-loading strategy underlying the STEER platform, contributed to study design, and critically revised the manuscript. J.Z.N. conceived the study, supervised the project, contributed to study design and data interpretation, and revised the manuscript. All authors reviewed and approved the final manuscript.

---

**Extended Data Fig. 1.**
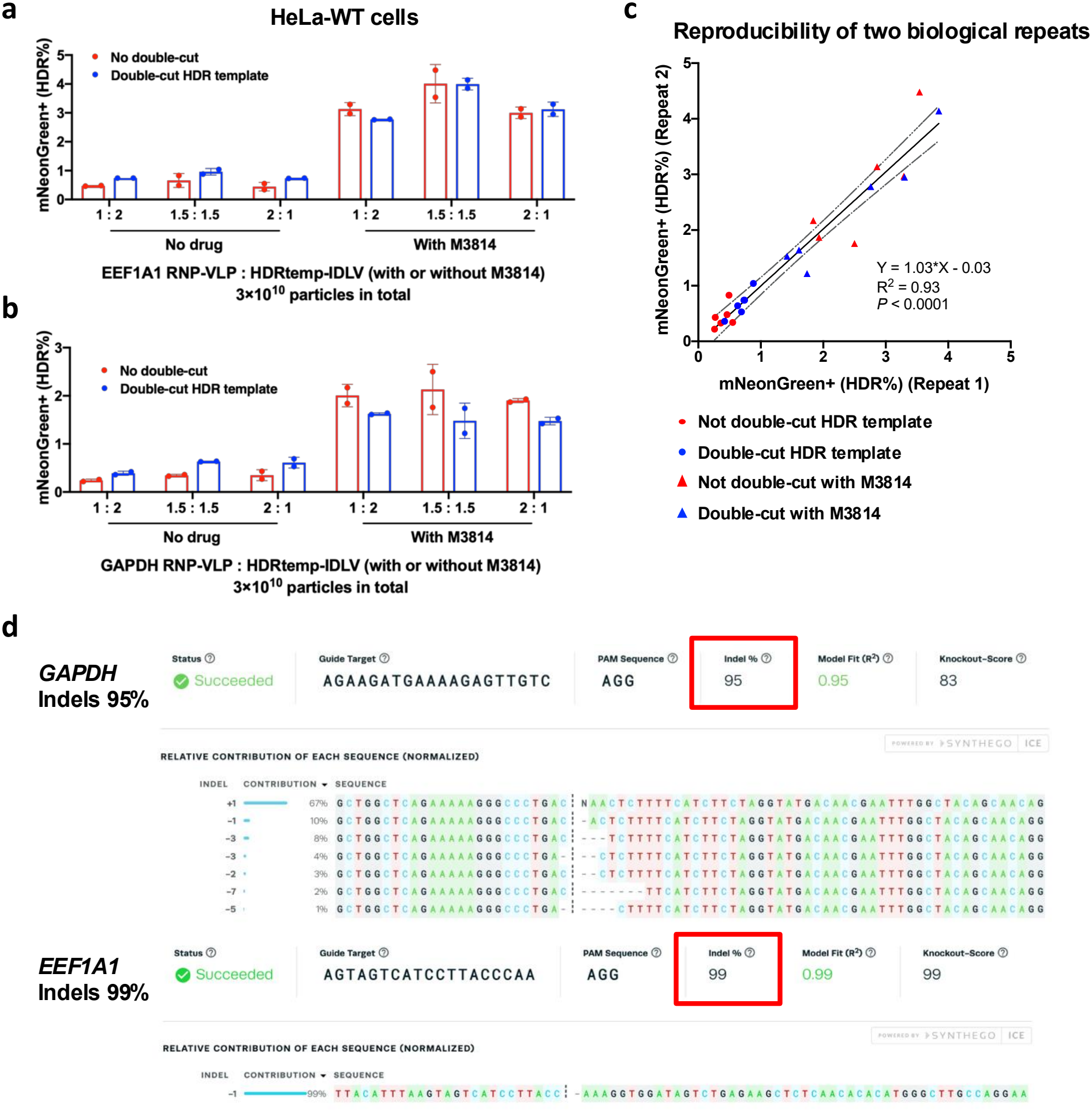
Evaluation of HDR donor design in the dual-particle system. **a,b,** Comparison between non-double-cut and double-cut HDR donor designs at *EEF1A1* (**a**) and *GAPDH* (**b**) in HeLa cells. n=2. **c**, Reproducibility of dual-particle-mediated HDR editing at *EEF1A1* and *GAPDH*, assessed by Pearson correlation and linear regression analysis of two biological replicates. **d**, ICE analysis of indels induced by 3×10^10^ RNP-VLPs in HeLa-TL cells.

**Extended Data Fig. 2.**
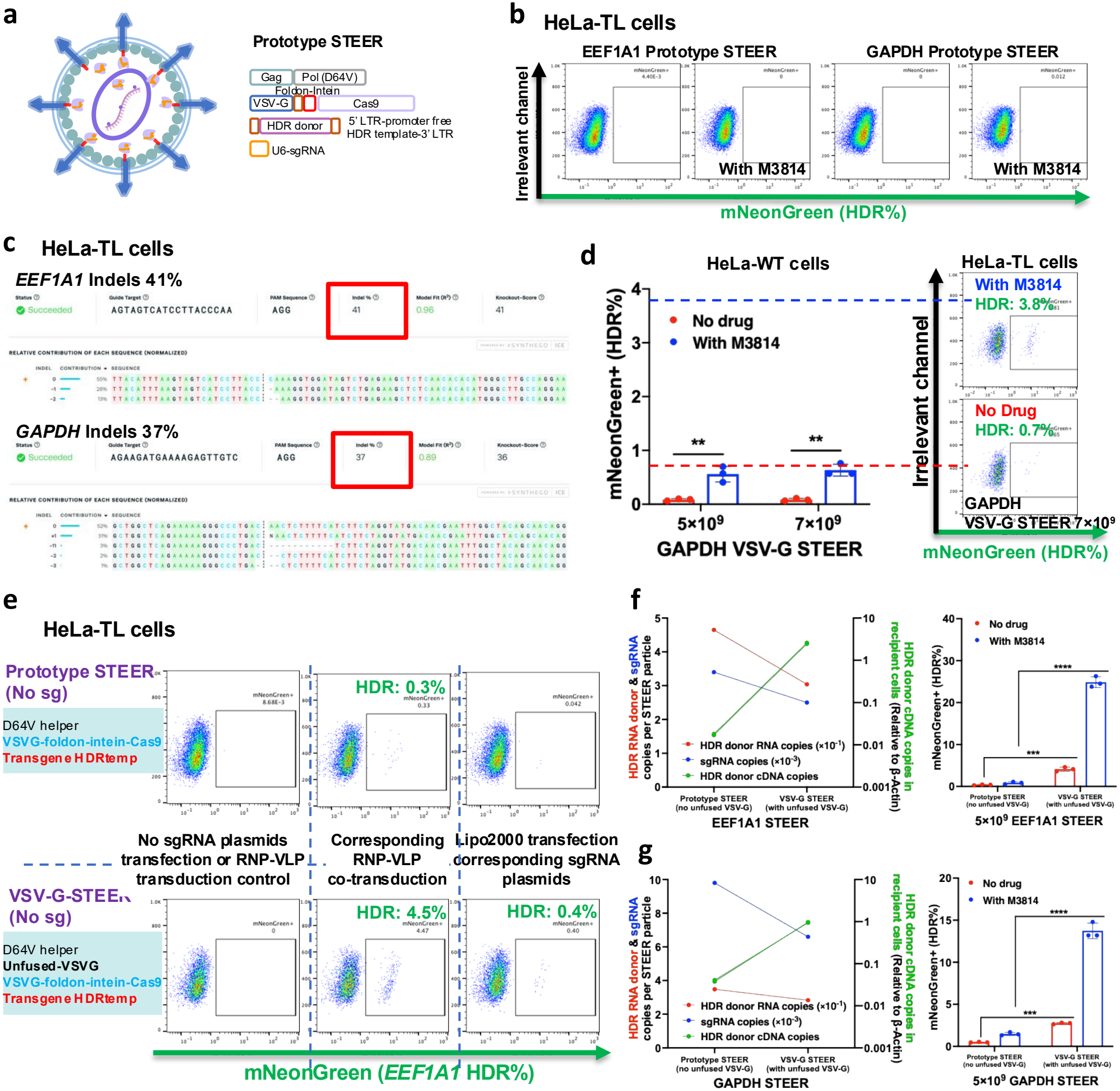
Standalone VSV-G is required for STEER-mediated HDR. **a**, Schematic of prototype STEER particles lacking standalone VSV-G. **b,c,** Prototype STEER produces no detectable HDR (**b**) but supports indel formation (**c**). **d**, HDR mediated by VSV-G-STEER at *GAPDH* in HeLa-WT cells (left) and HeLa-TL cells (right). HDR efficiency is higher in HeLa-TL cells compared with HeLa-WT cells. **e**, Orthogonal experiments showing that the absence of HDR with prototype STEER is not explained by insufficient sgRNA loading: supplementary delivery of sgRNA or RNPs rescues HDR with VSV-G-based STEER but not with prototype STEER. HDR efficiencies were determined by FACS 7 days after transduction. **f,g**, RT-qPCR quantification of HDR donor RNA and sgRNA copies in STEER particles, and qPCR quantification of reverse-transcribed HDR donor cDNA in recipient Jurkat cells 24 hrs after transduction. STEER containing standalone VSV-G generated substantially higher levels of donor-derived cDNA and resulted in higher HDR efficiencies. Three technical replicates were performed in RT-qPCR and qPCR. Two-way ANOVA followed by multiple comparison was performed. n=3. *\*\*\*\*P* < 0.0001; *\*\*\*P* < 0.001; *\*\*P* < 0.01; *\*P* < 0.05; n.s., *P* ≥ 0.05. Data are shown as mean ± s.d.

**Extended Data Fig. 3.**
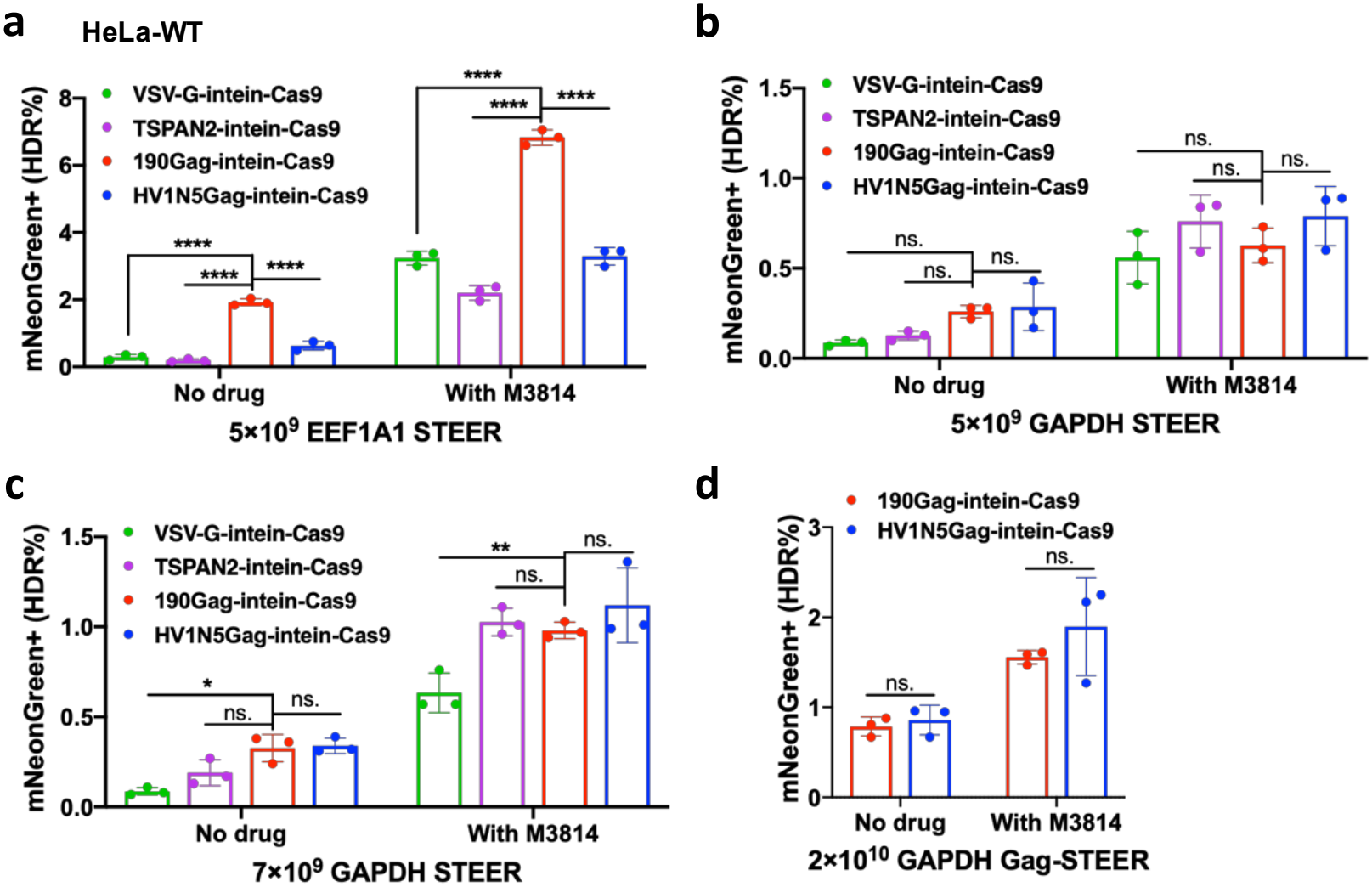
Optimization of Cas9 loading strategies. Gag-STEER improves HDR efficiencies compared with VSV-G-STEER in HeLa-WT cells at *EEF1A1* (**a**) and *GAPDH* (**b**–**d**). Two-way ANOVA followed by multiple comparison was performed. n=3. *\*\*\*\*P* < 0.0001; *\*\*\*P* < 0.001; *\*\*P* < 0.01; *\*P* < 0.05; n.s., *P* ≥ 0.05. Data are shown as mean ± s.d.

**Extended Data Fig. 4.**
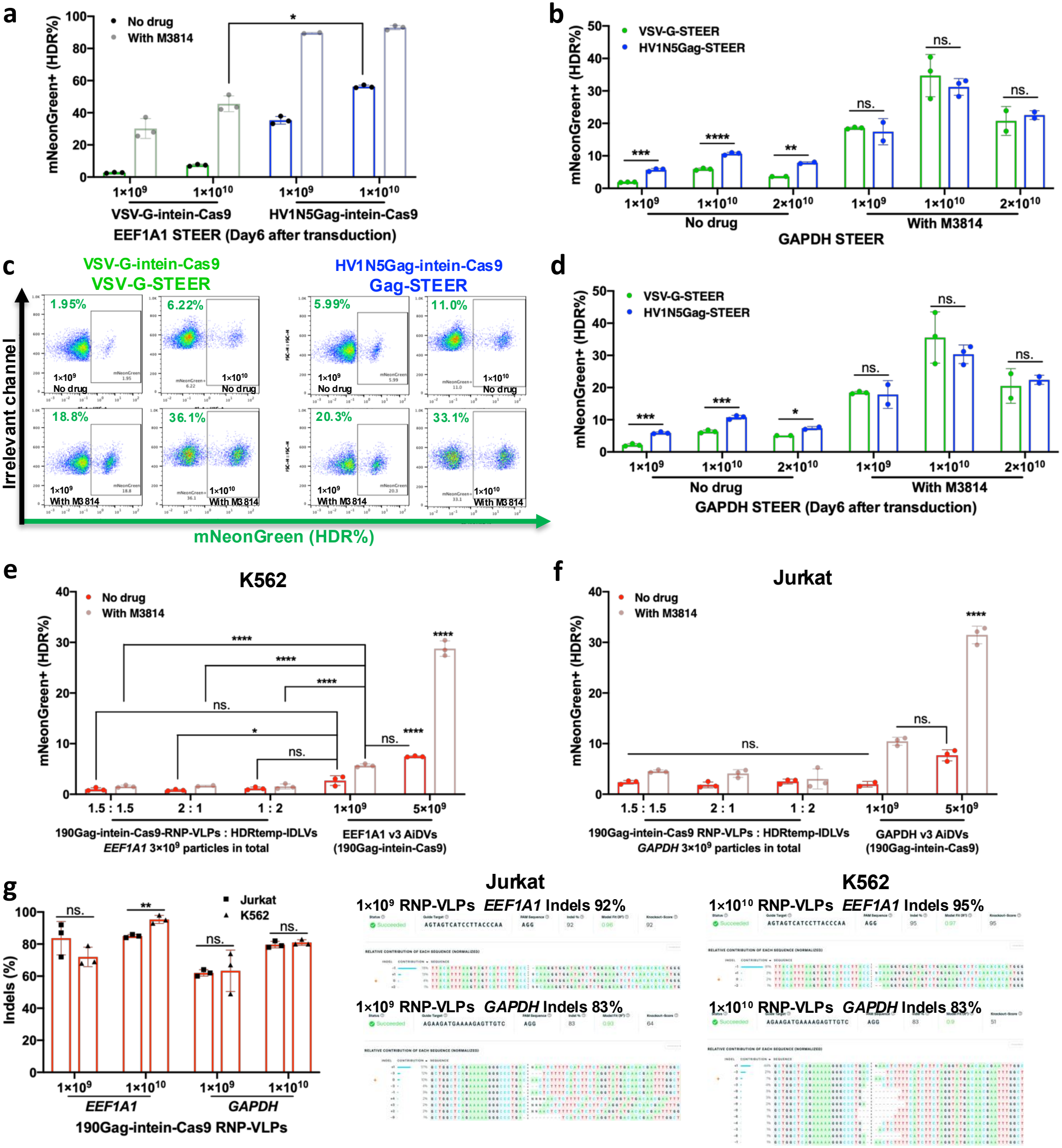
Enhanced HDR mediated by Gag-STEER in Jurkat and K562 cells. **a–d**, Gag-STEER mediates higher HDR efficiencies compared with VSV-G-STEER in Jurkat cells at *EEF1A1* (**a,c**) and *GAPDH* (**b,d**). Unpaired multiple *t*-tests were performed. **e,f**, STEER achieves higher HDR than dual-particle delivery systems in K562 and Jurkat cells. Two-way ANOVA followed by multiple comparison was conducted. HDR efficiencies were determined by FACS 3 days and 6 days after transduction. **g**, Comparable indel frequencies at *EEF1A1* and *GAPDH* induced by RNP-VLPs in Jurkat and K562 cells. Genomic DNA was harvested 3 days after transduction. Unpaired multiple *t*-tests were performed. n=3. *\*\*\*\*P* < 0.0001; *\*\*\*P* < 0.001; *\*\*P* < 0.01; *\*P* < 0.05; n.s., *P* ≥ 0.05. Data are shown as mean ± s.d.

**Extended Data Fig. 5.**
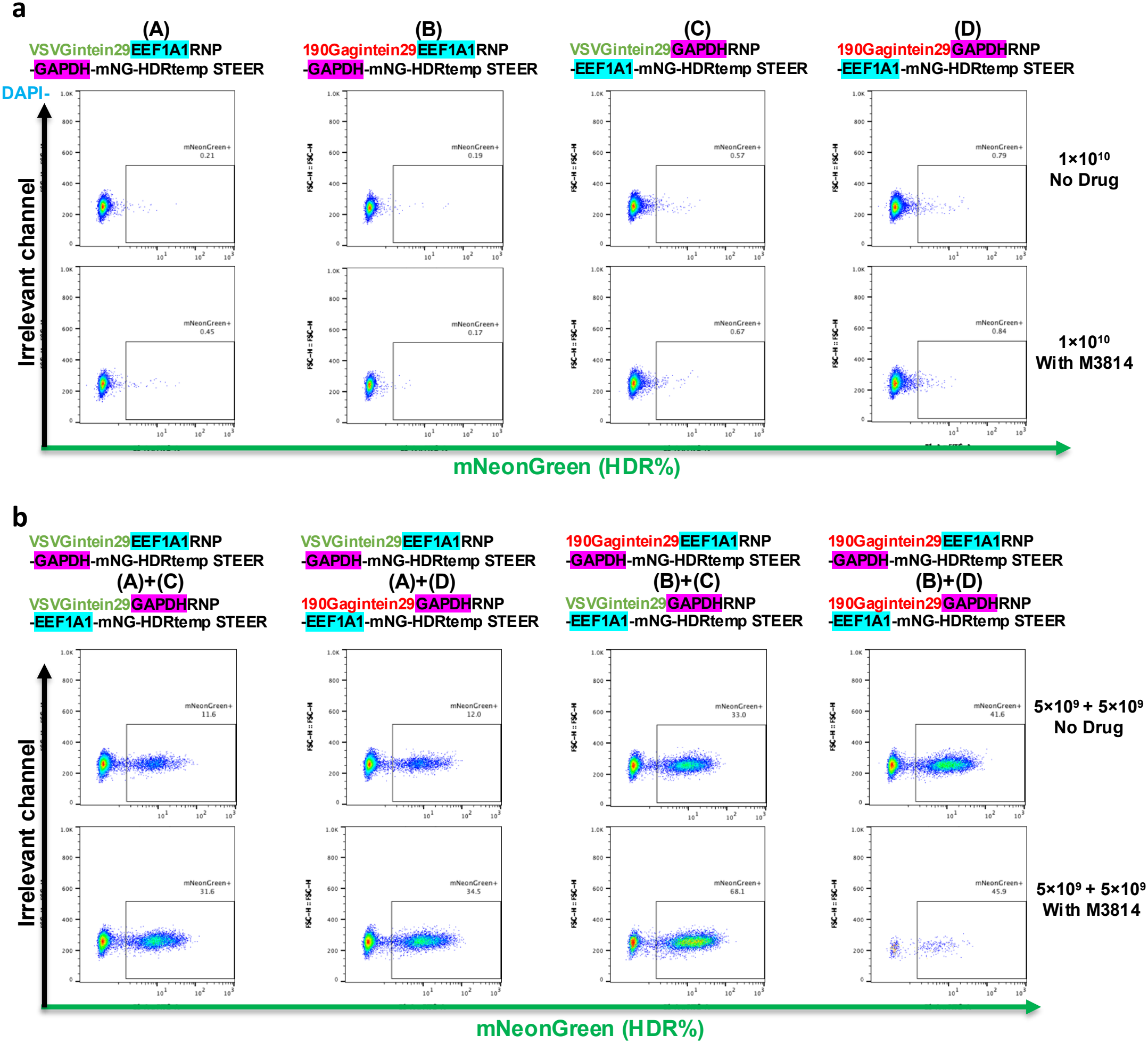
Validation of HDR specificity by mismatched sgRNA and HDR donor combinations in STEER-mediated delivery. **a**, Four STEER formulations carrying mismatched sgRNAs and HDR donor template combinations (sgEEF1A1 paired with *GAPDH* HDR donor, or vice versa) using either VSV-G- or 190Gag-intein29-based Cas9 loading show no or minimal background fluorescence. **b**, Efficient HDR was achieved when STEER particles carrying matched sgRNAs and HDR donor templates were combined, further increased by M3814 treatment. HDR was quantified by FACS 3 days after transduction.

**Extended Data Fig. 6.**
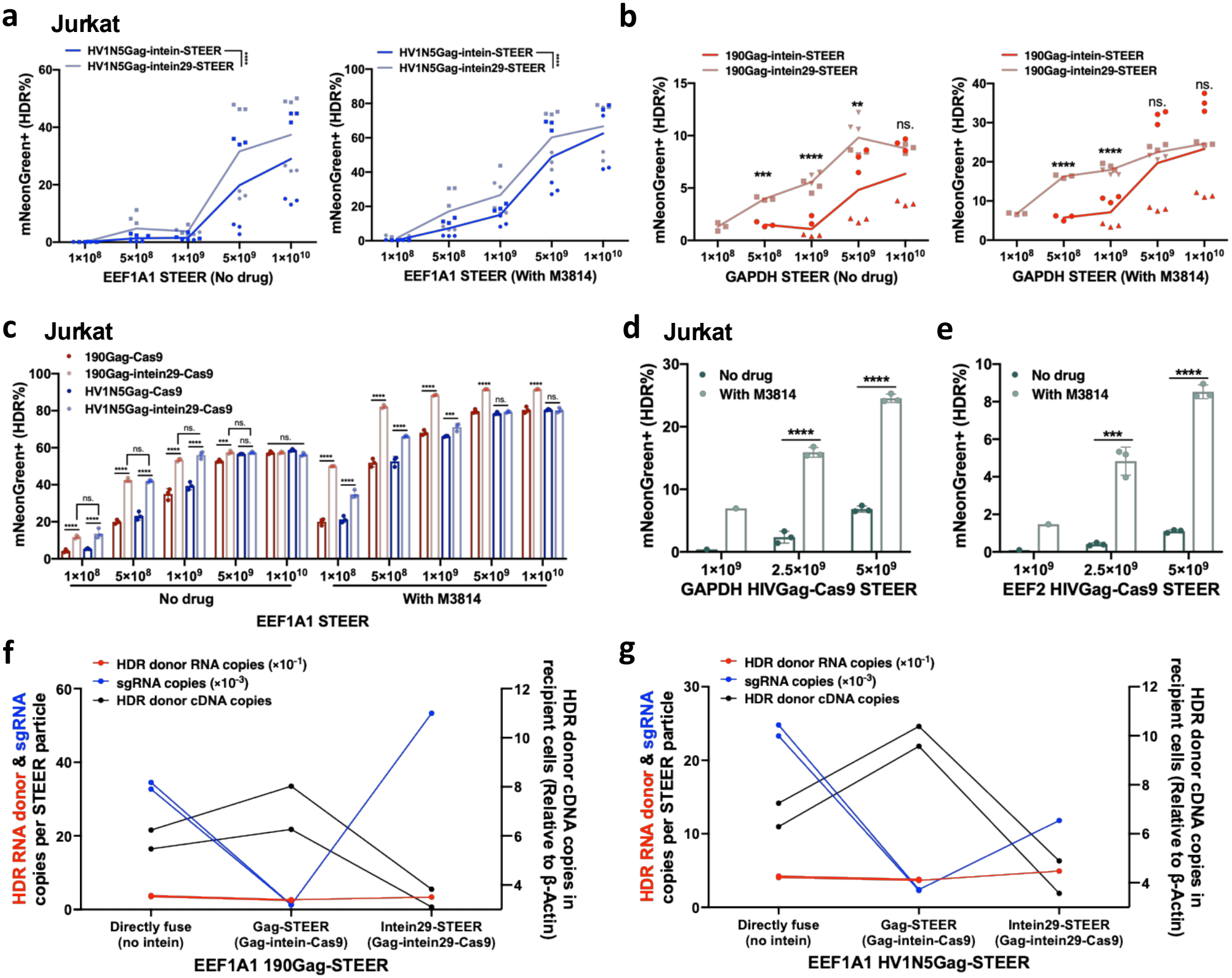
Gag-intein29-Cas9 STEER enhance HDR editing across loci. **a,** Normalized HDR efficiencies mediated by Gag-intein-Cas9 or Gag-intein29-Cas9 STEER across a range of doses (1×10^8^, 5×10^8^, 1×10^9^, 5×10^9^, and 1×10^10^ particles). HDR efficiencies were normalized to the mean of 190Gag-intein-Cas9 STEER within each batch. Data were collected from 2–4 independent batches (n = 6–12). Data were analyzed using a two-way mixed-effects model (REML) followed with multiple comparisons. **b,** HDR efficiencies mediated by Gag-intein-Cas9 and Gag-intein29-Cas9 STEER at *GAPDH* across a range of doses. Different symbols (circle, square, triangle, and inverted triangle) represent data points from individual production batches. Data were analyzed with REML followed by multiple comparisons. n=3–12. **c**, Comparison of HDR efficiencies between Gag-intein29-Cas9 and Gag-(GS linker)-Cas9 STEER. Two-way ANOVA followed by multiple comparison was performed. **d,e,** HDR efficiencies mediated by HIVGag-Cas9 direct fusion STEER at *GAPDH* (**d**) and *EEF2* (**e**). Unpaired multiple *t*-tests were performed. n=3. *\*\*\*\*P* < 0.0001; *\*\*\*P* < 0.001; *\*\*P* < 0.01; *\*P* < 0.05; n.s., *P* ≥ 0.05. Data are shown as mean ± s.d. **f,g,** RT-qPCR quantification of HDR donor RNA and sgRNA levels in three STEER formulations, together with qPCR quantification of reverse-transcribed HDR donor cDNA in recipient Jurkat cells.

**Extended Data Fig. 7.**
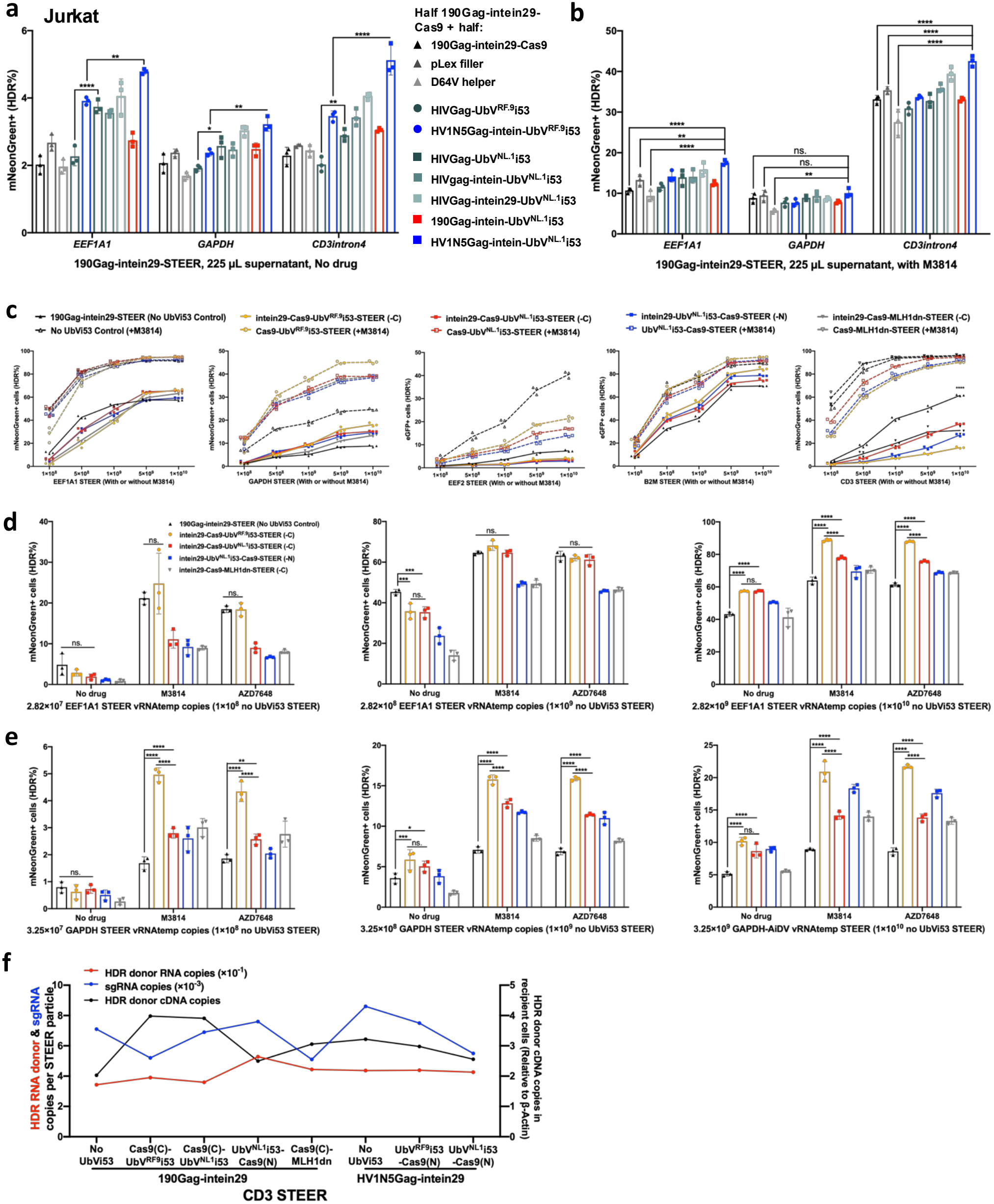
UbVIP-i53 enhances STEER-mediated HDR at selected loci. **a,b**, STEER-mediated HDR efficiencies with UbVi53 loaded via Gag separately from Cas9. **c,** STEER-mediated HDR efficiencies with Cas9-UbVi53 fusion across a range of doses (1×10^8^, 5×10^8^, 1×10^9^, 5×10^9^, and 1×10^10^ particles) across five endogenous loci in Jurkat cells. n=3. **d,e**, HDR efficiencies normalized by matched HDR donor RNA copy numbers comparing UbVi53-STEER and control STEER. UbVi53 enhances HDR efficiencies at higher STEER doses. n=3. Two-way ANOVA followed by multiple comparison was conducted, *\*\*\*\*P* < 0.0001; *\*\*\*P* < 0.001; *\*\*P* < 0.01; *\*P* < 0.05; n.s., *P* ≥ 0.05. Data are shown as mean ± s.d. **f**, RT-qPCR quantification of HDR donor RNA and sgRNA levels in different UbVi53-STEER formulations, together with qPCR quantification of reverse-transcribed HDR donor cDNA in recipient Jurkat cells.

**Extended Data Fig. 8.**
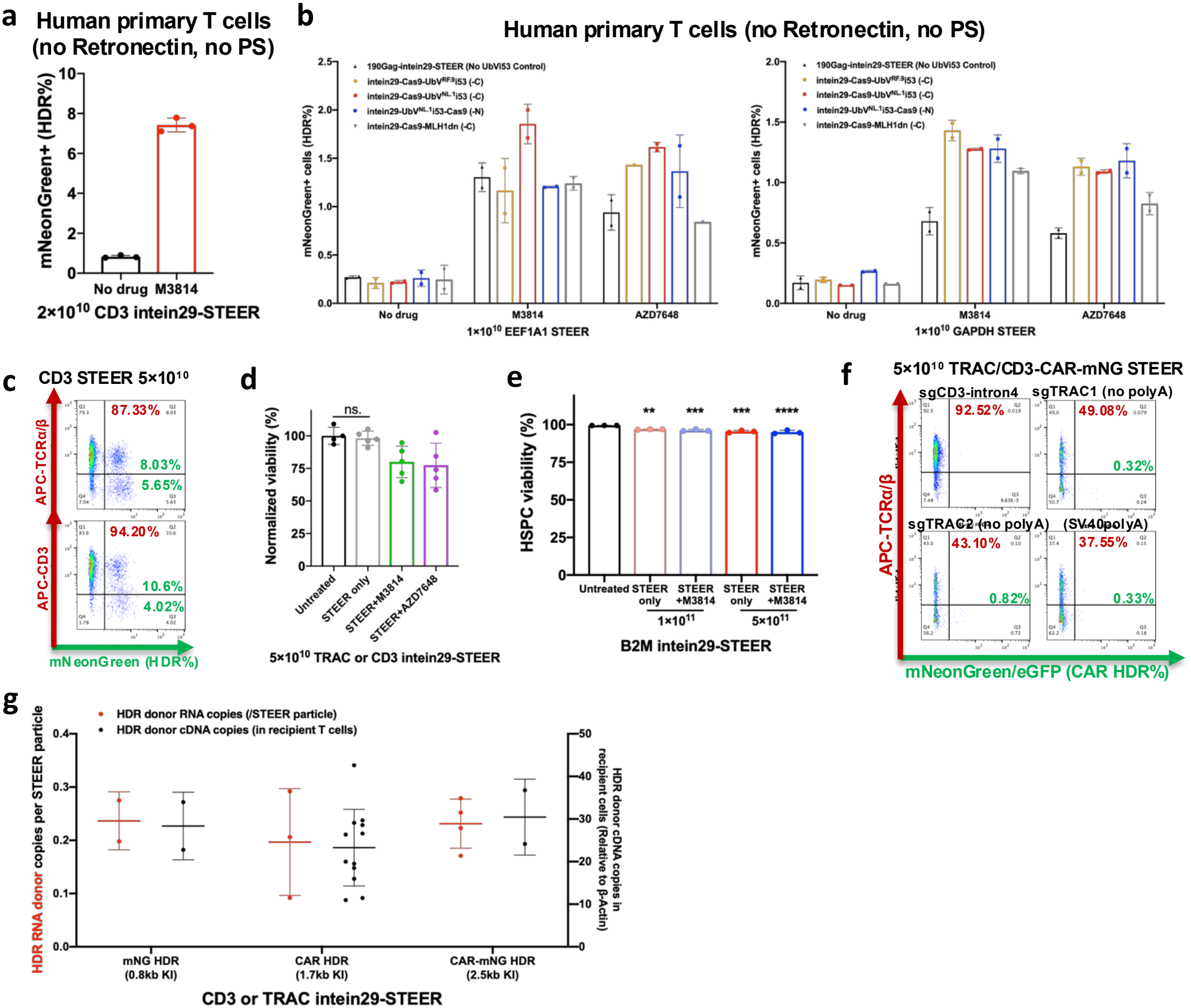
STEER-mediated HDR in human primary cells. **a,b**, STEER enables HDR at three endogenous loci in primary T cells without transduction enhancers. UbVi53-STEER further increases HDR in the presence of NHEJ inhibitors (**b**). **c**, STEER mediated HDR in T cells at *CD3*, approximately 30–40% cells were CD3^−^/TCR^−^, potentially reflecting biallelic knock-in. **d,** T cell viability 24 hours after STEER transduction. No significant cytotoxicity was observed; one-way ANOVA followed by multiple comparison was conducted, n=4–5. n.s., *P* ≥ 0.05. **e**, Viability of CD34⁺ HSPCs 2 days after STEER transduction, measured by flow cytometer. One-way ANOVA with multiple comparisons against untreated cells. n=3. *\*\*\*\*P* < 0.0001; *\*\*\*P* < 0.001; *\*\*P* < 0.01. **f**, Multicistronic donor designs reduce STEER-mediated HDR in primary T cells. **g**, RT-qPCR quantification of HDR donor RNA in STEER particles carrying different length donor templates, together with qPCR quantification of reverse-transcribed HDR donor cDNA in recipient T cells. STEER carrying multicistronic donor template contains comparable RNA donor copies and result in similar cDNA donor levels in recipient cells after transduction.

**Extended Data Fig. 9.**
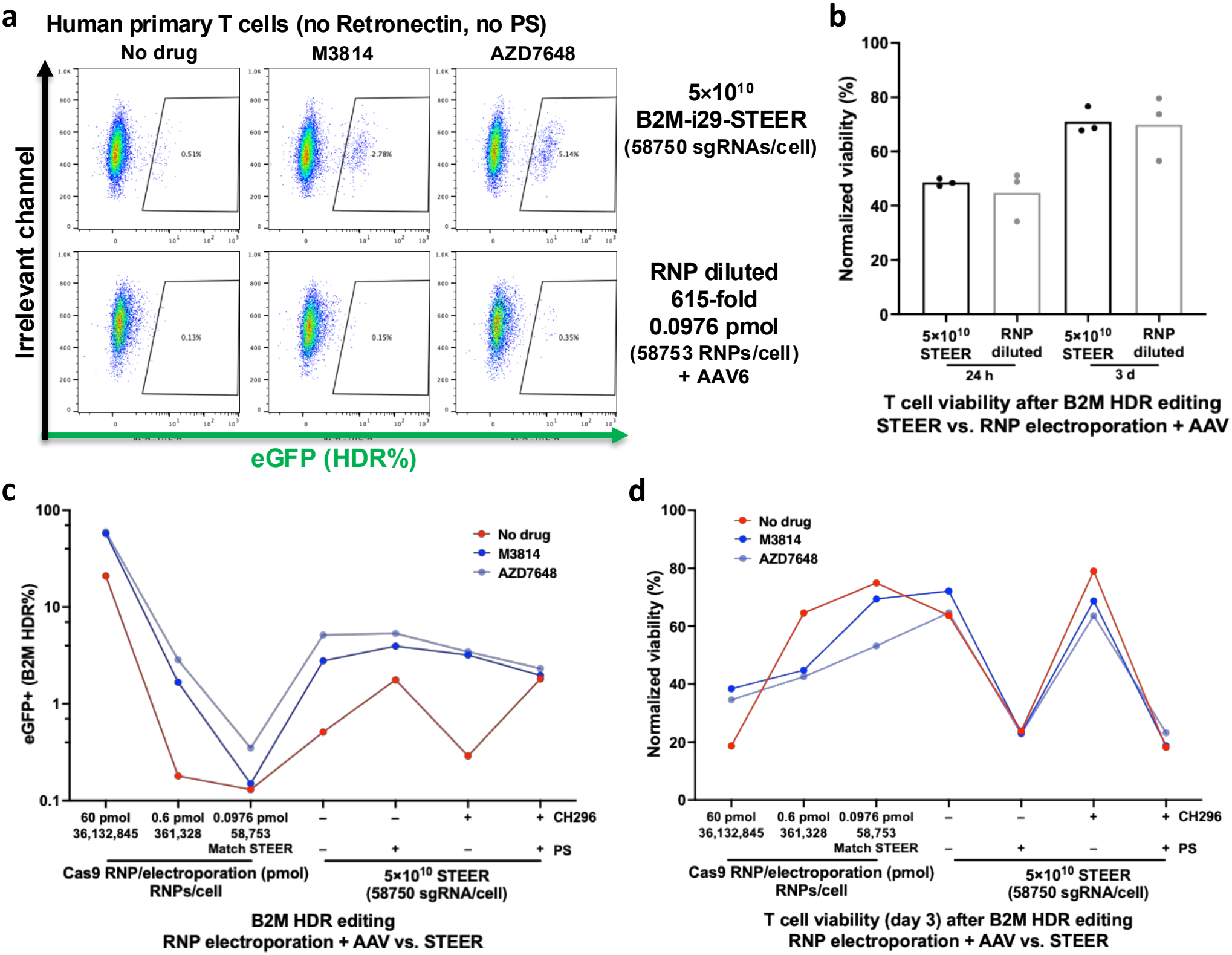
HDR mediated by STEER versus RNP electroporation with AAV6 in activated human primary T cells. **a,b**, HDR efficiency (**a**) and viability (**b**) in primary human T cells treated with STEER or with dose-matched RNP electroporation followed by AAV6 transduction. 5×10^10^ STEER particles (∼40 μL) were added to 1×10^4^ T cells (10 μL) per well of a 96-well plate. Because of the STEER particle concentration of the preparation, the total volume was 50 μL/well, of which the 40 μL particle suspension was IL-2 free medium; the electroporation group received medium containing the full IL-2 concentration. Note that STEER-treated cells received a lower effective IL-2 concentration than electroporated cells, which if anything biases the comparison against STEER. RT-qPCR of STEER particles gave ∼58,750 sgRNA molecules per cell under these conditions, and assembled RNPs were diluted 615-fold to match (58,753 RNPs per cell). Electroporated cells were then transduced with AAV at 25000 vg/cell. HDR at *B2M* was determined by flow cytometry on day 3 after STEER transduction or RNP electroporation. T cell viability was determined by cell counting at 24 h and by flow cytometry on day 3, and normalized to unedited activated T cells. Data are from one donor with one well per condition (no inhibitor, M3814, AZD7648); bars show the mean. **c,d**, HDR efficiencies (**c**) and relative T cell viabilities (**d**) day 3, comparing a range of RNP electroporation doses with STEER transductions. Protamine sulfate (PS) reduced viability.

**Extended Data Fig. 10.**
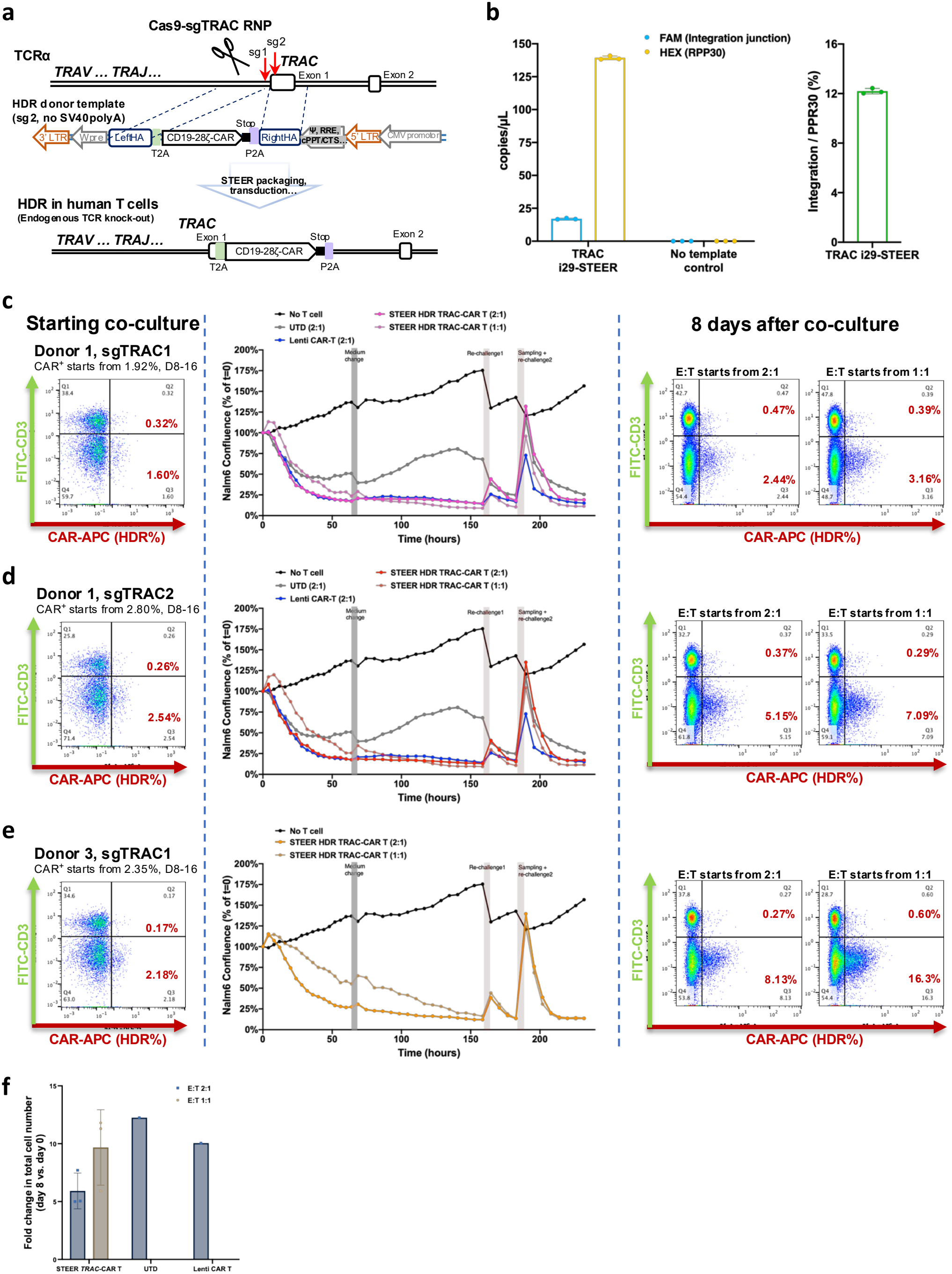
Function validation of STEER-generated *TRAC*-CAR T cells. **a,** Schematics of STEER-mediated CD19-28ζ-CAR HDR knock-in at *TRAC*. **b**, Digital PCR quantification of genomic integration for Fig. 6a (top left) donor 1 sgTRAC2 mNeonGreen knock-in. Cells were collected day 4 after STEER transduction. Integration junction copies were normalized to the *RPP30* reference. n=3. Data are shown as mean ± s.d. **c–e**, Incucyte-based live-cell imaging of mNeonGreen^+^ Nalm6 confluence during co-culture with STEER *TRAC*-CAR T cells from Donor 1 (**c**, sgTRAC1; **d**, sgTRAC2) and donor 3 (**e**, sgTRAC1) over ∼232 h, beginning on day 8 after activation. For donor 3, UTD or lentiviral controls were not available from the same donor. The transient reduction in signal at ∼65 h resulted from medium exchange. Shaded bands mark re-challenge 1 (10,000 Nalm6 cells after supernatant removal, ∼160 h) and the day-8 sampling plus re-challenge 2 (50,000 Nalm6 cells after 80% cell mixture removal, ∼190 h). Flow cytometry shows the CAR^+^ population before and after ∼8 days of co-culture. **f**, Fold change in net number of total cells per well after 8 days of co-culture. Cells were sampled after a single re-challenge with Nalm6 cells at ∼160 h. Numbers at 0 h were calculated from the input T cell number before co-culture. At day 8, technical triplicate wells were pooled before counting. STEER CAR T group shows three editing conditions: donor 1 (sgTRAC1), donor 1 (sgTRAC2) and donor 3 (sgTRAC1). Bars are shown as mean ± s.d. For lentiviral CAR T cells, the CAR+ population was not detectable at this time point, and the corresponding fold change could not be determined. Cells removed at medium exchange and before re-challenge were not quantified, so values are net rather than cumulative.

