## Supplementary for "Programmable STEER particles co-deliver Cas9 RNP and HDR template for targeted gene knock-in in primary human cells"

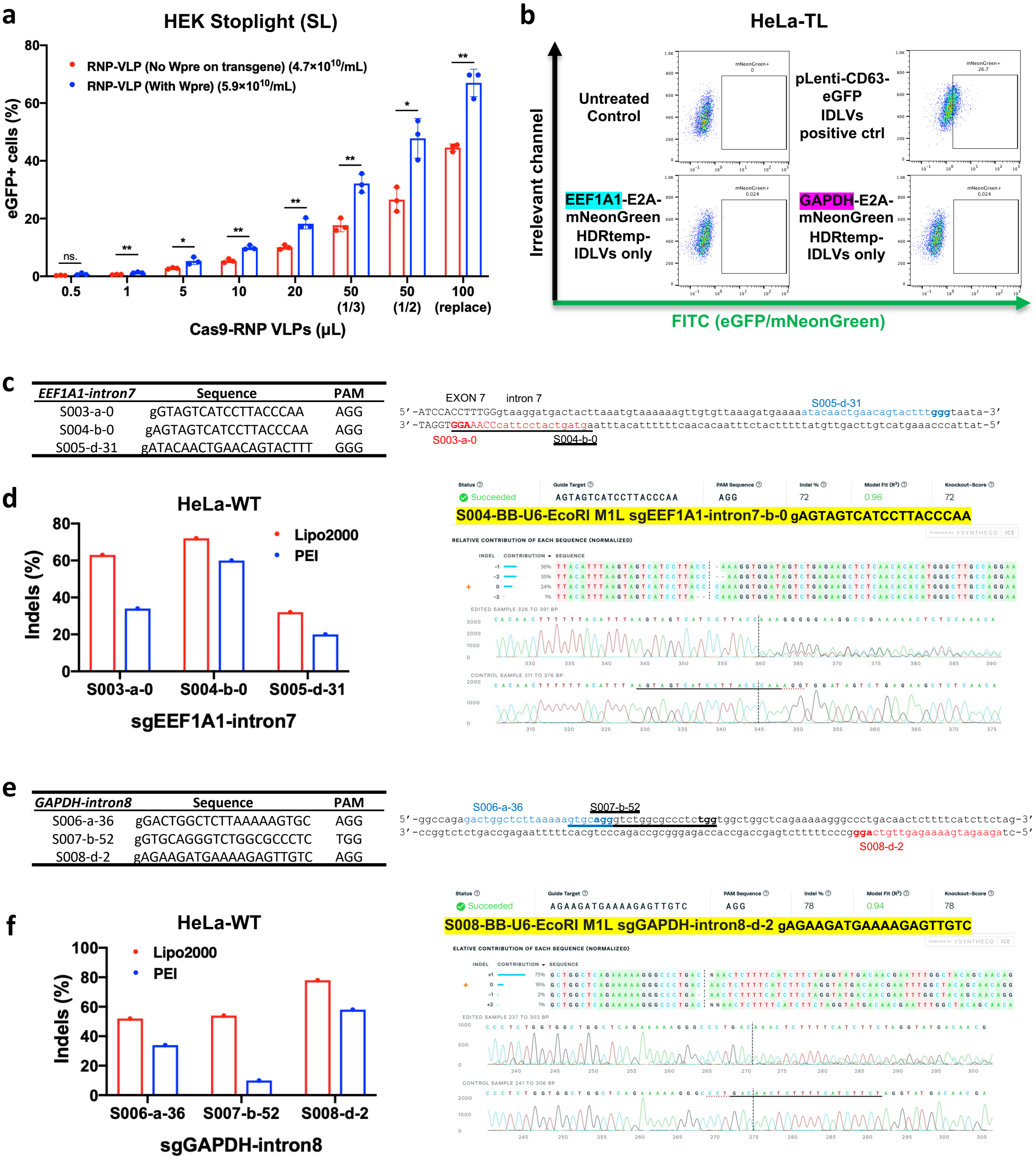



**c**

| ***EEF1A1-intron7*** | **Sequence** | **PAM** |
| --- | --- | --- |
| S003-a-0 | gGTAGTCATCCTTACCCAA | AGG |
| S004-b-0 | gAGTAGTCATCCTTACCCAA | AGG |
| S005-d-31 | gATACAACTGAACAGTACTTT | GGG |



**e**

| ***GAPDH-intron8*** | **Sequence** | **PAM** |
| --- | --- | --- |
| S006-a-36 | gGACTGGCTCTTAAAAAGTGC | AGG |
| S007-b-52 | gGTGCAGGGTCTGGCGCCCTC | TGG |
| S008-d-2 | gAGAAGATGAAAAGAGTTGTC | AGG |



**Supplementary Fig. 1| RNP-VLP-mediated indels in reporter cell lines and endogenous loci.** **a**, Dose-dependent editing by Cas9 RNP-VLPs in the HEK293T Stoplight (HEK-SL) reporter cells. VLPs were added under gradient volumes. Data are presented as mean ± s.d. Unpaired multiple *t*-tests were performed. **$P < 0.01$; *$P < 0.05$; n.s., $P \geq 0.05$. **b**, Reverse-orientation mNeonGreen HDR donor cassettes do not produce non-HDR background fluorescence in HeLa-TL cells. **c–f**, Screening of sgRNAs targeting *EEF1A1* (**c,d**) and *GAPDH* (**d,e**) by co-transfection of U6-sgRNA and Cas9 plasmids. Genomic target sites for each sgRNA are indicated. Indel frequencies were determined by ICE analysis of Sanger sequencing data.

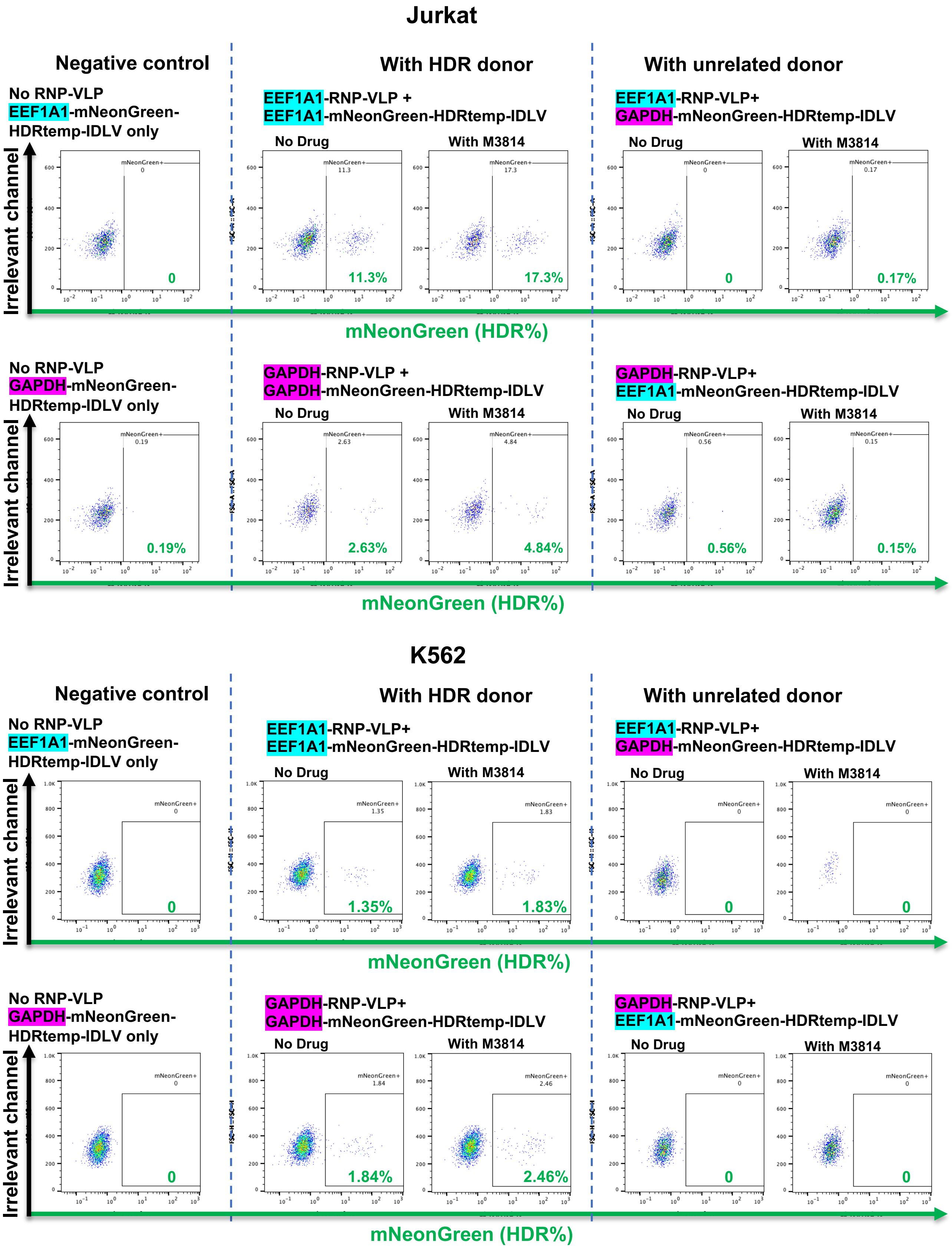



**Supplementary Fig. 2| Specificity of HDR in the dual-particle delivery system.** Flow cytometry analysis of HDR specificity in Jurkat (top) and K562 (bottom). Left, HDRtemp-IDLVs alone produce no or minimal background fluorescence, consistent with the reverse-orientation donor design. Middle, co-delivery of matched RNP-VLPs and HDRtemp-IDLVs results in $mNeonGreen^+$ populations at *EEF1A1* and *GAPDH*, further increased upon treatment with the NHEJ inhibitor M3814 (5 μM, 24 h). Right, Mismatched combinations of RNP-VLPs and HDRtemp-IDLVs targeting different loci produce no detectable HDR signals, confirming locus specificity. HDR efficiencies were determined by FACS 3 days after transduction.

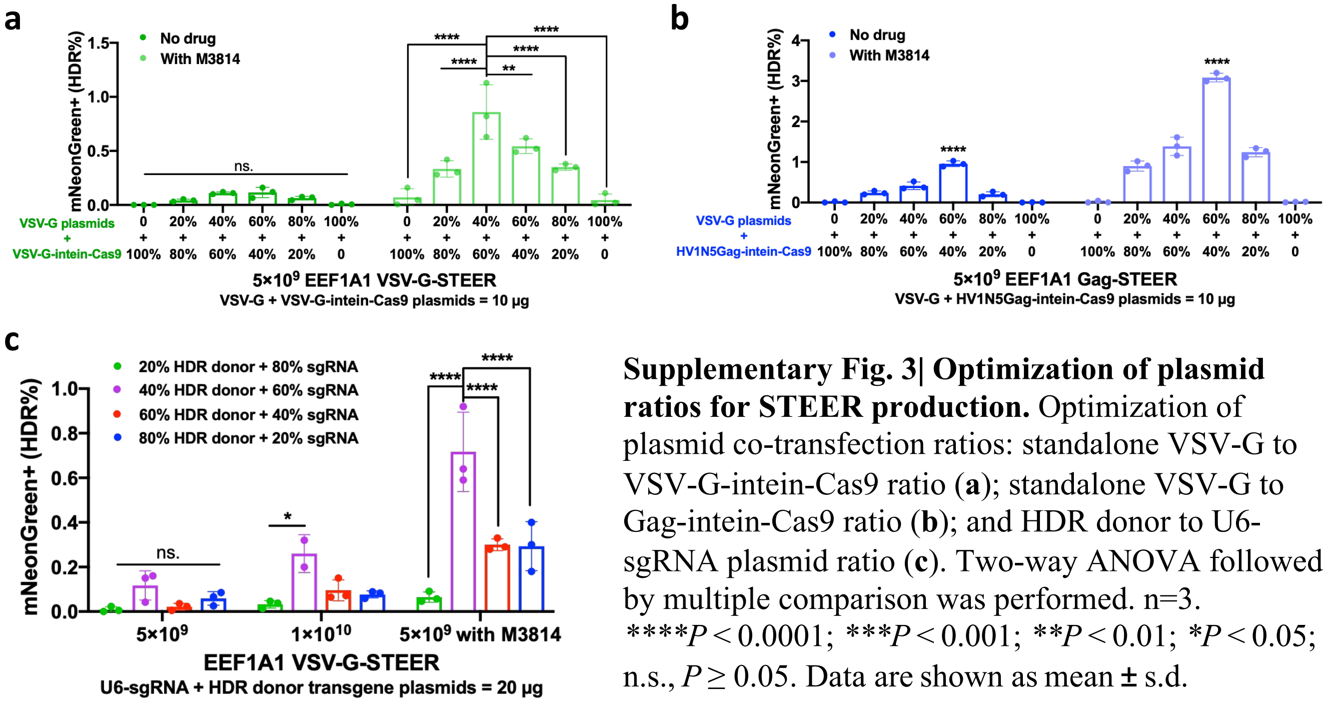



**Supplementary Fig. 3| Optimization of plasmid ratios for STEER production.** Optimization of plasmid co-transfection ratios: standalone VSV-G to VSV-G-intein-Cas9 ratio (**a**); standalone VSV-G to Gag-intein-Cas9 ratio (**b**); and HDR donor to U6-sgRNA plasmid ratio (**c**). Two-way ANOVA followed by multiple comparison was performed. n=3. ****$P < 0.0001$; ***$P < 0.001$; **$P < 0.01$; *$P < 0.05$; n.s., $P \geq 0.05$. Data are shown as mean ± s.d.

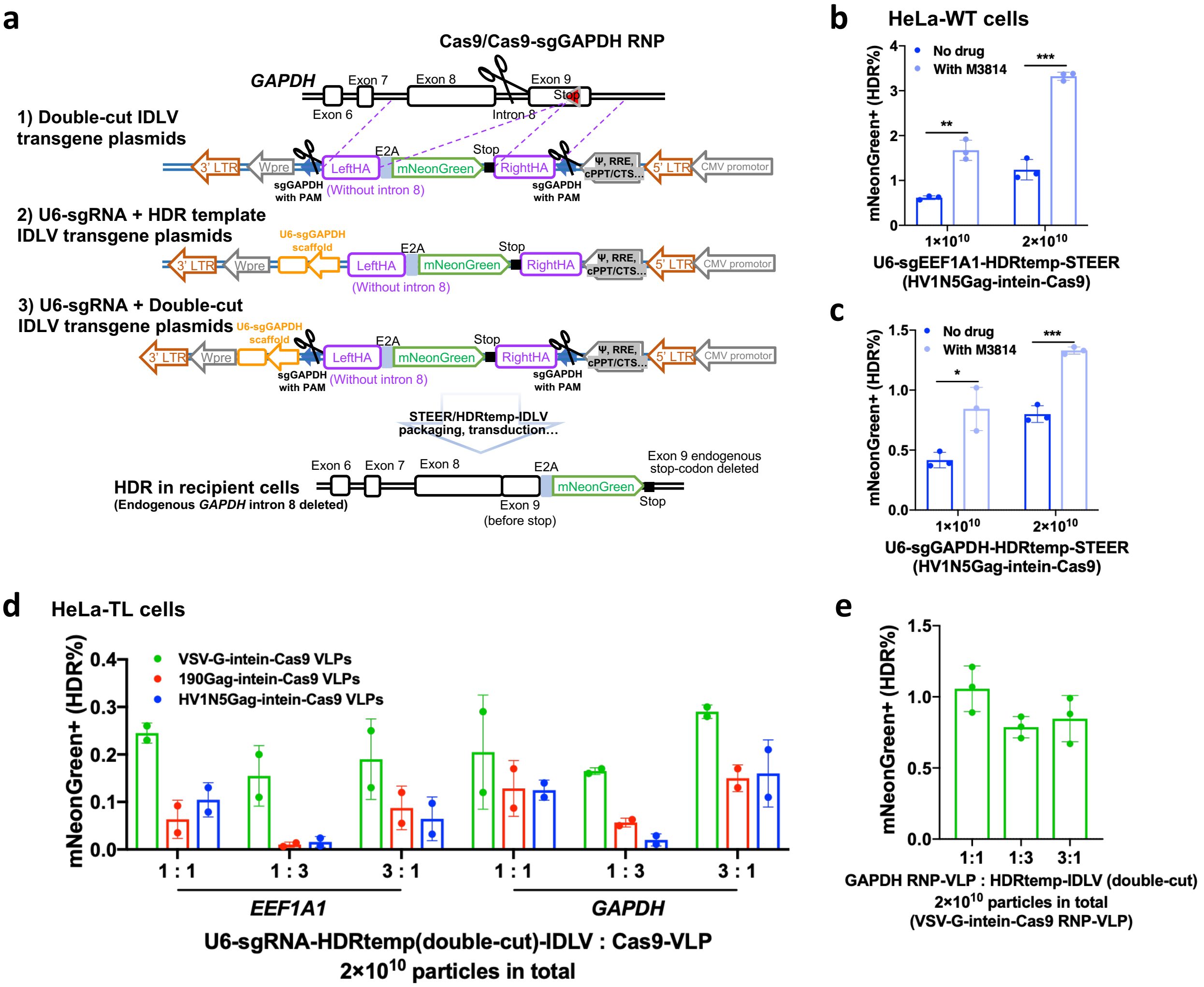


**Supplementary Fig. 4| Co-expression of sgRNA within HDR donor templates is insufficient to support efficient STEER-mediated HDR. a**, Schematics of three HDR donor designs: double-cut donors (1), HDR donors with U6-driven sgRNA co-expression (2), and combined designs incorporating both features (3). **b,c**, STEER carrying U6-sgRNA-co-expressing HDR donors mediates HDR at *EEF1A1* (**b**) and *GAPDH* (**c**) in HeLa-WT cells. Unpaired multiple *t*-tests were performed. n=3. $***P < 0.001$; $**P < 0.01$; $*P < 0.05$; n.s., $P \geq 0.05$. **d,e**, Combined HDR donor and U6-sgRNA designs with double-cut configuration show insufficient sgRNA loading for efficient HDR. Co-transduction with Cas9-VLPs results in minimal detectable HDR signals (**d**), whereas co-transduction with RNP-VLPs restores HDR editing (**e**).

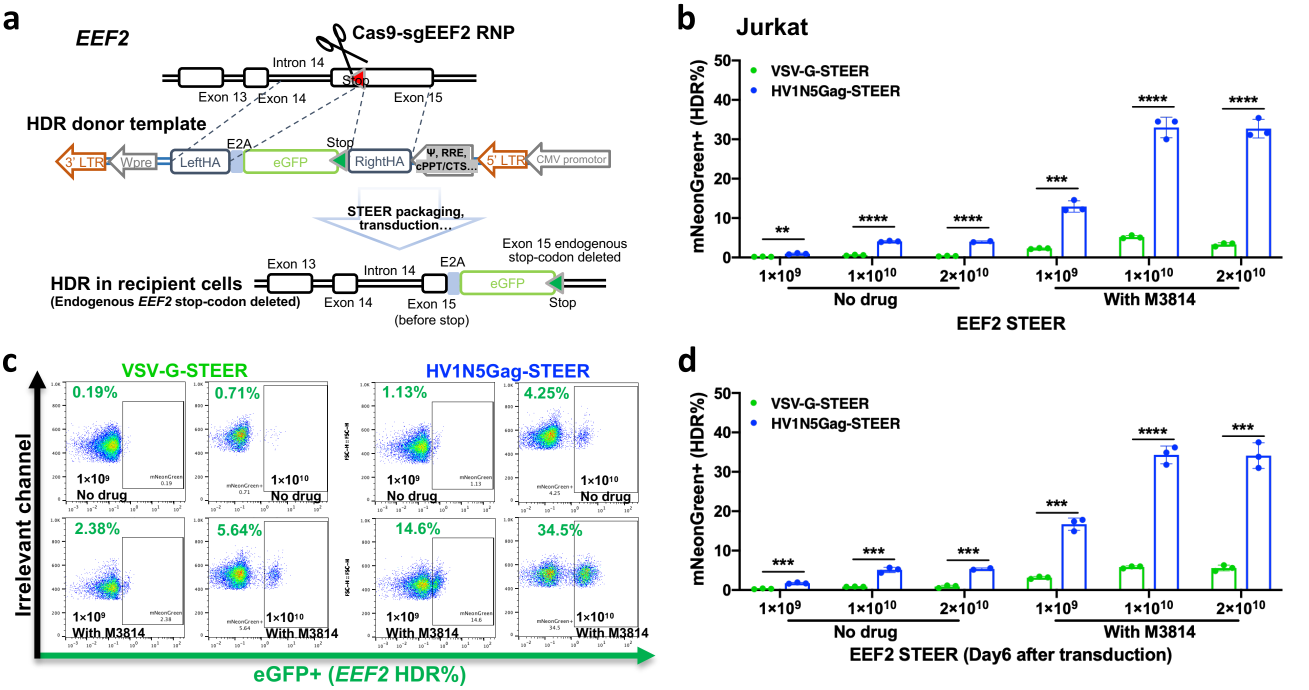



**Supplementary Fig. 5| STEER-mediated HDR at *EEF2*. a**, Schematic of HDR knock-in at *EEF2* stop codon. **b–d**, Gag-STEER mediates higher HDR than VSV-G-STEER at *EEF2* in Jurkat cells. HDR efficiencies were determined by FACS 3 and 6 days after transduction. Unpaired multiple *t*-tests were performed. n=3. $****P < 0.0001$; $***P < 0.001$; $**P < 0.01$. Data are shown as mean ± s.d.

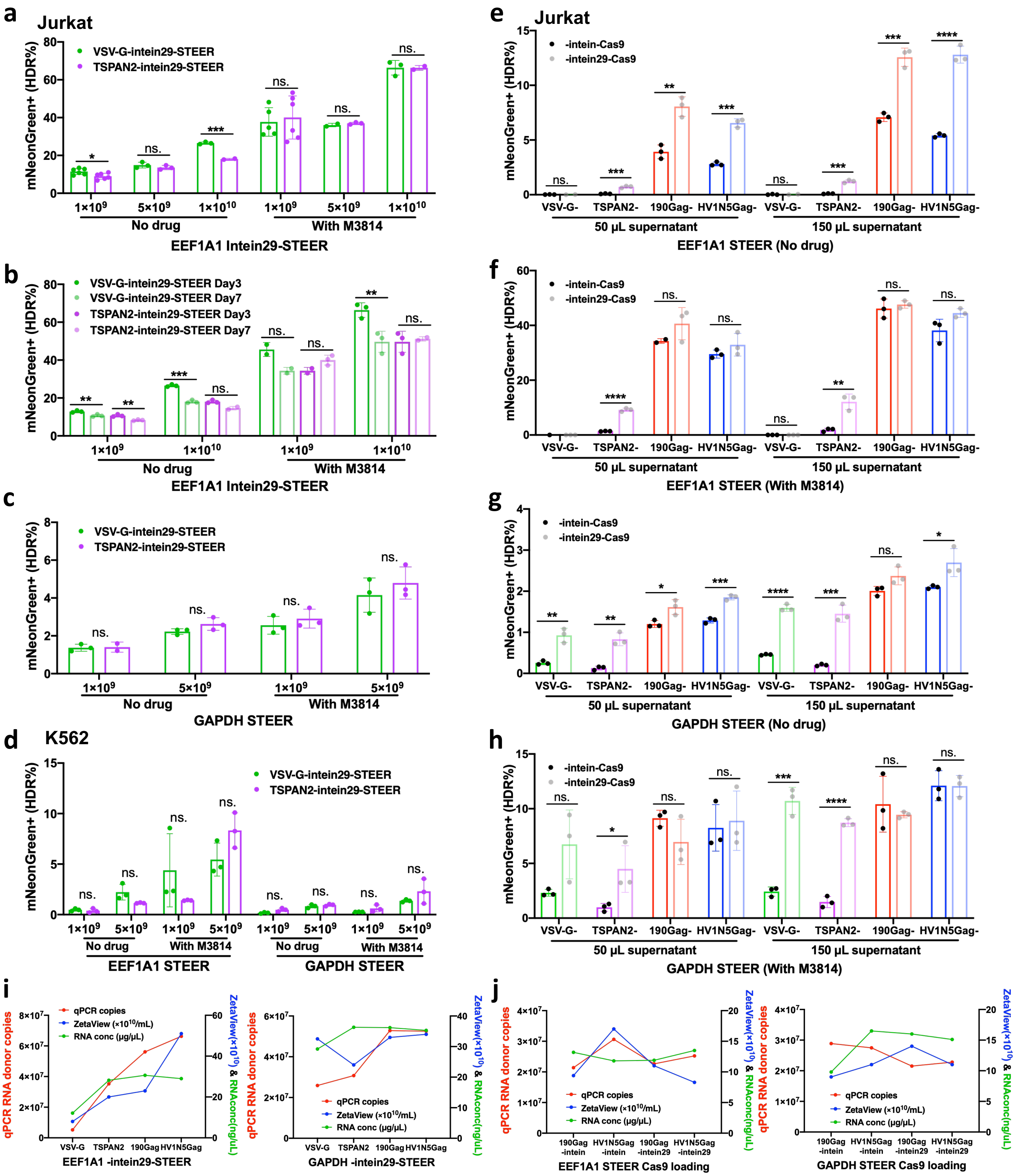



**Supplementary Fig. 6| Intein29-mediated Cas9 loading increases STEER-mediated HDR across loading scaffolds.** **a–d**, Comparable HDR efficiencies mediated by VSV-G-intein29-Cas9 and TSPAN2-intein29-Cas9 STEER. Intein29 supports efficient HDR with both VSV-G- and TSPAN2-based Cas9 loading in Jurkat (**a–c**) and K562 (**d**) cells at *EEF1A1* (**a,b**, and **d**) and *GAPDH* (**c, d**). **e–h**, Intein29 increases HDR efficiencies across all tested Cas9-loading scaffolds compared with original intein. Unpaired multiple *t*-tests were performed. n=3. $****P < 0.0001$; $***P < 0.001$; $**P < 0.01$; $*P < 0.05$; n.s., $P \geq 0.05$. Data are shown as mean $\pm$ s.d. **i,j,** RT-qPCR quantification of HDR donor RNA copy numbers in STEER formulations with different Cas9-loading scaffolds. Three technical replicates were performed in RT-qPCR.

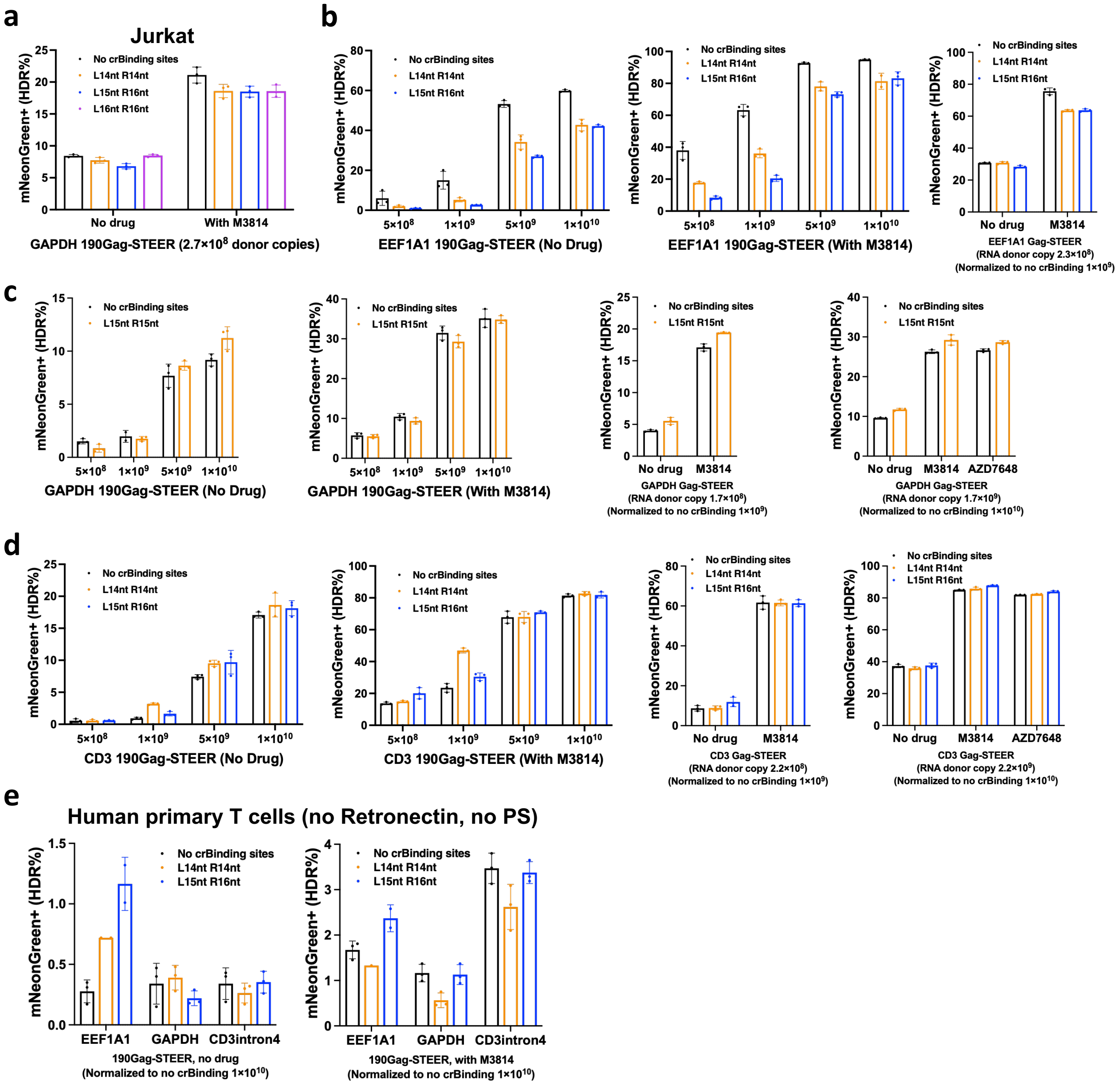


**Supplementary Fig. 7| Truncated crRNA–PAM designs do not enhance STEER-mediated HDR. a,** HDR donor design incorporating truncated crRNA–PAM sequences flanking the HAs does not improve HDR efficiency. **b–e**, Truncated crRNA-PAM sequences were further positioned outside the HAs but within LTR regions. This design also fail to increase HDR efficiency in Jurkat cells (**b–d**) or primary T cells (**e**). L/R-14/15/16 indicate truncated crRNA-PAM lengths (14, 15, or 16 nt) flanking the left (L) or right (R) HAs; n=2–3. Data are shown as mean ± s.d.

sgEEF1A1-PAM: gAGTAGTCATCCTTACCCAAAGG

**Summary of predictions at target site with gRNA: aagtagtcatccttacCCAA**

| Alignment | Category | % |
| --- | --- | --- |
| [illegible]TTTAACACAACTTTTTTACATTTAAGTAGTCATCCTTACC\|CAAAGGTGGATAGT[illegible] | Reference | - |
| [illegible]TTTAACACAACTTTTTTACATTTAAGTAGTCATCCTTACC\|-AAAGGTGGATAGT[illegible] | 1-bp deletion | 20.6 |
| [illegible]TTTAACACAACTTTTTTACATTTAAGTAGTCATCCTTAC-\|-AAAGGTGGATAGT[illegible] | 2-bp deletion | 8.1 |
| [illegible]TTTAACACAACTTTTTTACATTTAAGTAGTCATCCTTACC\|--AAGGTGGATAGT[illegible] | 2-bp deletion | 7.9 |
| [illegible]TTTAACACAACTTTTTTACATTTAAGTAGTCA--------\|--AAGGTGGATAGT[illegible] | 10-bp deletion | 6.0 |
| [illegible]TTTAACACAACTTTTTTACATTTAAGTAGTCATCCTTACCCCAAAGGTGGATAGT[illegible] | 1-bp insertion | 5.4 |
| [illegible]TTTAACACAACTTTTTTACATTTAAGTAGTCATCCTTA--\|--AAGGTGGATAGT[illegible] | 4-bp deletion | 4.6 |
| [illegible]TTTAACACAACTTTTTTACATTTAAGTAGTCATCCTTA--\|---AGGTGGATAGT[illegible] | 5-bp deletion | 3.6 |
| [illegible]TTTAACACAACTTTTTTACATTTAAGTAGTCATCC-----\|-AAAGGTGGATAGT[illegible] | 6-bp deletion | 3.0 |
| [illegible]TTTAACACAACTTTTTTACATTTAAGTAGTCATCCTTA--\|----GGTGGATAGT[illegible] | 6-bp deletion | 2.8 |
| [illegible]TTTAACACAACTTTTTTACATTTAAGTAGTCATC------\|-AAAGGTGGATAGT[illegible] | 7-bp deletion | 2.3 |

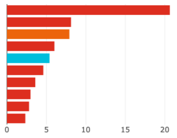


sgGAPDH-PAM: gAGAAGATGAAAAGAGTTGTCAGG

**Summary of predictions at target site with gRNA: agaagatgaaaagagttgtc**

| Alignment | Category | % |
| --- | --- | --- |
| GTCATACCTAGAAGATGAAAAGAGTT\|GTCAGGGCCCTTTTTCTGAGCCAGCC | Reference | - |
| GTCATACCTAGAAGATGAAAAGAGTTTGTCAGGGCCCTTTTTCTGAGCCAGCC | 1-bp insertion | 36.1 |
| GTCATACCTAGAAGATGAAAAGAGT-\|--CAGGGCCCTTTTTCTGAGCCAGCC | 3-bp deletion | 17.0 |
| GTCATACCTAGAAGATGAAAAGAG--\|-----GGCCCTTTTTCTGAGCCAGCC | 7-bp deletion | 6.3 |
| GTCATACCTAGAAGATGAAAAGAG--\|GTCAGGGCCCTTTTTCTGAGCCAGCC | 2-bp deletion | 3.9 |
| GTCATACCTAGAAGATGAAAAG----\|-----GGCCCTTTTTCTGAGCCAGCC | 9-bp deletion | 3.8 |
| GTCATACCTAGAAGATGAAAAGAGTT\|--CAGGGCCCTTTTTCTGAGCCAGCC | 2-bp deletion | 3.7 |
| GTCATACCTAGAAGATGAAAAGAGTT\|---AGGGCCCTTTTTCTGAGCCAGCC | 3-bp deletion | 2.9 |
| GTCATACCTAGAAGATGAAAAGAGT-\|GTCAGGGCCCTTTTTCTGAGCCAGCC | 1-bp deletion | 2.5 |
| GTCATACCTAGAAGATGAAAAGAGTT\|-TCAGGGCCCTTTTTCTGAGCCAGCC | 1-bp deletion | 2.5 |
| GTCATACCTAGAAGATGAAAAG----\|-TCAGGGCCCTTTTTCTGAGCCAGCC | 5-bp deletion | 1.9 |

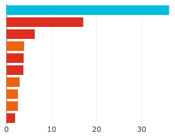


sgEEF2-PAM: gCTTCCTGGACAAATTGTAGGCGG

**Summary of predictions at target site with gRNA: CTTCCTGGACAAATTGTAGG**

| Alignment | Category | % |
| --- | --- | --- |
| CCTGGACAACTTCCTGGACAAATTGT\|AGGCGGCCCTTCCTGCAGCGCCTGCC | Reference | - |
| CCTGGACAACTTCCTGGACAAATTGTTAGGCGGCCCTTCCTGCAGCGCCTGCC | 1-bp insertion | 23.2 |
| CCTGGACAACTTCCTG----------\|---------------CAGCGCCTGCC | 25-bp deletion | 7.1 |
| CCTGGACAACTTCCTGGACAAATTG-\|--GCGGCCCTTCCTGCAGCGCCTGCC | 3-bp deletion | 5.1 |
| CCTGGACAACTTCCTGGACAAATTG-\|AGGCGGCCCTTCCTGCAGCGCCTGCC | 1-bp deletion | 4.1 |
| CCTGGACAACTTCCTGGACAAATTGT\|-GGCGGCCCTTCCTGCAGCGCCTGCC | 1-bp deletion | 4.1 |
| CCTGGACAACTTCCTGG---------\|---CGGCCCTTCCTGCAGCGCCTGCC | 12-bp deletion | 4.0 |
| CCTGGACAACTTCCTGGACAAATTG-\|---CGGCCCTTCCTGCAGCGCCTGCC | 4-bp deletion | 4.0 |
| CCTGGACAACTTCCTGGACAAA----\|-GGCGGCCCTTCCTGCAGCGCCTGCC | 5-bp deletion | 2.9 |
| CCTGGACAACTTCCTGGACAAATTG-\|-----GCCCTTCCTGCAGCGCCTGCC | 6-bp deletion | 2.4 |
| CCTGGACAACTTCCTGGACAAATTGT\|---CGGCCCTTCCTGCAGCGCCTGCC | 3-bp deletion | 2.4 |

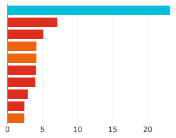


sgTRAC1-PAM: CAGGGTTCTGGATATCTGTGGG

**Summary of predictions at target site with gRNA: TCAGGGTTCTGGATATCTGT**

| Alignment | Category | % |
| --- | --- | --- |
| ACGGCAGGGTCAGGGTTCTGGATATC\|TGTGGGACAAGAGGATCAGGGTTAGG | Reference | - |
| ACGGCAGGGTCAGGGTTCTGG-----\|-----GACAAGAGGATCAGGGTTAGG | 10-bp deletion | 13.4 |
| ACGGCAGGGTCAGGGTTCTGGA----\|-------CAAGAGGATCAGGGTTAGG | 11-bp deletion | 10.4 |
| ACGGCAGGGTCAGGGTTCTGGATATCCTGTGGGACAAGAGGATCAGGGTTAGG | 1-bp insertion | 8.1 |
| ACGGCAGGGTCAGGGTTCTG------\|--TGGGACAAGAGGATCAGGGTTAGG | 8-bp deletion | 6.2 |
| ACGGCAGGGTCAGGGTTCTGGATATC\|--TGGGACAAGAGGATCAGGGTTAGG | 2-bp deletion | 4.9 |
| ACGGCAGGGTCAGGGTTCTGGATAT-\|-GTGGGACAAGAGGATCAGGGTTAGG | 2-bp deletion | 4.7 |
| ACGGCAGGGTCAGGG-----------\|------ACAAGAGGATCAGGGTTAGG | 17-bp deletion | 3.4 |
| ACGGCAGGGTCAGGGTTCTGGATATC\|-GTGGGACAAGAGGATCAGGGTTAGG | 1-bp deletion | 3.2 |
| ACGGCAGGGTCAGGGTTCTGGATAT-\|TGTGGGACAAGAGGATCAGGGTTAGG | 1-bp deletion | 3.2 |
| ACGGCAGGGTCAGGGTTCTGGAT---\|-GTGGGACAAGAGGATCAGGGTTAGG | 4-bp deletion | 2.9 |

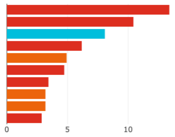


sgTRAC2-PAM: AGAGTCTCTCAGCTGGTACACGG

**Summary of predictions at target site with gRNA: AGAGTCTCTCAGCTGGTACA**

| Alignment | Category | % |
| --- | --- | --- |
| ACTGGATTTAGAGTCTCTCAGCTGGT\|ACACGGCAGGGTCAGGGTTCTGGATA | Reference | - |
| ACTGGATTTAGAGTCTCTCAGCTGGTTACACGGCAGGGTCAGGGTTCTGGATA | 1-bp insertion | 23.3 |
| ACTGGATTTAGAGTCTCTCAGCTGG-\|------CAGGGTCAGGGTTCTGGATA | 7-bp deletion | 10.5 |
| ACTGGATTTAGAGTCTCTCAGCTGGT\|------------CAGGGTTCTGGATA | 12-bp deletion | 7.8 |
| ACTGGATTTAGAGTCTCTCAG-----\|---------GGTCAGGGTTCTGGATA | 14-bp deletion | 4.8 |
| ACTGGATTTAGAGTCTCTCA------\|---CGGCAGGGTCAGGGTTCTGGATA | 9-bp deletion | 4.6 |
| ACTGGATTTAGAGTCTCTCAGC----\|-------AGGGTCAGGGTTCTGGATA | 11-bp deletion | 3.9 |
| ACTGGATTTAGAGTCTCTCAGCTGG-\|----------GTCAGGGTTCTGGATA | 11-bp deletion | 3.9 |
| ACTGGATTTAGAGTCTCTCAGCTGG-\|ACACGGCAGGGTCAGGGTTCTGGATA | 1-bp deletion | 3.1 |
| ACTGGATTTAGAGTCTCTCAGCTGGT\|-CACGGCAGGGTCAGGGTTCTGGATA | 1-bp deletion | 3.1 |
| ACTGGATTTAGAGTCTCTCAG-----\|---------------GGTTCTGGATA | 20-bp deletion | 2.0 |

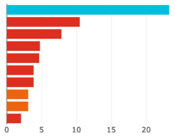


sgCD3-PAM: GGACATAACAGCTGGAAGAGAGG

**Summary of predictions at target site with gRNA: cctagctccacctcccagag**

| Alignment | Category | % |
| --- | --- | --- |
| TAAAGGACTCCTAGCTCCACCTCCCA\|GAGAGGAGAGGCAGTGCTGCTGCTGT | Reference | - |
| TAAAGGACTCCTAGCTCCACCTCCCAAGAGAGGAGAGGCAGTGCTGCTGCTGT | 1-bp insertion | 31.2 |
| TAAAGGACTCCTAGCTCCACCTCC--\|GAGAGGAGAGGCAGTGCTGCTGCTGT | 2-bp deletion | 7.8 |
| TAAAGGACTCCTAGCTCCACCTCCCA\|--GAGGAGAGGCAGTGCTGCTGCTGT | 2-bp deletion | 7.5 |
| TAAAGGACTCCTAGCTCCACCTCCCA\|-AGAGGAGAGGCAGTGCTGCTGCTGT | 1-bp deletion | 5.0 |
| TAAAGGACTCCTAGCTCCACCTCCC-\|GAGAGGAGAGGCAGTGCTGCTGCTGT | 1-bp deletion | 5.0 |
| TAAAGGACTCCTAGCTCCACCTCCCA\|----GGAGAGGCAGTGCTGCTGCTGT | 4-bp deletion | 4.5 |
| TAAAGGACTCCTAGCTCCACCTCCCA\|-------------GTGCTGCTGCTGT | 13-bp deletion | 2.8 |
| TAAAGGACTCCTAGCTCCACCTCCCATGAGAGGAGAGGCAGTGCTGCTGCTGT | 1-bp insertion | 2.3 |
| TAAAGGACTCCTAGCTCCACCTCCCA\|-------GAGGCAGTGCTGCTGCTGT | 7-bp deletion | 2.1 |
| TAAAGGACTCCTAGCTCCACCT----\|GAGAGGAGAGGCAGTGCTGCTGCTGT | 4-bp deletion | 2.0 |

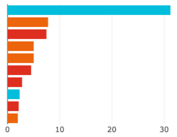


sgB2M-PAM: ATTGAAGTCAAGCCTAACCAGGG

**Summary of predictions at target site with gRNA: attgaagtcaagcctaacca**

| Alignment | Category | % |
| --- | --- | --- |
| GCAATCGAGATTGAAGTCAAGCCTAA\|CCAGGGCTTTTGCGGGAGCGCATGCC | Reference | - |
| GCAATCGAGATTGAAGTCAAGCC---\|--AGGGCTTTTGCGGGAGCGCATGCC | 5-bp deletion | 21.4 |
| GCAATCGAGATTGAAGTCAAGCCTAAACCAGGGCTTTTGCGGGAGCGCATGCC | 1-bp insertion | 7.2 |
| GCAATCGAGATTGAAGTCAAG-----\|----GGCTTTTGCGGGAGCGCATGCC | 9-bp deletion | 5.7 |
| GCAATCGAGATTGAAGTCAAGC----\|-------TTTTGCGGGAGCGCATGCC | 11-bp deletion | 4.8 |
| GCAATCGAGATTGAAGTCA-------\|---GGGCTTTTGCGGGAGCGCATGCC | 10-bp deletion | 4.5 |
| GCAATCGAGATTGAAGTCAAGCCT--\|--------TTTGCGGGAGCGCATGCC | 10-bp deletion | 4.5 |
| GCAATCGAGATTGAAGTCAAGCCTAA\|---GGGCTTTTGCGGGAGCGCATGCC | 3-bp deletion | 4.4 |
| GCAATCGAGATTGAAGTCAAGCCTAA\|-CAGGGCTTTTGCGGGAGCGCATGCC | 1-bp deletion | 3.8 |
| GCAATCGAGATTGAAGTCAAGCCTA-\|CCAGGGCTTTTGCGGGAGCGCATGCC | 1-bp deletion | 3.8 |
| GCAATCGAGATTGAAGTCAAGCC---\|-CAGGGCTTTTGCGGGAGCGCATGCC | 4-bp deletion | 3.7 |

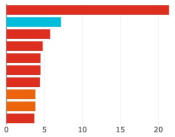


**Supplementary Fig. 8| Predicted NHEJ repair outcomes correlate with locus-dependent STEER-mediated HDR efficiencies.** Predicted repair outcome profiles for sgRNAs targeting *EEF1A1*, *GAPDH*, *EEF2*, *TRAC* (sgTRAC1 and 2), *CD3*, and *B2M*, generated using inDelphi with the K562 cell type model. sgRNAs for house-keeping loci that associated with predominant +1 bp NHEJ insertion outcomes (sg*GAPDH*, sg*EEF2*) are associated with lower STEER-mediated HDR efficiencies, might caused by rapid NHEJ end-joining limiting the temporal window available for HDR.

### Supplementary File 1 Donor Sequences

#### EEF1A1-E2A-mNeonGreen (Left HA-E2A-mNeonGreen-Right HA)

GGCTGTAAACAAAGTTGAATTTGAGTTGATAGAGTACTGTCTGCCTTCATAGGTATTTAGTATGCTGTAAATATTTT
TAGGTATTGGTACTGTTCCTGTTGGCCGAGTGGAGACTGGTGTTCTCAAACCCGGTATGGTGGTCACCTTTGCTCCA
GTCAACGTTACAACGGAAGTAAAATCTGTCGAAATGCACCATGAAGCTTTGAGTGAAGCTCTTCCTGGGGACAATGT
GGGCTTCAATGTCAAGAATGTGTCTGTCAAGGATGTTCGTCGTGGCAACGTTGCTGGTGACAGCAAAAATGACCCAC
CAATGGAAGCAGCTGGCTTCACTGCTCAGGTAACAATTTAAAGTAACATTAACTTATTGCAGAGGCTAAAGTCATTT
GAGACTTTGGATTTGCACTGAATGCAAATCTTTTTTCCAAGGTGATTATCCTGAACCATCCAGGCCAAATAAGCGCC
GGCTATGCCCCTGTATTGGATTGCCACACGGCTCACATTGCATGCAAGTTTGCTGAGCTGAAGGAAAAGATTGATCG
CCGTTCTGGTAAAAAGCTGGAAGATGGCCCTAAATTCTTGAAGTCTGGTGATGCTGCCATTGTTGATATGGTTCCTG
GCAAGCCCATGTGTGTTGAGAGCTTCTCAGACTATCCACCTTTGGGTCGCTTTGCTGTTCGTGATATGAGACAGACA
GTTGCGGTGGGTGTCATCAAAGCAGTGGACAAGAAGGCTGCTGGAGCTGGCAAGGTCACCAAGTCTGCCCAGAAAGC
TCAGAAGGCTAAACAGTGTACTAATTATGCTCTCTTGAAATTGGCTGGAGATGTTGAGAGCAACCCAGGTCCCATGG
TGAGCAAGGGCGAGGAGGATAACATGGCCTCTCTCCCAGCGACACATGAGTTACACATCTTTGGCTCCATCAACGGT
GTGGACTTTGACATGGTGGGTCAGGGCACCGGCAATCCAAATGATGGTTATGAGGAGTTAAACCTGAAGTCCACCAA
GGGTGACCTCCAGTTCTCCCCCTGGATTCTGGTCCCTCATATCGGGTATGGCTTCCATCAGTACCTGCCCTACCCTG
ACGGGATGTCGCCTTTCCAGGCCGCCATGGTAGATGGCTCCGGATACCAAGTCCATCGCACAATGCAGTTTGAAGAT
GGTGCCTCCCTTACTGTTAACTACCGCTACACCTACGAGGGAAGCCACATCAAAGGAGAGGCCCAGGTGAAGGGGAC
TGGTTTCCCTGCTGACGGTCCTGTGATGACCAACTCGCTGACCGCTGCGGACTGGTGCAGGTCGAAGAAGACTTACC
CCAACGACAAAACCATCATCAGTACCTTTAAGTGGAGTTACACCACTGGAAATGGCAAGCGCTACCGGAGCACTGCG
CGGACCACCTACACCTTTGCCAAGCCAATGGCGGCTAACTATCTGAAGAACCAGCCGATGTACGTGTTCCGTAAGAC
GGAGCTCAAGCACTCCAAGACCGAGCTCAACTTCAAGGAGTGGCAAAAGGCCTTTACCGATGTGATGGGCATGGACG
AGCTGTACAAGTAATGAATATTATCCCTAATACCTGCCACCCCACTCTTAATCAGTGGTGGAAGAACGGTCTCAGAA
CTGTTTGTTTCAATTGGCCATTTAAGTTTAGTAGTAAAAGACTGGTTAATGATAACAATGCATCGTAAAACCTTCAG
AAGGAAAGGAGAATGTTTTGTGGACCACTTTGGTTTTCTTTTTTGCGTGTGGCAGTTTTAAGTTATTAGTTTTTAAA
ATCAGTACTTTTTAATGGAAACAACTTGACCAAAAATTTGTCACAGAATTTTGAGACCCATTAAAAAAGTTAAATGA
GAAACCTGTGTGTTCCTTTGGTCAACACCGAGACATTTAGGTGAAAGACATCTAATTCTGGTTTTACGAATCTGGAA
ACTTCTTGAAAATGTAATTCTTGAGTTAACACTTCTGGGTGGAGAATAGGGTTGTTTTCCCCCCACATAATTGGAAG
GGGAAGGAATATCATTTAAAGCTATGGGAGGGTTGCTTTGATTACAACACTGGAGAGAAATGCAGCATGTTGCTGAT
TGCC

#### GAPDH-E2A-mNeonGreen (Left HA-E2A-mNeonGreen-Right HA)

CCCACCTTTCTCATCCAAGACTGGCTCCTCCCTGCCGGGGCTGCGTGCAACCCTGGGGTTGGGGGTTCTGGGGACTG
GCTTTCCCATAATTTCCTTTCAAGGTGGGGAGGGAGGTAGAGGGGTGATGTGGGGAGTACGCTGCAGGGCCTCACTC
CTTTTGCAGACCACAGTCCATGCCATCACTGCCACCCAGAAGACTGTGGATGGCCCCTCCGGGAAACTGTGGCGTGA
TGGCCGCGGGGCTCTCCAGAACATCATCCCTGCCTCTACTGGCGCTGCCAAGGCTGTGGGCAAGGTCATCCCTGAGC
TGAACGGGAAGCTCACTGGCATGGCCTTCCGTGTCCCCACTGCCAACGTGTCAGTGGTGGACCTGACCTGCCGTCTA
GAAAAACCTGCCAAATATGATGACATCAAGAAGGTGGTGAAGCAGGCGTCGGAGGGCCCCCTCAAGGGCATCCTGGG
CTACACTGAGCACCAGGTGGTCTCCTCTGACTTCAACAGCGACACCCACTCCTCCACCTTTGACGCTGGGGCTGGCA
TTGCCCTCAACGACCACTTTGTCAAGCTCATTTCCTGGTATGACAACGAATTTGGCTACAGCAACAGGGTGGTGGAC
CTCATGGCCCACATGGCCTCCAAGGAGCAGTGTACTAATTATGCTCTCTTGAAATTGGCTGGAGATGTTGAGAGCAA
CCCAGGTCCCATGGTGAGCAAGGGCGAGGAGGATAACATGGCCTCTCTCCCAGCGACACATGAGTTACACATCTTTG
GCTCCATCAACGGTGTGGACTTTGACATGGTGGGTCAGGGCACCGGCAATCCAAATGATGGTTATGAGGAGTTAAAC

CTGAAGTCCACCAAGGGTGACCTCCAGTTCTCCCCCTGGATTCTGGTCCCTCATATCGGGTATGGCTTCCATCAGTA
CCTGCCCTACCCTGACGGGATGTCGCCTTTCCAGGCCGCCATGGTAGATGGCTCCGGATACCAAGTCCATCGCACAA
TGCAGTTTGAAGATGGTGCCTCCCTTACTGTTAACTACCGCTACACCTACGAGGGAAGCCACATCAAAGGAGAGGCC
CAGGTGAAGGGGACTGGTTTCCCTGCTGACGGTCCTGTGATGACCAACTCGCTGACCGCTGCGGACTGGTGCAGGTC
GAAGAAGACTTACCCCAACGACAAAACCATCATCAGTACCTTTAAGTGGAGTTACACCACTGGAAATGGCAAGCGCT
ACCGGAGCACTGCGCGGACCACCTACACCTTTGCCAAGCCAATGGCGGCTAACTATCTGAAGAACCAGCCGATGTAC
GTGTTCCGTAAGACGGAGCTCAAGCACTCCAAGACCGAGCTCAACTTCAAGGAGTGGCAAAAGGCCTTTACCGATGT
GATGGGCATGGACGAGCTGTACAAGTAAGACCCCTGGACCACCAGCCCCAGCAAGAGCACAAGAGGAAGAGAGAGAC
CCTCACTGCTGGGGAGTCCCTGCCACACTCAGTCCCCCACCACACTGAATCTCCCCTCCTCACAGTTGCCATGTAGA
CCCCTTGAAGAGGGGAGGGGCCTAGGGAGCCGCACCTTGTCATGTACCATCAATAAAGTACCCTGTGCTCAACCAGT
TACTTGTCCTGTCTTATTCTAGGGTCTGGGGCAGAGGGGAGGGAAGCTGGGCTTGTGTCAAGGTGAGACATTCTTGC
TGGGGAGGGACCTGGTATGTTCTCCTCAGACTGAGGGTAGGGCCTCCAAACAGCCTTGCTTGCTTCGAGAACCATTT
GCTTCCCGCTCAGACGTCTTGAGTGCTACAGGAAGCTGGCACCACTACTTCAGAGAACAAGGCCTTTTCCTCTCCTC
GCTCCAGTCCTAGGCTATCTGCTGTTGGCCAAACATGGAAGAAGCTATTCTGTGGGC

#### EEF2-F2A-eGFP (Left HA-F2A-eGFP-Right HA)

GGGGGACAGAAGCCCAGTTAAGCTTAGCAAGGTGTTAAAGGAGGCGTCCTGATGGGAGCAGGTGATGGATGGAGCAG
GTGGTCCAGTTTCTGACAGCTTGTGGACCCCCTAAATCACTGAATTCCCAGGGGAGGGGCTCTCCTATCCCCAGTGT
GAGAAGGGCTCTGGGCCTGGAGCTCTGAAGGCCTACGCCCTGGGCCGGTAGAGCAGCCGAGCTGTAGCACAGGGTTG
TCCCAAACGAGCAGCGGCATGAGGCCCATGAGTGGCCTGCTAGGCCCTTCGTGAAGTGCTGGGCACCAGGCCGAGTG
TCTGGTCTGCAGGGTGACTCAGGCTGAGGAACTAGCCTGAGCTCCTGACAGGACTTTCCTTCTGCCCTGCCACCTTC
TCGATGGCCCAGTGAGCCTCTCGCTTCCCTCTGCAGGCTTCACCGCTGACCTGAGGTCCAACACGGGCGGCCAGGCG
TTCCCCCAGTGTGTGTTTGACCACTGGCAGATCCTGCCCGGAGACCCCTTCGACAACAGCAGCCGCCCCAGCCAGGT
GGTGGCGGAGACCCGCAAGCGCAAGGGCCTGAAAGAAGGCATCCCTGCCCTGGACAACTTCCTGGACAAATTGGTGA
AGCAGACCCTGAACTTCGatctgctgaagctggccggcgatgtggagagcaaccccgggcccATGGTTAGTAAAGGC
GAGGAGCTCTTCACCGGGGTCGTGCCTATACTGGTCGAACTTGACGGTGACGTGAACGGACACAAATTCTCTGTGAG
CGGAGAAGGAGAGGGTGATGCCACTTACGGAAAACTGACCCTGAAGTTTATATGTACCACCGGAAAGTTGCCCGTTC
CATGGCCCACTCTCGTGACGACCCTGACCTATGGGGTCCAATGCTTCAGCCGCTATCCCGATCATATGAAACAACAC
GACTTCTTCAAAAGTGCCATGCCAGAGGGATATGTGCAGGAGCGGACCATCTTCTTTAAAGACGATGGTAATTACAA
AACGCGAGCAGAAGTTAAGTTTGAGGGGGATACGTTGGTGAATAGGATAGAACTTAAAGGTATTGATTTTAAAGAAG
ATGGCAATATTTTGGGACACAAGCTGGAGTACAATTACAATTCTCACAATGTTTATATCATGGCGGACAAACAAAAG
AATGGCATTAAGGTGAACTTTAAGATTAGACATAATATCGAGGACGGAAGCGTCCAACTTGCCGACCACTATCAACA
GAATACGCCCATCGGCGACGGTCCTGTCCTCTTGCCGGACAACCATTACCTGTCCACTCAGTCCGCATTGTCCAAAG
ATCCAAATGAGAAAAGAGATCATATGGTCCTGCTGGAGTTCGTCACTGCGGCGGGCATAACACTCGGGATGGATGAG
CTTTATAAATAAGCGGCCCTTCCTGCAGCGCCTGCCGCCCCGGGGACTCGCAGCACCCACAGCACCACGTCCTCGAA
TTCTCAGACGACACCTGGAGACTGTCCCGACACAGCGACGCTCCCCTGAGAGGTTTCTGGGGCCCGCTGCGTGCCAT
CACTCAACCATAACACTTGATGCCGTTTCTTTCAATATTTATTTCCAGAGTCCGGAGGCAGCAGACACGCCCTCTTA
GTAGGGACTTAATGGGCCGGTCGGGGAGGGGGAGGCGGGATGGGACACCCAACACTTTTTCCATTTCTTCAGAGGGA
AACTCAGATGTCCAAACTAATTTTAACAAACGCATTAAGAGGTTTATTTGGGTACATGGCCCGCAGTGGCTTTTGCC
CCAGAAAGGGGAAAGGAACACGCGGGTAGATGATTTCTAGCAGGCAGGAAGTCCTGTGCGGTGTCACCATGAGCACC
TCCAGCTGTACTAGTGCCATTGGAATAATAAATTTGATAAGGTGGTGACTCTGTTCTGCATTTTTCACGGTGTCTTC
GCAGGGGAGCGGGGCTGCCCAGTACTGGGCTCCCTGGAGCCTAGAAGGGGACCCGGGCCCT

#### B2M-P2A-eGFP (Left HA-SA-P2A-eGFP-SV40polyA-Right HA)

AAGGCGCGGCGCTGAGGTTTGTGAACGCGTGGAGGGGCGCTTGGGGTCTGGGGGAGGCGTCGCCCGGGTAAGCCTGT
CTGCTGCGGCTCTGCTTCCCTTAGACTGGAGAGCTGTGGACTTCGTCTAGGCGCCCGCTAAGTTCGCATGTCCTAGC
ACCTCTGGGTCTATGTGGGGCCACACCGTGGGGAGGAAACAGCACGCGACGTTTGTAGAATGCTTGGCTGTGATACA
AAGCGGTTTCGAATAATTAACTTATTTGTTCCCATCACATGTCACTTTTAAAAAATTATAAGAACTACCCGTTATTG
ACATCTTTCTGTGTGCCAAGGACTTTATGTGCTTTGCGTCATTTAATTTTGAAAACAGTTATCTTCCGCCATAGATA
ACTACTATGGTTATCTTCTGCCTCTCACAGATGAAGAAACTAAGGCACCGAGATTTTAAGAAACTTAATTACACAGG
GGATAAATGGCAgcaatcgagattgaagtcaagcctaactaatctcctctcttctcctctctccagggGCTACTAAC
TTCAGCCTGCTGAAGCAGGCTGGAGACGTGgaggagaaccctggaccttctagagccatggtgagcaagggcgagGA
GCTGTTCACCGGGGTGGTGCCCATCCTGGTCGAGCTGGACGGCGACGTAAACGGCCACAAGTTCAGCGTGTCCGGCG
AGGGCGAGGGCGATGCCACCTACGGCAAGCTGACCCTGAAGTTCATCTGCACCACCGGCAAGCTGCCCGTGCCCTGG
CCCACCCTCGTGACCACCCTGACCTACGGCGTGCAGTGCTTCAGCCGCTACCCCGACCACATGAAGCAGCACGACTT
CTTCAAGTCCGCCATGCCCGAAGGCTACGTCCAGGAGCGCACCATCTTCTTCAAGGACGACGGCAACTACAAGACCC
GCGCCGAGGTGAAGTTCGAGGGCGACACCCTGGTGAACCGCATCGAGCTGAAGGGCATCGACTTCAAGGAGGACGGC
AACATCCTGGGGCACAAGCTGGAGTACAACTACAACAGCCACAACGTCTATATCATGGCCGACAAGCAGAAGAACGG
CATCAAGGTGAACTTCAAGATCCGCCACAACATCGAGGACGGCAGCGTGCAGCTCGCCGACCACTACCAGCAGAACA
CCCCCATCGGCGACGGCCCCGTGCTGCTGCCCGACAACCACTACCTGAGCACCCAGTCCGCCCTGAGCAAAGACCCC
AACGAGAAGCGCGATCACATGGTCCTGCTGGAGTTCGTGACCGCCGCCGGGATCACTCTCGGCATGGACGAGCTGTA
CAAGTAAAGCGGCCGGCCGCTCTAGAACTAGTGGATCCGTCGACAACTTGTTTATTGCAGCTTATAATGGTTACAAA
TAAAGCAATAGCATCACAAATTTCACAAATAAAGCATTTTTTTCACTGCATTCTAGTTGTGGTTTGTCCAAACTCAT
CAATGTATCTTATcaTGTCTGGATCGCGGCCGCCCAGGGCTTTTGCGGgagCGCATGCCTTTTGGCTGTAATTCGTG
CATTTTTTTTTAAGAAAAACGCCTGCCTTCTGCGTGAGATTCTCCAGAGCAAACTGGGCGGCATGGGCCCTGTGGTC
TTTTCGTACAGAGGGCTTCCTCTTTGGCTCTTTGCCTGGTTGTTTCCAAGATGTACTGTGCCTCTTACTTTCGGTTT
TGAAAACATGAGGGGGTTGGGCGTGGTAGCTTACGCCTGTAATCCCAGCACTTAGGGAGGCCGAGGCGGGAGGATGG
CTTGAGGTCCGTAGTTGAGACCAGCCTGGCCAACATGGTGAAGCCTGGTCTCTACAAAAAATAATAACAAAAATTAG
CCGGGTGTGGTGGCTCGTGCCTGTGGTCCCAGCTGCTCCGGTGGCTGAGGCGGGAGGATCTCTTGAGCTTAGGCTTT
TGAGCTATCATGGCGCCAGTGC

#### CD3-E2A-mNeonGreen (Left HA-SA-E2A-mNeonGreen-SV40polyA-Right HA)

GACCCTTGTGTGAGCATGAGttaagtctaagctctgctactgaatttgtgccaataaaagttgtgagcaattttctt
tacatttttttcaaacaaacacacccagcagagtataatgtctatgtactttatttatgatttctagttcatttaac
atgtctaagaaacatccgtgttgaaaaattatttataaattaaaataatataaactatctactgtccttatactcaa
ctcccaattataagcaggtggaaaaacctggagaatgttttgtttacattctgtgcagtctttgtcagagggctgcc
tgagcaactgggtcagagtttagttctgctctgggagtagcaggacctcaagaaggaaaggaggaaaggaagtaact
ttttcttgagcacctgctatgtgtcattcactttcaccttcataatccatttaattttcgcaaaaactttgtgaggt
tggtgttttatctccatttccctgataaagaagttgaggttcagcaaagttaaatgacttgccctcagtcacacaga
ctagggcagatccaggattcaaactcagggcttctgactcttgagtccagagctctgtccctgacagcagcagcact
gcctctcCTCCTAATCTCCTCTCTTCTCCTCTCTCCAGGGCAGTGTACTAATTATGCTCTCTTGAAATTGGCTGGAG
ATGTTGAGAGCAACCCAGGTCCCATGGTGAGCAAGGGCGAGGAGGATAACATGGCCTCTCTCCCAGCGACACATGAG
TTACACATCTTTGGCTCCATCAACGGTGTGGACTTTGACATGGTGGGTCAGGGCACCGGCAATCCAAATGATGGTTA
TGAGGAGTTAAACCTGAAGTCCACCAAGGGTGACCTCCAGTTCTCCCCCTGGATTCTGGTCCCTCATATCGGGTATG
GCTTCCATCAGTACCTGCCCTACCCTGACGGGATGTCGCCTTTCCAGGCCGCCATGGTAGATGGCTCCGGATACCAA
GTCCATCGCACAATGCAGTTTGAAGATGGTGCCTCCCTTACTGTTAACTACCGCTACACCTACGAGGGAAGCCACAT
CAAAGGAGAGGCCCAGGTGAAGGGGACTGGTTTCCCTGCTGACGGTCCTGTGATGACCAACTCGCTGACCGCTGCGG
ACTGGTGCAGGTCGAAGAAGACTTACCCCAACGACAAAACCATCATCAGTACCTTTAAGTGGAGTTACACCACTGGA
AATGGCAAGCGCTACCGGAGCACTGCGCGGACCACCTACACCTTTGCCAAGCCAATGGCGGCTAACTATCTGAAGAA
CCAGCCGATGTACGTGTTCCGTAAGACGGAGCTCAAGCACTCCAAGACCGAGCTCAACTTCAAGGAGTGGCAAAAGG

CCTTTACCGATGTGATGGGCATGGACGAGCTGTACAAGTAAcaccgggtcttcaacttgtttattgcagcttataat
ggttacaaataaagcaatagcatcacaaatttcacaaataaagcatttttttcactgcattctagttgtggtttgtc
caaactcatcaatgtatcttatcatgtctggaagacctgtttaccTCTTCCAGCTGTTATGTCCAGACTGTAgcaga
acccagtgttccagccacaagttttccaggaaataataaaggactcctagctccacctcccagggcaaaaatggctg
ctgtgggaaacacaggctggacctacgaatggcattagtggtttattagttgatttcagttgtccacactaataggc
ctccctctaacaaaaataattgagagctgattatgctcagatataatgtaaagtgaagccactttttattggaagaa
gcattccctcaaaacgtgtagagtatttcacattatttaaaggcaaatagagagaaaattatatggaataagaacaa
agatgtttcttctctattatgagggactcagttctgagaaaggattttaaattgtaagaaataggtaagtccacgaa
tcagtgattcagtggtgtggagagctttatttctgagaaggccagtagcgctcccttctgacaagcaaatctaagac
ctggatgacaGATGACTTCCTGCATTTGGTTGGTTTT

#### TRAC1-E2A-mNeonGreen (Left HA-E2A-mNeonGreen-P2A-Right HA)

GATGTAAGGAGCTGCTGTGACTTGCTCAAGGCCTTATATCGAGTAAACGGTAGTGCTGGGGCTTAGACGCAGGTGTT
CTGATTTATAGTTCAAAACCTCTATCAATGAGAGAGCAATCTCCTGGTAATGTGATAGATTTCCCAACTTAATGCCA
ACATACCATAAACCTCCCATTCTGCTAATGCCCAGCCTAAGTTGGGGAGACCACTCCAGATTCCAAGATGTACAGTT
TGCTTTGCTGGGCCTTTTTCCCATGCCTGCCTTTACTCTGCCAGAGTTATATTGCTGGGGTTTTGAAGAAGATCCTA
TTAAATAAAAGAATAAGCAGTATTATTAAGTAGCCCTGCATTTCAGGTTTCCTTGAGTGGCAGGCCAGGCCTGGCCG
TGAACGTTCACTGAAATCATGGCCTCTTGGCCAAGATTGATAGCTTGTGCCTGTCCCTGAGTCCCAGTCCATCACGA
GCAGCTGGTTTCTAAGATGCTATTTCCCGTATAAAGCATGAGACCGTGACTTGCCAGCCCCACAGAGCCCCGCCCTT
GTCCATCACTGGCATCTGGACTCCAGCCTGGGTTGGGGCAAAGAGGGAAATGAGATCATGTCCTAACCCTGgaattg
gATCCTCTTGTCttACAGATGGATCTGGACAGTGTACTAATTATGCTCTCTTGAAATTGGCTGGAGATGTTGAGAGC
AACCCAGGTCCCATGGTGAGCAAGGGCGAGGAGGATAACATGGCCTCTCTCCCAGCGACACATGAGTTACACATCTT
TGGCTCCATCAACGGTGTGGACTTTGACATGGTGGGTCAGGGCACCGGCAATCCAAATGATGGTTATGAGGAGTTAA
ACCTGAAGTCCACCAAGGGTGACCTCCAGTTCTCCCCCTGGATTCTGGTCCCTCATATCGGGTATGGCTTCCATCAG
TACCTGCCCTACCCTGACGGGATGTCGCCTTTCCAGGCCGCCATGGTAGATGGCTCCGGATACCAAGTCCATCGCAC
AATGCAGTTTGAAGATGGTGCCTCCCTTACTGTTAACTACCGCTACACCTACGAGGGAAGCCACATCAAAGGAGAGG
CCCAGGTGAAGGGGACTGGTTTCCCTGCTGACGGTCCTGTGATGACCAACTCGCTGACCGCTGCGGACTGGTGCAGG
TCGAAGAAGACTTACCCCAACGACAAAACCATCATCAGTACCTTTAAGTGGAGTTACACCACTGGAAATGGCAAGCG
CTACCGGAGCACTGCGCGGACCACCTACACCTTTGCCAAGCCAATGGCGGCTAACTATCTGAAGAACCAGCCGATGT
ACGTGTTCCGTAAGACGGAGCTCAAGCACTCCAAGACCGAGCTCAACTTCAAGGAGTGGCAAAAGGCCTTTACCGAT
GTGATGGGCATGGACGAGCTGTACAAGTAAGCCACGAACTTCTCTctgttaaagcaagcaggcgacgtGGAAGAAAA
CCCCGGTCCCaaTATCCAGAACCCTGACCCTGCCGTGTACCAGCTGAGAGACTCTAAATCCAGTGACAAGTCTGTCT
GCCTATTCACCGATTTTGATTCTCAAACAAATGTGTCACAAAGTAAGGATTCTGATGTGTATATCACAGACAAAACT
GTGCTAGACATGAGGTCTATGGACTTCAAGAGCAACAGTGCTGTGGCCTGGAGCAACAAATCTGACTTTGCATGTGC
AAACGCCTTCAACAACAGCATTATTCCAGAAGACACCTTCTTCCCCAGCCCAGGTAAGGGCAGCTTTGGTGCCTTCG
CAGGCTGTTTCCTTGCTTCAGGAATGGCCAGGTTCTGCCCAGAGCTCTGGTCAATGATGTCTAAAACTCCTCTGATT
GGTGGTCTCGGCCTTATCCATTGCCACCAAAACCCTCTTTTTACTAAGAAACAGTGAGCCTTGTTCTGGCAGTCCAG
AGAATGACACGGGAAAAAAGCAGATGAAGAGAAGGTGGCAGGAGAGGGCACGTGGCCCAGCCTCAGTCTCTCCAACT
GAGTTCCTGCCTGCCTGCCTTTGCTCAGACTGTTTGCCCCTTACTGCTCTTCTAGGCCTCATTCTAAGCCCCTTCTC
CAAGTTG

#### TRAC1-E2A-CD19-28ζ-CAR (Left HA-E2A-CD19-28ζ-CAR-P2A-Right HA)

GATGTAAGGAGCTGCTGTGACTTGCTCAAGGCCTTATATCGAGTAAACGGTAGTGCTGGGGCTTAGACGCAGGTGTT
CTGATTTATAGTTCAAAACCTCTATCAATGAGAGAGCAATCTCCTGGTAATGTGATAGATTTCCCAACTTAATGCCA
ACATACCATAAACCTCCCATTCTGCTAATGCCCAGCCTAAGTTGGGGAGACCACTCCAGATTCCAAGATGTACAGTT
TGCTTTGCTGGGCCTTTTTCCCATGCCTGCCTTTACTCTGCCAGAGTTATATTGCTGGGGTTTTGAAGAAGATCCTA
TTAAATAAAAGAATAAGCAGTATTATTAAGTAGCCCTGCATTTCAGGTTTCCTTGAGTGGCAGGCCAGGCCTGGCCG
TGAACGTTCACTGAAATCATGGCCTCTTGGCCAAGATTGATAGCTTGTGCCTGTCCCTGAGTCCCAGTCCATCACGA
GCAGCTGGTTTCTAAGATGCTATTTCCCGTATAAAGCATGAGACCGTGACTTGCCAGCCCCACAGAGCCCCGCCCTT
GTCCATCACTGGCATCTGGACTCCAGCCTGGGTTGGGGCAAAGAGGGAAATGAGATCATGTCCTAACCCTGgaattg
gATCCTCTTGTCttACAGATGGATCTGGACAGTGTACTAATTATGCTCTCTTGAAATTGGCTGGAGATGTTGAGAGC
AACCCAGGTCCCATGCTCAGGCTGCTCTTGGctctcaacttattcccttcaattcaagtaacaggagggtcttcgGA
ACAAAAGTTGATCTCGGAAGAAGACTTAgacatccagatgacacagactacatcctccctgtctgcctctctgggag
acagagtcaccatcagttgcagggcaagtcaggacatctctaagtatttgaattggtatcagcagaaaccagatgga
actgttaaactcctgatctaccatacatcaagattacactcaggagtcccatcaaggttcagtggcagtgggtctgg
aacagattattctctcaccattagcaacctggagcaagaagatattgccacttacttttgccaacagggtaatacgc
ttccgtacacgttcggaggggggactaagttggaaataacaggctccacctctggatccggcaagcccggatctggc
gagggatccaccaagggcgaggtgaaactgcaggagtcaggacctggcctggtggcgccctcacagagcctgtccgt
cacatgcactgtctcaggggtctcattacccgactatggtgtaagctggattcgccagcctccacgaaagggtctgg
agtggctgggagtaatatggggtagtgaaaccacatactataattcagctctcaaatccagactgaccatcatcaag
gacaactccaagagccaagttttcttaaaaatgaacagtctgcaaactgatgacacagccatttactactgtgccaa
acattattactacggtggtagctatgctatggactactggggtcaaggaacctcagtcaccgtctcctcagcggccg
caggtaccaccacaacgcccgctcctcggccaccgacgccagcgccaactattgcgagtcagcctctcagtctgcga
cctgaggcttgtcgaccagcagccggaggcgcagtgcacacgagggggctggacttcgcctgtgatagaagacctcc
ttctaagcccttttgggtgctggtggtggttggtggagtcctggcttgctatagcttgctagtaacagtggccttta
ttattttctgggtgaggagtaagaggagcaggctcctgcacagtgactacatgaacatgactcccaggcggcccgga
cccacccgcaagcattaccagccctatgccccaccacgcgacttcgcagcctatcgctccgctagcctgagagtgaa
gttcagcaggagcgcagacgcccccgcgtaccagcagggccagaaccagctctataacgagctcaatctaggacgaa
gagaggagtacgatgttttggacaagagacgtggccgggaccctgagatggggggaaagccgcagagaaggaagaac
cctcaggaaggcctgtacaatgaactgcagaaagataagatggcggaggcctacagtgagattgggatgaaaggcga
gcgccggaggggcaaggggcacgatggcctttaccagggtctcagtacagccaccaaggacacctacgacgcccttc
acatgcaggccCTGCCCCCTCGCGCTAGCGCCACGAACTTCTCTctgttaaagcaagcaggcgacgtGGAAGAAAAC
CCCGGTCCCaaTATCCAGAACCCTGACCCTGCCGTGTACCAGCTGAGAGACTCTAAATCCAGTGACAAGTCTGTCTG
CCTATTCACCGATTTTGATTCTCAAACAAATGTGTCACAAAGTAAGGATTCTGATGTGTATATCACAGACAAAACTG
TGCTAGACATGAGGTCTATGGACTTCAAGAGCAACAGTGCTGTGGCCTGGAGCAACAAATCTGACTTTGCATGTGCA
AACGCCTTCAACAACAGCATTATTCCAGAAGACACCTTCTTCCCCAGCCCAGGTAAGGGCAGCTTTGGTGCCTTCGC
AGGCTGTTTCCTTGCTTCAGGAATGGCCAGGTTCTGCCCAGAGCTCTGGTCAATGATGTCTAAAACTCCTCTGATTG
GTGGTCTCGGCCTTATCCATTGCCACCAAAACCCTCTTTTTACTAAGAAACAGTGAGCCTTGTTCTGGCAGTCCAGA
GAATGACACGGGAAAAAAGCAGATGAAGAGAAGGTGGCAGGAGAGGGCACGTGGCCCAGCCTCAGTCTCTCCAACTG
AGTTCCTGCCTGCCTGCCTTTGCTCAGACTGTTTGCCCCTTACTGCTCTTCTAGGCCTCATTCTAAGCCCCTTCTCC
AAGTTG

#### TRAC2-E2A-mNeonGreen (Left HA-E2A-mNeonGreen-P2A-Right HA)

GGCTTAGACGCAGGTGTTCTGAtttatagttcaaaacctctatcaatgagagagcaatctcctggtaatgtgataga
tttcccaacttaatgccaacataccataaacctcccattctgctaatgcccagcctaagttggggagaccactccag
attccaagatgtacagtttgctttgctgggcctttttcccatgcctgcctttactctgccagagttatattgctggg
gttttgaagaagatcctattaaataaaagaataagcagtattattaagtagccctgcatttcaggtttccttgagtg
gcaggccaggcctggccgtgaacgttcactgaaatcatggcctcttggccaagattgatagcttgtgcctgtccctg

agtcccagtccatcacgagcagctggtttctaagatgctatttcccgtataaagcatgagaccgtgacttgccagcc
ccacagagccccgcccttgtccatcactggcatctggactccagcctgggttggggcaaagagggaaatgagatcat
gtcctaaccctgatcctcttgtcccacagATATCCAGAACCCTGACCCTGCCGTGCAGTGTACTAATTATGCTCTCT
TGAAATTGGCTGGAGATGTTGAGAGCAACCCAGGTCCCATGGTGAGCAAGGGCGAGGAGGATAACATGGCCTCTCTC
CCAGCGACACATGAGTTACACATCTTTGGCTCCATCAACGGTGTGGACTTTGACATGGTGGGTCAGGGCACCGGCAA
TCCAAATGATGGTTATGAGGAGTTAAACCTGAAGTCCACCAAGGGTGACCTCCAGTTCTCCCCCTGGATTCTGGTCC
CTCATATCGGGTATGGCTTCCATCAGTACCTGCCCTACCCTGACGGGATGTCGCCTTTCCAGGCCGCCATGGTAGAT
GGCTCCGGATACCAAGTCCATCGCACAATGCAGTTTGAAGATGGTGCCTCCCTTACTGTTAACTACCGCTACACCTA
CGAGGGAAGCCACATCAAAGGAGAGGCCCAGGTGAAGGGGACTGGTTTCCCTGCTGACGGTCCTGTGATGACCAACT
CGCTGACCGCTGCGGACTGGTGCAGGTCGAAGAAGACTTACCCCAACGACAAAACCATCATCAGTACCTTTAAGTGG
AGTTACACCACTGGAAATGGCAAGCGCTACCGGAGCACTGCGCGGACCACCTACACCTTTGCCAAGCCAATGGCGGC
TAACTATCTGAAGAACCAGCCGATGTACGTGTTCCGTAAGACGGAGCTCAAGCACTCCAAGACCGAGCTCAACTTCA
AGGAGTGGCAAAAGGCCTTTACCGATGTGATGGGCATGGACGAGCTGTACAAGTAAGCCACGAACTTCTCTctgtta
aagcaagcaggcgacgtGGAAGAAAACCCCGGTCCCtACCAGCTGAGAGACTCTAAATCCAGTGACAAGTCTGTCTG
CCTATTCACCGATTTTGATTCTCAAACAAATGTGTCACAAAGTAAGGATTCTGATGTGTATATCACAGACAAAACTG
TGCTAGACATGAGGTCTATGGACTTCAAGAGCAACAGTGCTGTGGCCTGGAGCAACAAATCTGACTTTGCATGTGCA
AACGCCTTCAACAACAGCATTATTCCAGAAGACACCTTCTTCCCCAGCCCAGgtaagggcagctttggtgccttcgc
aggctgtttccttgcttcaggaatggccaggttctgcccagagctctggtcaatgatgtctaaaactcctctgattg
gtggtctcggccttatccattgccaccaaaaccctctttttactaagaaacagtgagccttgttctggcagtccaga
gaatgacacgggaaaaaagcagatgaagagaaggtggcaggagagggcacgtggcccagcctcagtctctccaactg
agttcctgcctgcctgcctttgctcaGACTGTTTGCCCCTTACTGCTC

#### TRAC2-E2A-mNeonGreen (Left HA-E2A-mNeonGreen-SV40polyA-Right HA)

GGCTTAGACGCAGGTGTTCTGAtttatagttcaaaacctctatcaatgagagagcaatctcctggtaatgtgataga
tttcccaacttaatgccaacataccataaacctcccattctgctaatgcccagcctaagttggggagaccactccag
attccaagatgtacagtttgctttgctgggcctttttcccatgcctgcctttactctgccagagttatattgctggg
gttttgaagaagatcctattaaataaaagaataagcagtattattaagtagccctgcatttcaggtttccttgagtg
gcaggccaggcctggccgtgaacgttcactgaaatcatggcctcttggccaagattgatagcttgtgcctgtccctg
agtcccagtccatcacgagcagctggtttctaagatgctatttcccgtataaagcatgagaccgtgacttgccagcc
ccacagagccccgcccttgtccatcactggcatctggactccagcctgggttggggcaaagagggaaatgagatcat
gtcctaaccctgatcctcttgtcccacagATATCCAGAACCCTGACCCTGCCGTGCAGTGTACTAATTATGCTCTCT
TGAAATTGGCTGGAGATGTTGAGAGCAACCCAGGTCCCATGGTGAGCAAGGGCGAGGAGGATAACATGGCCTCTCTC
CCAGCGACACATGAGTTACACATCTTTGGCTCCATCAACGGTGTGGACTTTGACATGGTGGGTCAGGGCACCGGCAA
TCCAAATGATGGTTATGAGGAGTTAAACCTGAAGTCCACCAAGGGTGACCTCCAGTTCTCCCCCTGGATTCTGGTCC
CTCATATCGGGTATGGCTTCCATCAGTACCTGCCCTACCCTGACGGGATGTCGCCTTTCCAGGCCGCCATGGTAGAT
GGCTCCGGATACCAAGTCCATCGCACAATGCAGTTTGAAGATGGTGCCTCCCTTACTGTTAACTACCGCTACACCTA
CGAGGGAAGCCACATCAAAGGAGAGGCCCAGGTGAAGGGGACTGGTTTCCCTGCTGACGGTCCTGTGATGACCAACT
CGCTGACCGCTGCGGACTGGTGCAGGTCGAAGAAGACTTACCCCAACGACAAAACCATCATCAGTACCTTTAAGTGG
AGTTACACCACTGGAAATGGCAAGCGCTACCGGAGCACTGCGCGGACCACCTACACCTTTGCCAAGCCAATGGCGGC
TAACTATCTGAAGAACCAGCCGATGTACGTGTTCCGTAAGACGGAGCTCAAGCACTCCAAGACCGAGCTCAACTTCA
AGGAGTGGCAAAAGGCCTTTACCGATGTGATGGGCATGGACGAGCTGTACAAGTAACACCGGGTCTTCAACTTGttt
attgcagcttataatggttacaaataaagcaatagcatcacaaatttcacaaataaagcatttttttcactgcattc
tagttgtggtttgtccaaactcaTCAATGTATCTTATCATGTCTGGAtACCAGCTGAGAGACTCTAAATCCAGTGAC
AAGTCTGTCTGCCTATTCACCGATTTTGATTCTCAAACAAATGTGTCACAAAGTAAGGATTCTGATGTGTATATCAC
AGACAAAACTGTGCTAGACATGAGGTCTATGGACTTCAAGAGCAACAGTGCTGTGGCCTGGAGCAACAAATCTGACT
TTGCATGTGCAAACGCCTTCAACAACAGCATTATTCCAGAAGACACCTTCTTCCCCAGCCCAGgtaagggcagcttt

ggtgccttcgcaggctgtttccttgcttcaggaatggccaggttctgcccagagctctggtcaatgatgtctaaaac
tcctctgattggtggtctcggccttatccattgccaccaaaaccctctttttactaagaaacagtgagccttgttct
ggcagtccagagaatgacacgggaaaaaagcagatgaagagaaggtggcaggagagggcacgtggcccagcctcagt
ctctccaactgagttcctgcctgcctgcctttgctcaGACTGTTTGCCCCTTACTGCTC

#### TRAC2-T2A-CD19-28ζ-CAR (Left HA-T2A-CD19-28ζ-CAR-P2A-Right HA)

GGCTTAGACGCAGGTGTTCTGAtttatagttcaaaacctctatcaatgagagagcaatctcctggtaatgtgataga
tttcccaacttaatgccaacataccataaacctcccattctgctaatgcccagcctaagttggggagaccactccag
attccaagatgtacagtttgctttgctgggcctttttcccatgcctgcctttactctgccagagttatattgctggg
gttttgaagaagatcctattaaataaaagaataagcagtattattaagtagccctgcatttcaggtttccttgagtg
gcaggccaggcctggccgtgaacgttcactgaaatcatggcctcttggccaagattgatagcttgtgcctgtccctg
agtcccagtccatcacgagcagctggtttctaagatgctatttcccgtataaagcatgagaccgtgacttgccagcc
ccacagagccccgcccttgtccatcactggcatctggactccagcctgggttggggcaaagagggaaatgagatcat
gtcctaaccctgatcctcttgtcccacagATATCCAGAACCCTGACCCTGCCGTGGAGGGCAGAGGAAGTCTGCTAA
CATGCGGTGACGTCGAGGAGAATCCTGGACCTATGCTCAGGCTGCTCTTGGctctcaacttattcccttcaattcaa
gtaacaggagggtcttcgGAACAAAAGTTGATCTCGGAAGAAGACTTAgacatccagatgacacagactacatcctc
cctgtctgcctctctgggagacagagtcaccatcagttgcagggcaagtcaggacatctctaagtatttgaattggt
atcagcagaaaccagatggaactgttaaactcctgatctaccatacatcaagattacactcaggagtcccatcaagg
ttcagtggcagtgggtctggaacagattattctctcaccattagcaacctggagcaagaagatattgccacttactt
ttgccaacagggtaatacgcttccgtacacgttcggaggggggactaagttggaaataacaggctccacctctggat
ccggcaagcccggatctggcgagggatccaccaagggcgaggtgaaactgcaggagtcaggacctggcctggtggcg
ccctcacagagcctgtccgtcacatgcactgtctcaggggtctcattacccgactatggtgtaagctggattcgcca
gcctccacgaaagggtctggagtggctgggagtaatatggggtagtgaaaccacatactataattcagctctcaaat
ccagactgaccatcatcaaggacaactccaagagccaagttttcttaaaaatgaacagtctgcaaactgatgacaca
gccatttactactgtgccaaacattattactacggtggtagctatgctatggactactggggtcaaggaacctcagt
caccgtctcctcagcggccgcaggtaccaccacaacgcccgctcctcggccaccgacgccagcgccaactattgcga
gtcagcctctcagtctgcgacctgaggcttgtcgaccagcagccggaggcgcagtgcacacgagggggctggacttc
gcctgtgatagaagacctccttctaagcccttttgggtgctggtggtggttggtggagtcctggcttgctatagctt
gctagtaacagtggcctttattattttctgggtgaggagtaagaggagcaggctcctgcacagtgactacatgaaca
tgactcccaggcggcccggacccacccgcaagcattaccagccctatgccccaccacgcgacttcgcagcctatcgc
tccgctagcctgagagtgaagttcagcaggagcgcagacgcccccgcgtaccagcagggccagaaccagctctataa
cgagctcaatctaggacgaagagaggagtacgatgttttggacaagagacgtggccgggaccctgagatggggggaa
agccgcagagaaggaagaaccctcaggaaggcctgtacaatgaactgcagaaagataagatggcggaggcctacagt
gagattgggatgaaaggcgagcgccggaggggcaaggggcacgatggcctttaccagggtctcagtacagccaccaa
ggacacctacgacgcccttcacatgcaggccCTGCCCCCTCGCGCTAGCgccacgaacttctctctgttaaagcaag
caggcgacgtGGAAGAAAACCCCGGTCCCtACCAGCTGAGAGACTCTAAATCCAGTGACAAGTCTGTCTGCCTATTC
ACCGATTTTGATTCTCAAACAAATGTGTCACAAAGTAAGGATTCTGATGTGTATATCACAGACAAAACTGTGCTAGA
CATGAGGTCTATGGACTTCAAGAGCAACAGTGCTGTGGCCTGGAGCAACAAATCTGACTTTGCATGTGCAAACGCCT
TCAACAACAGCATTATTCCAGAAGACACCTTCTTCCCCAGCCCAGgtaagggcagctttggtgccttcgcaggctgt
ttccttgcttcaggaatggccaggttctgcccagagctctggtcaatgatgtctaaaactcctctgattggtggtct
cggccttatccattgccaccaaaaccctctttttactaagaaacagtgagccttgttctggcagtccagagaatgac
acgggaaaaaagcagatgaagagaaggtggcaggagagggcacgtggcccagcctcagtctctccaactgagttcct
gcctgcctgcctttgctcaGACTGTTTGCCCCTTACTGCTC

### Supplementary File 2 Primer Information

| **qPCR primers** | |
| --- | --- |
| 270-mNGq-F | GTATCCGGAGCCATCTACCA |
| 271-mNGq-R | CATCAACGGTGTGGACTTTG |
| 393-eGFP(B2M)q-F | AACTCCAGCAGGACCATGTG |
| 394-eGFP(B2M)q-R | ATCATGGCCGACAAGCAGAA |
| 289-CD3Ein4-RHA-F | GCTGTTATGTCCAGACTGTA |
| 303-CD3Eintron4-ICE-R | AATGCCATTCGTAGGTCCAG |
| 180-TRAC-ICE-F | atcacgagcagctggtttct |
| 233-E2A | GGGACCTGGGTTGCTCTCAA |
| 353-EEF1A1S004WT | AGTAGTCATCCTTACCCAAa |
| 354-GAPDHS008WT | AGAAGATGAAAAGAGTTGTC |
| 365-M1LRq-R | CGACTCgGGTGCCACTTGGAC |
| 366-M1Lq-R | CCGACTCGGTGCCACTTGGAC |
| 352-CD3S041WT | ggacataacagctggaagag |
| 355-TRACS011WT | AGAGTCTCTCAGCTGGTACA |
| 395-sgB2Mq-F | ATTGAAGTCAAGCCTAACCA |

| **Sanger sequencing primers** | |
| --- | --- |
| 131-EEF1A1-HAout-F | CCACCAACTCGTCCAACTGA |
| 132-EEF1A1-HAout-R | CCCACGTTTCAACATGCACA |
| 248-TRAC-HAout-F | tggctaggaaggtggatgag |
| 249-TRAC-HAout-R | tcaacacctggtgcattcat |
| 250-GAPDH-HAout-F | ATGTTCGTCATGGGTGTGAA |
| 251-GAPDH-HAout-R | CCAGGCTGAGCTCCACTAAC |
| 252-EEF2-HAout-F | CTACGGGGTTTTGAACAGGA |
| 253-EEF2-HAout-R | CATTCCAGAACGTTCCACCT |
| 322-CD3in4-HAout-F | gttcctgcaaaggacgtgat |
| 323-CD3in4-HAout-R | agccgaaaaattccagaggt |
| 46-EEF2-ICE-F | gtctggtctgcagggtgact |
| 47-EEF2-ICE-R | GGAAAAAGTGTTGGGTGTCC |
| 112-EEF1A1-ICE-F | GAACCATCCAGGCCAAATAA |
| 113-EEF1A1-ICE-R | CCAAAGTGGTCCACAAAACA |
| 114-GAPDH-ICE-F | GTCAGTGGTGGACCTGACCT |
| 115-GAPDH-ICE-R | AGGGGTCTACATGGCAACTG |
| 180-TRAC-ICE-F | atcacgagcagctggtttct |
| 181-TRAC-ICE-R | tcaacacctggtgcattcat |
| 302-CD3Eintron4-ICE-F | CAGGTGGAAAAACCTGGAGA |
| 303-CD3Eintron4-ICE-R | AATGCCATTCGTAGGTCCAG |

| **dPCR primers and probes** | |
| --- | --- |
| 248-TRAC-HAout-F | tggctaggaaggtggatgag |
| 389-mNGdPCR-R | AACTCATGTGTCGCTGGGAG |
| Human RPP30 Ref Fwd | TGGCGGTGTTTGCAGATTTG |
| Human RPP30 Ref Rev | ACAGTCATTTCGCCACGGAT |
| E2A-mNG-FAM | CCCATGGTGAGCAAGGGCGAGGAG |
| Human RPP30 Ref Probe | AGCCGCTCACCGTGAGTTGC |
